# Intact Gs heterotrimer signaling by Gq-preferring GPCRs

**DOI:** 10.64898/2026.12.12.773435

**Authors:** Valeria L. Robleto, Kelsey L. Person, Rachel K. Allen, Jaeyoon Kim, Madelyn N. Moore, Megan A. L. Hall, Chantel Mastos, Emily E. Blythe, Asuka Inoue, Kevin Wickman, Steven H. Olson, Micheal J. Sheeldo, Ezequiel Marron Fernandez de Velasco, Lauren M. Slosky

## Abstract

The prevailing paradigm of GPCR signaling equates G protein activation with Gα–Gβγ subunit dissociation, and assays built on this premise are used to define receptor action and drug mechanisms. There is disagreement, however, between dissociation- and non-dissociation-based platforms, particularly for Gs. Here, we provide an explanation. Promiscuous Gq-preferring GPCRs activate Gs without breaking apart the G protein heterotrimer. Unlike the β2-adrenergic receptor, these Gq receptors evade detection in Gs dissociation assays, generate Gs-dependent cAMP preferentially through group II adenylyl cyclases (ACs), stimulate association of both Gαs and Gβγ to AC2, and signal through tethered Gαs–Gβγ constructs that do not dissociate. Structurally, these receptors cannot accommodate the Gs orientation required for dissociation. Instead, Gβγ reorients to expose the Gαs–AC interface while retaining unusually strong αN contacts. The neurotensin receptor 1 typifies this mechanism, which is shared by targets of more than 40 FDA-approved drugs. These findings demonstrate that Gs activation and dissociation are not synonymous and that Gs coupling may be underestimated, highlighting a need to revisit how GPCRs drive physiology and drug action.

## INTRODUCTION

G protein–coupled receptors (GPCRs), a family of more than 800 members in humans, convert diverse extracellular signals into intracellular responses and are targeted by roughly one-third of approved drugs^1^. These receptors signal by activating one or more of four families of heterotrimeric (Gαβγ) G proteins: Gs, Gq/11, Gi/o, and G12/13. Canonically, agonist-bound GPCRs catalyze GDP-to-GTP exchange on Gα, triggering dissociation of the Gα and Gβγ subunits and freeing both to regulate downstream effectors^2,3^.

This paradigm originated from biochemical studies showing that purified G proteins activated with GTP analogs in detergent solution physically resolve into separate Gα and Gβγ subunits^2,3^. Subsequent crystal structures of inactive heterotrimers and effector-bound Gα reinforced this model by revealing that Gβγ buries the nucleotide-sensitive switch regions of Gα and sterically overlaps effector-binding surfaces on both subunits, making physical dissociation appear structurally obligatory for signaling^4^. Assays built to detect subunit dissociation now underpin much of modern drug discovery and receptor physiology research, serving as the foundation for large-scale receptor–G protein coupling maps and ligand profiling^5,6^.

Dissociation-independent signaling has been proposed for Gs in isolated membranes^7,8^, for an engineered, non-dissociable yeast G protein^9^, and for fluorescently tagged Gi-family proteins^10^, although the Gi observation may reflect the tag itself^11,12^. Lacking definitive evidence for unmodified, native G proteins in intact cells, the field has retained subunit dissociation as a proxy of G protein activation. Dissociation-based and non-dissociation-based G protein coupling maps do not always agree, however. This discrepancy is sharpest for Gs activation by receptors that preferentially couple to other G protein families^5,13-15^. Gs stimulates adenylyl cyclases (ACs) to convert ATP into the second messenger cyclic adenosine monophosphate (cAMP)^2,16-20^, which acts through protein kinase A (PKA) and other effectors to govern processes ranging from cardiac function, metabolism, and immunity to neuronal plasticity and cancer progression^19-21^.

The neurotensin receptor 1 (NTSR1) is a prototypical case of these discordant Gs findings. NTSR1 is a promiscuous, Gq-preferring neuropeptide receptor that regulates reward, pain, and motivated behavior^22-26^ and has served as a model target for pathway-selective allosteric modulation^25-27^.Whether NTSR1 couples to Gs has remained controversial, with Gs activation detected in some assays and notably absent in others^5,13,26^. Yet NTSR1 elevates cAMP in cells^17,18^, and its modulation of neuronal GABA release is blocked by PKA inhibition^16^.

Here, we resolve this discrepancy and challenge the premise that subunit dissociation is required for G protein activation, demonstrating that promiscuous Gq-preferring GPCRs activate Gs as an intact heterotrimer. Unlike the canonical Gs-coupled β2-adrenergic receptor, NTSR1 and related Gq-preferring GPCRs—including members of the neurokinin, bradykinin, cholecystokinin, and histamine families— evade dissociation-based Gs biosensors yet stimulate Gs-dependent cAMP production preferentially through group II adenylyl cyclases (AC2, AC4, and AC7) via intact Gαs–Gβγ. Mechanistically, Gβγ reorients rather than dissociates, exposing the Gαs–AC2 interface while retaining a uniquely favorable Gαs αN–Gβγ interaction that Gq-preferring GPCRs lack the receptor-engagement geometry to disrupt. For NTSR1, this Gs-dependent cAMP signaling also operates at endogenous expression levels in primary cortical neurons, confirming that it is not an artifact of heterologous overexpression. Together, these findings establish that, in line with biochemical evidence in isolated membranes dating back more than two decades^7^, Gs can signal as an intact heterotrimer in living cells. Gs coupling has been systematically underestimated in dissociation-based assays, with implications for pathway-selective drug discovery^26,28^and receptor physiology.

## RESULTS

### Detection of Gs coupling by Gq-preferring receptors is assay-dependent

Large-scale profiling studies have expanded the catalog of GPCR–G protein interactions. Reported G protein coupling profiles differ across assay platforms, however, particularly for secondary G protein coupling. The largest profiling effort of its kind, Masuho et al.^5^ ranked 118 native mammalian GPCR coupling preferences using a heterotrimer dissociation-based assay that detects the interaction of free Gβγ with a membrane-anchored GRK3 C-terminal probe (masGRKct assay). In this framework, primary coupling denotes the most efficiently activated G protein, as assessed by kinetics, whereas secondary coupling includes all other activated G proteins. Comparing this dataset with a composite reference of G protein coupling annotations assembled from the IUPHAR/BPS Guide to Pharmacology^29^, GPCRdb^30^, and the Inoue et al. non-dissociation-based chimeric Gα TGFα shedding dataset^15^ revealed complete agreement for Gs-primary receptors with available comparison data (32/32), but only ∼50% agreement for receptors whose primary transducer was not Gs (44/84; **Fig 1A**). The discrepancy was one directional, with 40 non-Gs-primary receptors having a positive composite Gs annotation without a corresponding response in masGRKct (**Fig S1**). For Gq-primary receptors, secondary Gs coupling was particularly discordant, detected for only 7% in Masuho et al^5^ as compared to 90% in Inoue et al^15^ (**Fig 1B**).

**Figure 1.**
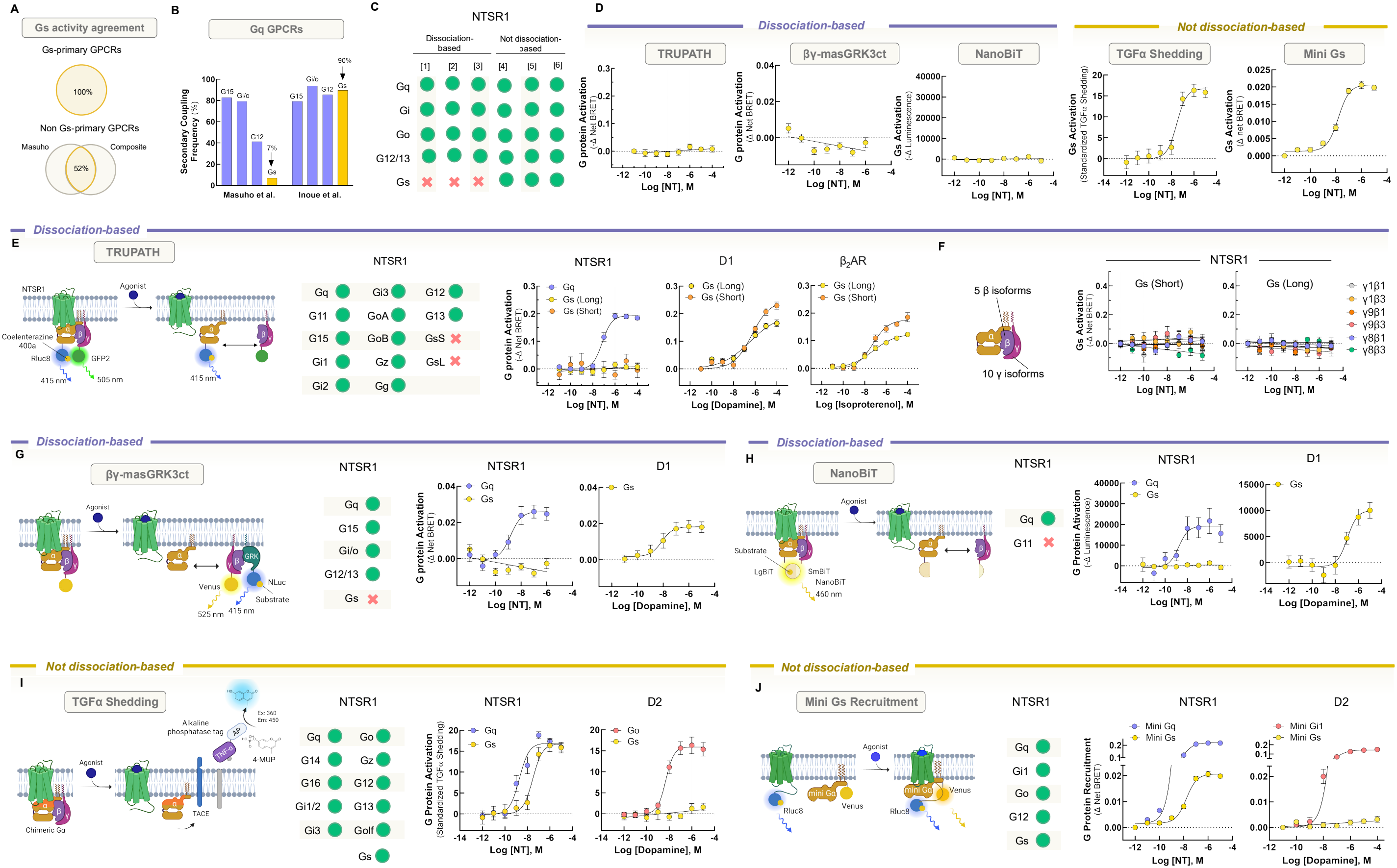
Gs activation by most Gq-preferring GPCRs, including NTSR1, is not detected by assays that rely on heterotrimer dissociation. A) Concordance of Gs coupling calls stratified by coupling hierarchy. Gs assignments from the Masuho et al. kinetic Gβγ–masGRK3ct dataset were compared with a multi-assay composite. **B) Assay-dependent detection of secondary G protein coupling by Gq-preferring receptors**. Bars show the percentage of analyzed Gq-preferring receptors with detectable responses assigned to each indicated secondary G protein group in the Masuho et al. kinetic Gβγ–masGRK3ct dataset and the Inoue et al. chimeric Gα TGFα shedding dataset. **C) Summary of published NTSR1 coupling profiles**. [1] TRUPATH Moore et al. 2025, [2] TRUPATH Olsen et al. 2020, [3] βγ-masGRKct Mashuho et al., [4] TNFα shedding Inoue et al. 2019, [5] TNFα shedding Moore et al. 2025, [6] mini G recruitment Moore et al. 2025. **D) Gαs sensor activation by NTSR1 is platform dependent**. In cells transiently expressing NTSR1 ligand induced Gs activation was measured by dissociation-based assays TRUPATH (GsL), βγ-masGRKct, and NanoBit, and by non-dissociation-based assays TGFα shedding and mini Gs recruitment. **E) Dissociation-based TRUPATH sensors function but do not detect NTSR1 Gs activation**. In [1,2] Every Gα subtype was activated by NTSR1 except Gs. In cells transiently expressing NTSR1, D1R, or β2AR, ligand induced activation of Gαq, Gαs Long, or Gαs Short was measured by TRUPATH (N=3-4). **F) Non retinal isoforms of Gβγ**. 5 different Gβ and 10 Gγ non-retinal isoforms exist. In cells transiently expressing NTSR1, GαsL and GαsS activation was measured with all available TRUPATH sensors (N=3). **G) Dissociation-based masGRKct sensors function but not do detect NTSR1 Gs activation**. In [3] every Gα subtype family was activated by NTSR1 except Gs. In cells transiently expressing NTSR1 or D1R, ligand induced activation of Gαq or Gαs was measured by Gβγ-masGRKct (N=5 NTSR1, N=3 D1R). **H) Dissociation-based split luciferase NanoBit assays function but not do detect NTSR1 Gs activation**. In cells transiently expressing NTSR1 or D1R, ligand induced activation of Gαq or GαsL was measured by NanoBit (N=4). **I) Non-dissociation-based TGFα shedding sensors detect NTSR1 Gs activation and discriminate receptors**. In [1], every Gα subtype was activated by NTSR1 including Gs. In cells transiently expressing NTSR1 or D1, ligand induced activation of Gαq, Gαs, or Gαo was measured by TGFα shedding (N=3). **J) Non-dissociation-based MiniG recruitment assays detect NTSR1 Gs recruitment and discriminate receptors**. In [1] every Gα subtype family was recruited to NTSR1 including Gs. In cells transiently expressing NTSR1 or D2, ligand induced Mini-Gq, Mini-Gs, or Mini-Gi recruitment was measured by BRET (N = 3). For curve parameters see **Supplementary Table 1**. For supporting data, see **Supplementary Figure 1**.

NTSR1, a promiscuous, Gq-preferring GPCR exemplifies this assay-dependent discrepancy. In published profiles, NTSR1 activated Gs sensors selectively in assays not based on heterotrimer dissociation^5,15,26,31^ (**Fig 1C**). To verify this observation, we compared NTSR1 responses across five assay platforms: NTSR1 produced no Gs response in dissociation-based TRUPATH, Gβγ–masGRK3ct, or NanoBiT assays of G protein activation, but elicited concentration-dependent responses in non-dissociation-based TGFα shedding and mini-Gs recruitment assays (**Fig 1D**). This discrepancy could reflect limited sensitivity in dissociation-based assays or insufficient selectivity of the engineered non-dissociation-based G protein probes. To evaluate these alternatives, we confirmed that dissociation-based Gs sensors were functional and non-dissociation-based Gs sensors were not non-specific.

Dissociation-based TRUPATH measures activation as a reduction in bioluminescence resonance energy transfer (BRET) between an Rluc8-tagged Gα and GFP2-tagged Gγ^6^ (**Fig 1E**). Consistent with the report that NTSR1 activates all 12 protein TRUPATH sensors, except for Gs^26^, NTSR1 activated Gq but neither Gs splice-variant (i.e., Gs long, GsL; Gs short, GsS). The Gs-primary dopamine D1 receptor (D1R) and β2-adrenergic receptor (β2AR) activated both Gs sensors, confirming their function. Because Gβγ composition can influence TRUPATH sensor performance, we evaluated six combinations of Gβγ pairings across both Gs splice variants (**Fig 1F**). None detected an NTSR1 Gs response. We next examined the dissociation-based Gβγ–masGRK3ct biosensors used in Masuho et al.^5^ (**Fig 1G**). Previous profiling detected NTSR1 coupling to representatives of all G protein families (i.e., Gq, G15, Gi/o, and G12/13), except for Gs^5^. Consistent with that profile, we detected NTSR1 activation of Gq but not Gs. D1R activated Gs, confirming sensor function. In a luminescence-based dissociation assay measuring separation of complementary NanoBiT fragments fused to Gα and Gγ^13^ (**Fig 1H**), NTSR1 stimulated Gq but not Gs dissociation, while D1R activated the Gs sensor.

In contrast, in the non-dissociation-based TGFα shedding assay, NT activated the Gs sensor. This platform uses Gαq-backbone constructs bearing the six C-terminal residues of other Gα subtypes, translating receptor recognition of the substituted tail into a common downstream shedding response^15^ (**Fig 1I**). We previously detected NTSR1-mediated activation of all 11 sensors, including Gs^26^. Here, NTSR1 activated both Gq and Gs to the same extent. The Gi/o selective dopamine D2 receptor (D2R) activated the Go but not Gs sensor under the same assay conditions, indicating sensor selectivity. In another non-dissociation-based assay, we assessed recruitment of Venus-tagged mini-G proteins to Rluc8-tagged receptors by BRET (**Fig 1J**)^32^. Consistent with our previous observation that NTSR1 recruits five mini-G probes (Gq, Gi, Go, G12, Gs)^26^, activated NTSR1 recruited both mini-Gq and mini-Gs. D2R recruited mini-Gi1 but not mini-Gs, confirming receptor discrimination. Together, these results indicate that discrepancies in the detection of NTSR1-mediated Gs activation are not due to poorly performing sensors and segregate according to whether the assay relies on G protein dissociation.

### NTSR1 activates Gs to elevate cellular cAMP

Given the discrepant detection of NTSR1-mediated Gs activation and the reliance of non-dissociation-based assays on genetically modified, non-native G proteins, we examined downstream cAMP to determine whether NTSR1 elicits a functional Gs-dependent response. We measured cAMP generation in real time using the BRET-based EPAC cAMP biosensor, detecting robust cAMP generation following activation of endogenous β2AR and transiently expressed D1R and NTSR1 (**Fig 2A**). Neurotensin (NT)-induced cAMP generation was NTSR1 dependent. While cAMP is most closely associated with Gs activation, Gq can indirectly elevate cAMP levels through Ca^2+^/Calmodulin signaling^18,33^. To determine which Gα protein(s) contribute to NTSR1-mediated cAMP generation, we iteratively overexpressed one of fourteen non-retinal Gα proteins in HEK293T cells and measured cAMP generation following NTSR1 activation (**Fig 2B-C**). Overexpression of either Gs isoform doubled cAMP generation, whereas overexpression of other Gα protein reduced it to varying extents. These results suggest that NTSR1-mediated cAMP generation is Gs-mediated.

**Figure 2.**
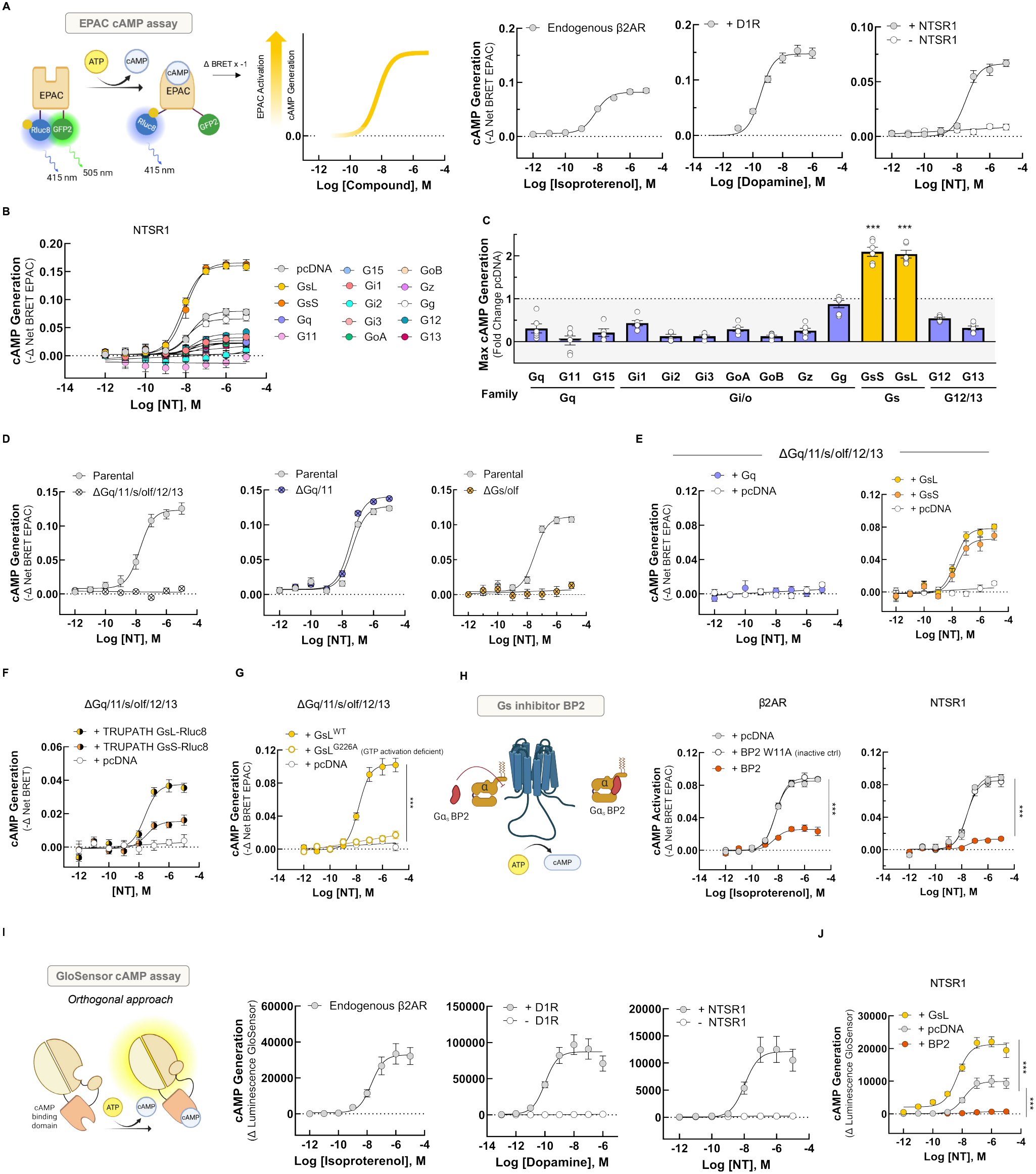
NTSR1 elevates cellular cAMP through activation of Gs. A) cAMP generation was measured by EPAC. In cells transiently expressing NTSR1 or D1R, or endogenously expressing β2AR, ligand-induced cAMP generation was measured by EPAC BRET (N=3). **B-C) NTSR1 cAMP generation is potentiated by Gαs**. HEK293T cells expressing NTSR1 received pcDNA (N = 9) or one of 14 displayed Gα constructs: GsL, GsS, Gq, G11, G15, Gi1, Gi2, Gi3, GoA, GoB, Gz, Gg, G12, or G13 (N = 3). EPAC BRET measured NT-induced cAMP (B). Maximal responses were compared by ordinary one-way ANOVA, ***p<0.0001 (C). **D) NTSR1 cAMP generation is Gαs dependent**. In cells lacking every Gα isoform but Gi/o (ΔGq/11/s/olf/12/13), cells lacking Gq/11 (ΔGq/11), cells lacking Gs/olf (Δ Gs/olf) and their respective parentals transiently expressing NTSR1, ligand-induced cAMP generation was measured by EPAC BRET (N=3). **E) NTSR1 cAMP generation is rescued by Gαs in ΔGq/11/s/olf/12/13 cells**. ΔGq/11/s/olf/12/13 cells transiently expressing NTSR1 were supplemented with Gαq, GαsS, GαsL or pcDNA. Ligand-induced cAMP generation was measured by EPAC BRET (N=4). **F) Gαs TRUPATH sensors but not Gαq rescue cAMP generation in ΔGq/11/s/olf/12/13 cells**. ΔGq/11/s/olf/12/13 cells transiently expressing NTSR1 were supplemented with Gαq-Rluc8, GαsS-Rluc8, GαsL-Rluc8 or pcDNA. Ligand-induced cAMP generation was measured by EPAC BRET (N=6). **G) NTSR1 cAMP generation required G protein GTP exchange**. ΔGq/11/s/olf/12/13 cells transiently expressing NTSR1 were supplemented with either WT GαsL, G226A GαsL or pcDNA. Ligand-induced cAMP generation was measured by EPAC BRET (N=4). F (1, 122) = 6.454, *p<0.05. **H) NTSR1 cAMP generation is inhibited by selective Gs inhibitor BP2**. *Illustration of Gs cAMP signaling by BP2 inhibitor*. HEK293T cells transiently expressing NTSR1 or endogenous β2AR, were supplemented with selective Gs inhibitor BP2 or its control plasmids BP2 W11A. Ligand-induced cAMP generation was measured by EPAC BRET (N=3). NTSR1 F (1, 90) = 10.32, β2AR F (1, 90) =111.3, ***p<0.0001. **I) cAMP generation was measured by GloSensor**. In cells transiently expressing NTSR1, D1R, or endogenous β2AR, ligand-induced cAMP generation was measured by GloSensor luminescence assay (N = 6). **J) NTSR1 cAMP generation measured by GloSensor is Gs dependent**. HEK293T cells transiently expressing NTSR1 were supplemented with either GαsL or BP2. Ligand-induced cAMP generation was measured by GloSensor luminescence assay (N = 6). pcDNA vs GαsL F (2, 423) = 88.24, ***p<0.0001; pcDNA vs BP2 F (2, 423) = 6.414, ***p<0.0001. For curve parameters see **Supplementary Table 2**. For supporting data, see **Supplementary Figure 2**.

To evaluate the contribution of G proteins expressed at their native levels to the NTSR1 cAMP response, we used HEK293 cells genetically engineered to lack specific compliments of G proteins. NTSR1 cAMP generation was lost in cells expressing no stimulatory Gα isoforms (ΔGq/11/s/olf/12/13) and in cells lacking the Gs family (ΔGs/olf), but it was retained in cells lacking the Gq family (ΔGq/11; **Fig 2D**). Overexpression of Gαs, but not Gαq, rescued cAMP generation in ΔGq/11/s/olf/12/13 cells (**Fig 2E**). Although Gs TRUPATH dissociation was not detected following NTSR1 activation, overexpression of the Gαs TRUPATH sensors also rescued NTSR1-mediated cAMP generation, suggesting that the sensors couple productively to NTSR1 without reporting heterotrimer dissociation (**Fig 2F**). We performed rescue experiments with a Gαs mutant that binds to the receptor but can no longer undergo GTP exchange-stimulated conformational change (GαsL G226A)^34^. This mutant failed to rescue cAMP generation in ΔGq/11/s/olf/12/13 cells (**Fig 2G**) and blunted cAMP generation in genetically intact HEK293T cells (**Fig S2**), consistent with NTSR1 mediating cAMP through an active, GTP-bound Gαs. In addition to genetic ablation, we inhibited endogenous Gαs using the selective Gs inhibitor BP2, which occludes the canonical AC binding site on Gαs^35^. Overexpression of BP2, but not its control (W11A), blocked NTSR1-mediated cAMP production as well as that mediated by β2AR (**Fig 2H**).

To ensure that our results were not biased by the EPAC biosensor or an artifact of BRET, we also measured cAMP responses using the GloSensor, which produces luminescence upon cAMP binding^36^ (**Fig 2I**). We again observed robust, receptor-dependent cAMP generation by β2AR, D1R, and NTSR1. In this assay, consistent with EPAC-based observations, NTSR1-mediated cAMP generation was elevated with Gαs overexpression and attenuated by the Gs inhibitor BP2 (**Fig 2J**). Together, these results indicate that NTSR1 elevates cellular cAMP levels via activation of Gαs.

### NTSR1 cAMP generation is mediated by group II adenylyl cyclases

To understand how NTSR1 Gs activation leads to cAMP increases, we sought to determine the enzyme(s) responsible. Nine membrane-bound adenylyl cyclases (ACs) are stimulated by Gαs, grouped according to their functional regulation^9^ (**Fig 3A**). Group I is additionally stimulated by Ca^2+^/calmodulin, Group II is conditionally stimulated by Gβγ, and Group III is largely inhibited by Gβγ and Gαi/o.

**Figure 3.**
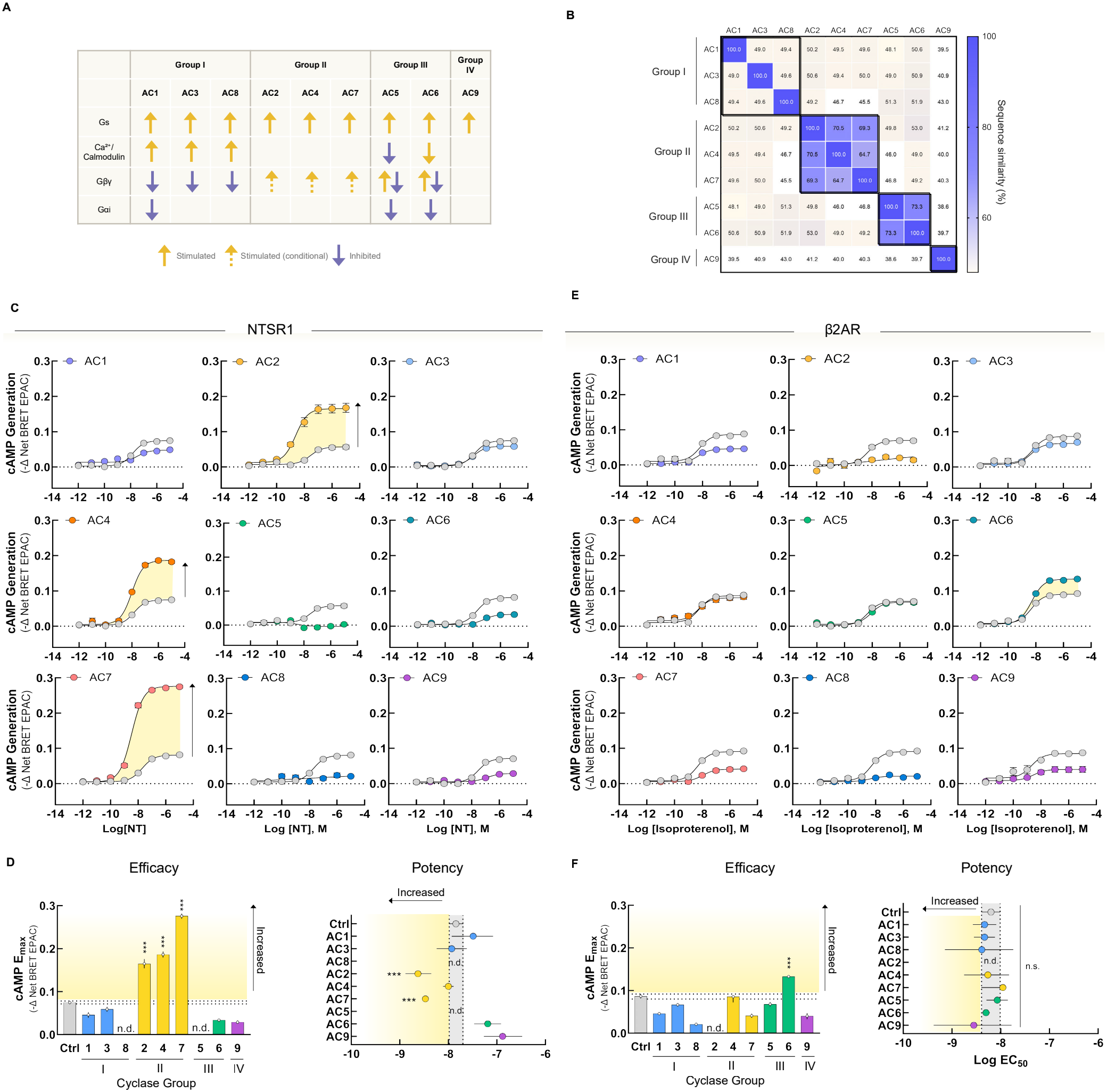
NTSR1 elevates cAMP through Group II cyclases at the plasma membrane. A) Isoform-specific regulation of mammalian transmembrane adenylyl cyclases. Adenylyl cyclase (AC) isoforms are organized by their conventional regulatory classification: Group I, AC1/AC3/AC8; Group II, AC2/AC4/AC7; Group III, AC5/AC6; and Group IV, AC9. Yellow upward arrows indicate stimulation, blue downward arrows indicate inhibition, and hatched upward arrows indicate conditional stimulation requiring a coincident activator, such as Gαs. All nine isoforms are stimulated by Gαs. Calcium/calmodulin stimulates Group I isoforms, with weaker stimulation of AC3, whereas free Ca^2+^ inhibits AC5 and AC6 independently of calmodulin. Gβγ inhibits Group I isoforms and conditionally stimulates Group II isoforms; Gαi inhibits AC1, AC5, and AC6. Opposing arrows for Gβγ regulation of AC5/AC6 denote context-dependent effects: conditional stimulation is observed in biochemical and cellular assays, whereas inhibition has also been reported in overexpression systems. The schematic summarizes selected regulatory relationships. **B) Pairwise amino-acid sequence similarity among human transmembrane adenylyl cyclase isoforms**. Heatmap showing sequence similarity between full-length human AC1–AC9 proteins. Rows and columns are ordered by regulatory group: Group I, AC1/AC3/AC8; Group II, AC2/AC4/AC7; Group III, AC5/AC6; and Group IV, AC9. Cell values indicate the percentage of global alignment columns containing residue pairs with a positive BLOSUM62 substitution score, including identical residues and conservative substitutions. Gap-containing columns contribute to the alignment length but not to the similar-residue count. Increasing blue-to-purple intensity denotes greater similarity. Pink outlines delineate AC groups. Diagonal values represent self-comparisons and are 100%. **C-D) NTSR1 cAMP generation is potentiated by Group II cyclases**. HEK293T cells transiently expressing NTSR1 were supplemented with AC1, AC2, AC3, AC4, AC5, AC6, AC7, AC8, AC9, or pcDNA. Ligand-induced cAMP generation was measured by EPAC BRET. C) Individual NT concentration-response curves. D) Efficacy and potency summary data. (N=3 AC1, AC3, AC4, and AC6-9, N=6 AC2 and AC5). ***p<0.0001 (t-test). **E-F) β2AR cAMP generation is only potentiated by AC6**. HEK293T cells endogenously expressing β2AR were supplemented with AC1, AC2, AC3, AC4, AC5, AC6, AC7, AC8, AC9, or pcDNA. Ligand-induced cAMP generation was measured by EPAC BRET. E) Individual isoproterenol concentration-response curves. D) Efficacy and potency summary data. (N=3). ***p<0.0001 (t-test). For curve parameters see **Supplementary Table 3**. For supporting data, see **Supplementary Figure 3**.

Group II and III cyclases are unique in that they share within-group sequence similarity in addition to functional regulators^14,30^ (**Fig 3B**). We iteratively overexpressed each AC and assessed ligand-induced NTSR1- and β2AR-mediated cAMP generation. NTSR1-mediated cAMP generation was increased >3-fold with AC2, AC4, and AC7, which belong to Group II. AC2 and AC7 additionally increased NT potency. Overexpression of other ACs either inhibited or did not alter NTSR1-mediated cAMP generation (**Fig 3C, D**). This pattern was not observed for endogenous β2AR-mediated cAMP generation, which was either inhibited or unchanged by AC supplementation, except for modest elevation by AC6 (**Fig 3E,F**). Overexpressing β2AR did not reveal a Group II potentiation, and AC6 enhancement was lost (**Fig S3**). These data suggest that NTSR1-mediated cAMP can be mediated by the Group II cyclases. This is of particular interest because of the high expression of Group II member AC2 in neurons, cells that co-express NTSR1^31-33^.

### NTSR1 cAMP generated is mediated by an intact Gαs-βγ heterotrimer

Group II cyclases are characterized by their conditional stimulation by Gβγ^20,37^. To investigate the role of Gβγ in NTSR1 cAMP generation, we monitored ligand-induced Gβγ association with ACs by BRET (**Fig 4A**). Following NTSR1 stimulation, we observed Gβγ recruitment to AC2 but not AC5, whereas β2AR stimulation did not increase Gβγ association with either cyclase (**Fig 4A**). Because our previous data indicate that NTSR1-mediated cAMP generation is Gαs-dependent, we also monitored GαS association with ACs by BRET (**Fig 4B**). NTSR1 stimulation promoted Gαs recruitment to AC2 but not AC5 (**Fig 4B**). This recruitment was specific to Gαs, as no association of Gαq or Gαi with AC2 was observed. In contrast, β2AR stimulation promoted robust Gαs recruitment to both AC2 and AC5 (**Fig 4B**). Together, these data suggest that NTSR1 selectively promotes the association of both Gαs and Gβγ with AC2. Combined with the inability to detect heterotrimer dissociation, these data suggest that NTSR1 may promote cAMP generation through intact Gαs-βγ heterotrimers.

**Figure 4.**
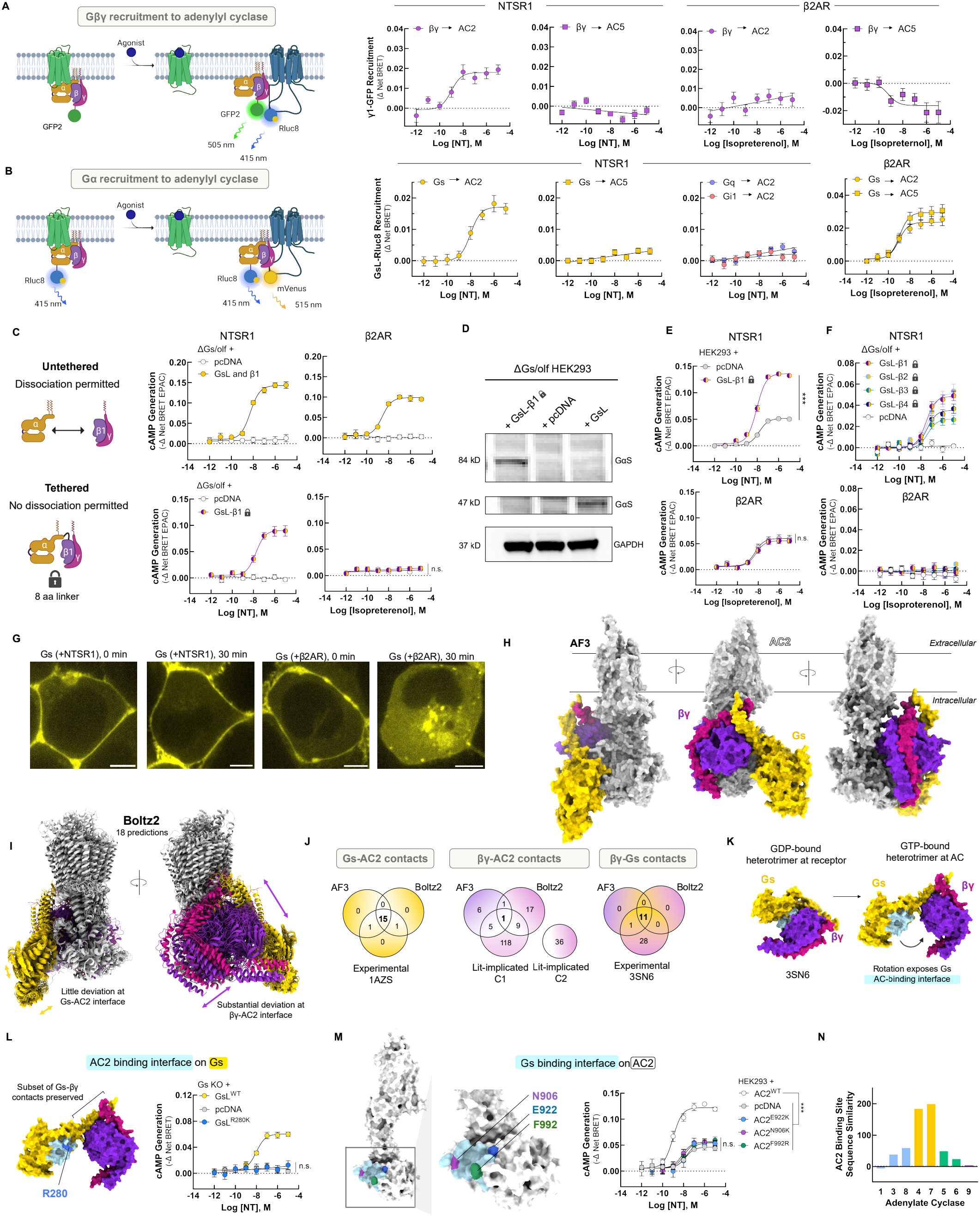
NTSR1 elevates cAMP via an intact GαS-β-γ heterotrimer binding group II cyclases. A) Receptor activation-induced Gβγ association with ACs. In cells transiently expressing NTSR1 (N=3) or β2AR (N=6), ligand-induced Gγ-GFP2 recruitment to Rluc8-AC2 or Rluc8-AC5 was measured by BRET. **B) Receptor activation-induced Gα association with ACs**. In cells transiently expressing NTSR1 or β2AR, ligand-induced GsL-Rluc8 recruitment to Venus-AC2 or Venus-AC5 was measured by BRET (N=4). Gi1-Rluc8 and Gq-Rluc8 recruitment was measured to Venus-AC2 following NTSR1 activation (N=5). **C) A GsL-β1 tethered construct rescues NTSR1- but not β2AR-medicated cAMP**. GsL was tethered to β1 by an 8 amino acid linker to prevent heterotrimer dissociation (GsL-β1). ΔGs/olf cells transiently expressing NTSR1 were supplemented with either untethered (N=3) or tethered (N_NTSR1_ = 3; N_β2AR_ = 4) GsL and β1. Ligand-induced cAMP was measured by EPAC BRET. **D) Immunoblot confirms GsL-β1 integrity**. Representative immunoblots of ΔGs/olf cells transiently expressing pcDNA, untethered GsL, or the GsL–β1 fusion. Anti-Gs/olf detects the expected full-length fusion without a band at the size of untethered GsL. GAPDH served as a loading control. **E) GsL-β1 tethered construct elevates NTSR1- but not β2AR-medicated cAMP**. HEK293T cells transiently expressing NTSR1 (N=4) and endogenous β2AR (N=3) were supplemented with either tethered GsL-β1 or the equivalent amount of empty pcDNA vector. Ligand-induced cAMP was measured by EPAC BRET. NTSR1 F (1, 138) = 463.3, ***p<0.0001. **F) Comparison of tethered construct performance across β isoforms**. GsL was tethered to -β1, -β2, -β3, or -β4 by an 8 amino acid linker to prevent heterotrimer dissociation (GsL-β1-4). ΔGs/olf cells transiently expressing NTSR1 (N=6) and endogenous were β2AR (N=6) supplemented with tethered constructs, and ligand-induced cAMP was measured by EPAC BRET. **G) Gs remains predominantly plasma membrane-associated following NTSR1 but not β2AR activation**. ΔGs/olf HEK293 cells stably expressing EGFP-GNAS were transiently transfected with 3xHA-NTSR1-mScarlet or HaloTag-β2AR. Cells were treated with 1µM NT or isoproterenol, respectively, for 30 min. Images representative from N=3. Scale bar, 10 µm. **H) Full-length AC2–Gs heterotrimer complex predicted by diffusion co-folding model Alpha Fold 3 (AF3)**. Surface rendering highlights gross complex arrangement. **I) Full-length AC2–Gs heterotrimer complex predicted by diffusion co-folding model Boltz-2**. 18 predictions are superimposed to highlight intramodel consistency in the placement of the Gs-AC2 interface and variability in the placement of the Gβγ-AC2 interface. **J) Comparison of G protein–AC2 contacts identified in co-folding models with previously defined interfaces**. Venn diagrams depict overlap in predicted and experimentally defined contacting residues. (*Left*) AC2 residues contacting Gαs in models and experimental PDB 1AZS. Agreement between models is high and overlap with previously defined Gs interface is complete. (*Middle*) AC2 residues contacting βγ in models and C1- and C2- literature-implicated regions. Agreement between modes is low and overlap with previously defined βγ binding interfaces is low. (*Right*) Gs residues contacting βγ in models and receptor-bound PDB 3SN6. Agreement between models is high. A subset of Gs-βγ contacts (αN region) are preserved between the experimental receptor-bound structure and active heterotrimer model. **K) Models predict βγ rotates to expose the canonical Gs-AC2 interface on Gs while maintaining αN regional contacts**. Comparison of AC2 binding interface when Gs is bound at receptor vs the active heterotrimer model. **L) Validation of predicted Gs-AC2 contacts on Gs**. Surface representation of Gs active heterotrimer model with AC2 contacts in blue. NTSR1-mediated cAMP generation was monitored in ΔGs/olf cells supplemented with wild-type GsL, GsL contact point mutant R280K, or empty pcDNA vector. **M) Validation of predicted Gs-AC2 contacts on Gs**. Surface representation of AC2 with Gs contacts in blue. NTSR1-mediated cAMP generation was monitored in HEK293T cells supplemented with wild-type AC2, AC2 contact point mutants N906K, E922K, and F992R, or empty pcDNA vector. N = 3. F (5, 270) = 49.05, ***<0.0001 **N) Comparison of active heterotrimer binding site sequence conservation across ACs**. Predicted Gs heterotrimer-AC2 contacts are highly and selectively conserved across Group II ACs. For curve parameters see **Supplementary Table 4**. For supporting data, see **Supplementary Figure 4**.

To test this, we engineered a tethered construct in which an eight-amino-acid peptide links Gαs to Gβ1 and prevents their physical dissociation (**Fig 4C-D**). While overexpression of untethered GαsL and Gβ1 robustly rescued both NTSR1- and β2AR-mediated cAMP generation in ΔGs/olf cells, the tethered construct only rescued NTSR1-mediated signaling (**Fig 4C**). A longer 25-amino-acid tether did not change these results (**Fig S4B**). Western blotting confirmed that GαsL-Gβ1 expressed as a single fusion protein at the anticipated molecular weight, with no cleavage products at the size of GαsL alone (**Fig 4D and S4A**). Overexpression of GαsL-Gβ1 in genetically intact cells potentiated NTSR1-mediated cAMP generation, whereas it did not change β2AR-mediated cAMP generation (**Fig 4E**). These results did not depend on the Gβ subtype: all four Gβ isoforms (Gβ1–4) tethered to GαsL rescued NTSR1-mediated cAMP generation in Gαs KO cells while none rescued β2AR-mediated cAMP generation (**Fig 4F**). Together, these data provide evidence that NTSR1 can mediate cAMP generation through an intact G protein heterotrimer.

To support this, we also examined Gαs membrane dissociation. Upon GTP binding and Gβγ dissociation, Gαs is depalmitoylated, leading to its redistribution from the plasma membrane to intracellular membranes^38^. Thus, we reasoned that Gαs should remain at the plasma membrane following NTSR1 stimulation if the G protein heterotrimer remains intact. To test this, we observed the localization of EGFP-tagged Gαs using confocal microscopy^39^. While stimulation of β2AR led to the robust relocalization of Gs, stimulation of NTSR1 did not noticeably alter Gs localization on the plasma membrane, consistent with no G protein heterotrimer dissociation (**Fig 4G**).

### In the active heterotrimer, Gβγ reorients, allowing canonical Gs-AC2 association

To evaluate the likelihood that an Gαs-βγ heterotrimer could physically bind AC2, we used diffusion-based co-folding models to predict its structure. We generated an AlphaFold 3 (AF3) model of Gαs, Gβγ, and full-length AC2. Without constraints, the model positioned Gαs at the C1 cytosolic domain of AC2, consistent with previously reported structures^4^, in an orientation that still permits Gαs and Gβγ to interact with the plasma membrane (**Fig 4H**). In this model, Gβγ remained bound to the N terminus of Gαs but was rotated relative to its position in the inactive heterotrimer. To test the reproducibility of this model, we generated 18 additional models using Boltz-2 and superimposed them (**Fig 4I**). With AC C2 alignment, the position of Gαs was consistent across the Boltz-2 models (mean backbone RMSD 3.77 Å), the AF3 model, and a previously reported Gs-AC2 C1 catalytic domain structure (**Fig 4J**). In contrast, the position of Gβγ was variable within (mean backbone RMSD 19.56 Å across Boltz-2 models) and between models. Only one Gβγ–AC2 binding site was shared among our models, and none of the previously described binding modes were observed. Gβγ binding to Gαs remained consistent across models. 11 of the 39 previously described Gαs–Gβγ contacts are predicted to be retained at the αN region of Gαs following Gβγ rotation likely upon GDP-GTP exchange. This exposes the AC-binding interface of Gαs without requiring heterotrimer dissociation (**Fig 4J-K**).

We experimentally tested these models, generating Gs and AC2 mutants that our model predicted to disrupt the Gs heterotrimer-AC2 interaction. GαsL R280K, a previously characterized mutation at the AC2-binding interface that selectively disrupts AC association^40^, failed to rescue NTSR1- or β2AR-driven cAMP production, indicating that this residue is required for Gαs-dependent signaling (**Fig 4L**). Mutations to AC2 at modeled and experimental Gs-AC interface N906K, E922K, and F992R (previously described^41,42^) failed to enhance NTSR1-mediated cAMP generation compared to empty pcDNA vector and in contrast to wild-type AC2 (**Fig 4M**). The predicted heterotrimer contact sites on AC2 are highly conserved among Group II cyclases AC4 and AC7 but not among other groups, which may explain why only these cyclases potentiate heterotrimer cAMP generation by NTSR1 (**Fig 4N**). Together, these data support a model in which Gαs–Gβγ dissociation is not required for Gs-mediated signaling.

### NTSR1 is one of multiple Gq-preferring GPCRs that raise cAMP through intact Gs heterotrimers

The discrepancies among G protein activation assays are not unique to NTSR1. From the Masuho et al. screen^5^, we identified at least nine other GPCRs that, like NTSR1, activated every dissociation-based sensor tested except for Gs: neurokinin receptors 1, 2, 3 (NK1, NK2, NK3), bradykinin receptor 2 (BK2), cholecystokinin receptor 2 (CCK2), histamine H1 (HRH1), galanin receptor 2 (GAL2), orexin receptor 1 (OX1), and endothelin receptor B (ETB; **Fig 5A**). These are Class A GPCRs reported to be highly promiscuous and Gq-preferring, apart from ETB, which is annotated as Gi/o-primary but robustly activates Gq. Most are peptide receptors. We therefore considered these receptor candidates that could also signal through Gαs without promoting its dissociation (**Fig 5B**). We compiled a panel of 4 receptors to validate experimentally: NK1, BK2, CCK2, and H1. We compared them to β2AR and the canonical, less promiscuous Gq-GPCR 5-HT2A. All tested receptors except 5-HT2A promoted robust, receptor-dependent cAMP generation (**Fig 5C**). This cAMP generation was lost in ΔGαs/olf cells and rescued by Gαs overexpression. For NK1, BK2, CCK2, and H1, but not β2AR or 5-HT2A, overexpression of AC2 enhanced cAMP generation. Finally, overexpression of the tethered GαsL-Gβ1 construct enhanced cAMP generation by all four validation candidates, but not by β2AR or 5-HT2A. For two of these receptors, NK1 and BK2, we also confirmed that we observe Gβγ recruitment to AC2 but not AC5, even when Gαs activation was not detected by masGRKct assay (**Fig S6A-D**). Together, these results indicate that Gs activation without dissociation occurs for a subset of Class A GPCRs characterized by high promiscuity and Gq-preference, including the targets of dozens of FDA-approved medications (**Fig S7**).

**Figure 5.**
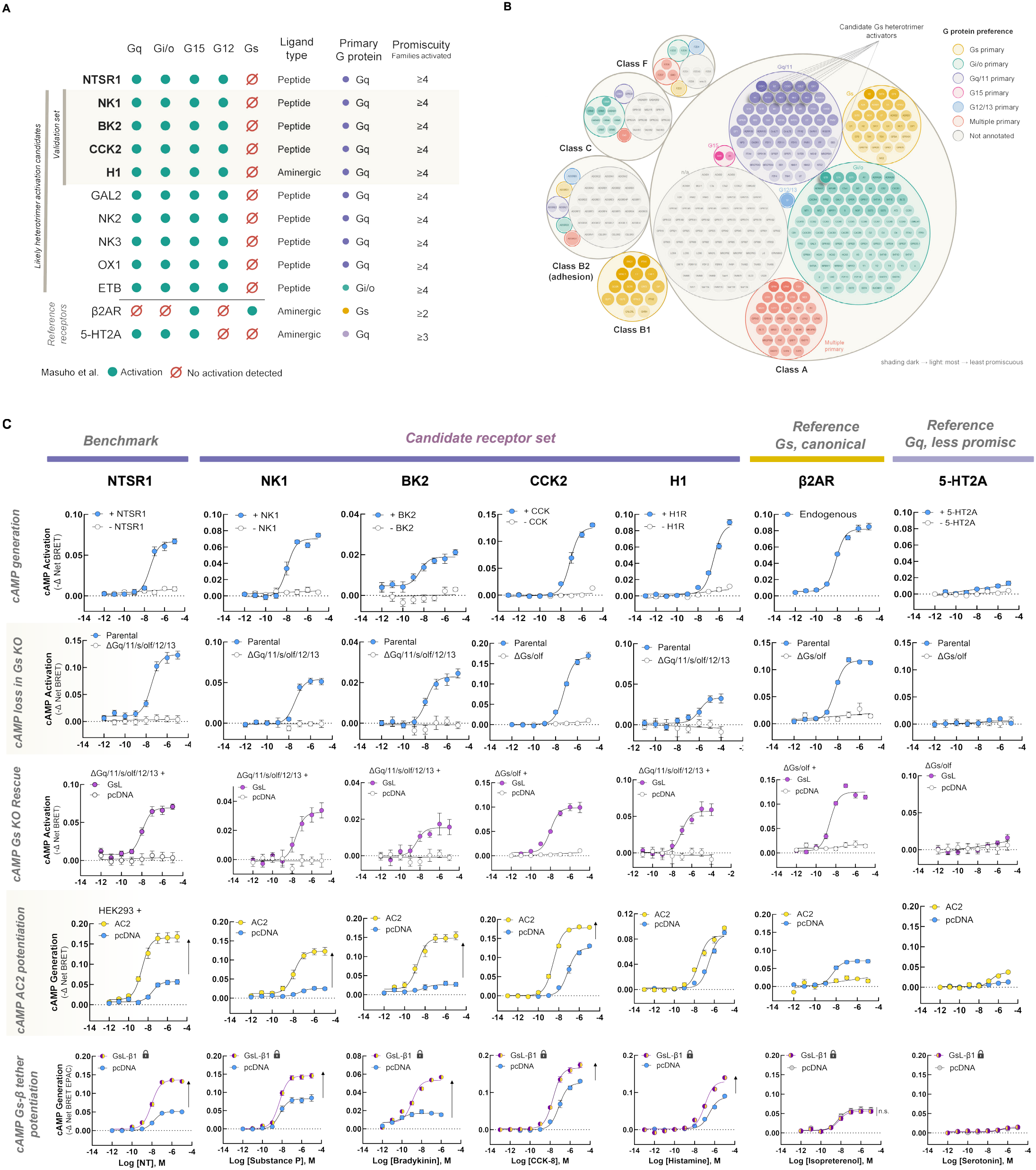
Multiple promiscuous, Gq-preferring GPCRs can elevate cAMP through intact Gs heterotrimers. **A) NTSR1-like coupling profiles identify candidate activators of intact Gs heterotrimers.** Ten promiscuous receptors share an NTSR1-like dissociation-based activation profile (NTSR1, TACR1, TACR2, TACR3, BDKRB2, CCKBR, HRH1, GALR2, HCRTR1, EDNRB). Published Mashuho et al. profiles show masGRKct assay activation of four assayed G protein families (Gq, Gi/o, G15, and G12/13), but no detectable Gs activation. Nine are Gq/11-primary; ETB is Gi/o-primary. β2AR and 5-HT2A provide reference profiles. Filled and slashed circles indicate detected and undetected activation, respectively. Shading marks the selected validation set; adjacent columns indicate ligand type, primary G protein, and coupling breadth. **B) Candidate Gs heterotrimer activators cluster among Gq-preferring, broadly coupled class A GPCRs**. Nested circles organize 376 non-odorant human GPCRs by receptor class and primary G-protein preference, with areas proportional to receptor counts. Colors indicate coupling preference, darker shading indicates broader coupling, and gray denotes unannotated receptors. Outlined, labeled dots identify the ten receptors in A. Annotations prioritize Masuho et al. kinetic BRET profiles (118 receptors), supplemented by GPCRdb/Guide to Pharmacology annotations (258 receptors). **C) All candidate Gs heterotrimer activators in the selected validation set signal via intact Gs**. NK1, BK2, CCK2, and H1R exhibit NTSR1-like, Gs-dependent cAMP signaling potentiated by AC2 and tethered Gs. Agonist-induced cAMP was measured by EPAC BRET in cells transiently expressing the indicated receptors, except β2AR, which was endogenous. NTSR1 and β2AR data from Figures 1–4 provide benchmarks. Rows, top to bottom, show receptor-dependent responses (N = 3–4), parental versus indicated G-protein-knockout cells, GαsL rescue, AC2 potentiation, and tethered GαsL–β1 potentiation; expression controls received empty vector (pcDNA). For both knockout and rescue experiments, N = 3 for CCK2 and 5-HT2A; 4 for NTSR1, BK2, H1R, and β2AR; and 6 for NK1. For AC2 potentiation, N = 3 for CCK2, H1R, β2AR, and 5-HT2A; 4 for NK1 and BK2; and 6 for NTSR1. For tethered GαsL–β1 potentiation, N = 3 for all receptors. For curve parameters see **Supplementary Table 5**. For supporting data, see **Supplementary Figures 6 and 7**.

### The structural determinants of GPCR-Gs binding and heterotrimer dissociation are distinct

We next aimed to determine why these promiscuous receptors dissociate G protein heterotrimers of every other family except for Gs. Gα proteins associate with GPCRs through their highly variable C termini, with the last six amino acids contributing to G protein binding and selectivity^13,43^. We swapped the last six amino acids of Gαs and Gαq and measured dissociation by TRUPATH to determine whether this variable region accounts for the differences between Gs and Gq dissociation (**Fig 6A-B**). Neither NTSR1 nor NK1 dissociated native Gs, but both robustly activated a Gαq-based chimera carrying the Gαs C terminus (Gq^Gs C-term^), suggesting that the Gαs C terminus can engage these receptors and does not prevent dissociation (**Fig 6A**). The canonical Gαi/o-coupled receptor D2R remained unable to activate the Gq^Gs C-term^ chimera, indicating its signal is not non-specific (**Fig S8A**). This chimera may serve as an alternative sensor in the TRUPATH panel to detect Gs activity from Gs activating, non-Gs-dissociating receptors. Although both NTSR1 and NK1 receptors activated Gq, a Gαs-based chimera carrying the Gαq C-terminus (Gs^Gq C-term^) showed no dissociation, indicating that the body of Gαs can prevent dissociation even when its C terminus is engaged with the receptor (**Fig 6B**). This Gs^Gq C-term^ chimera was capable of being activated, for example by the Gs-primary D1R (**Fig S8B**), suggesting the determinants of dissociation lie outside the G protein C-terminus.

**Figure 6.**
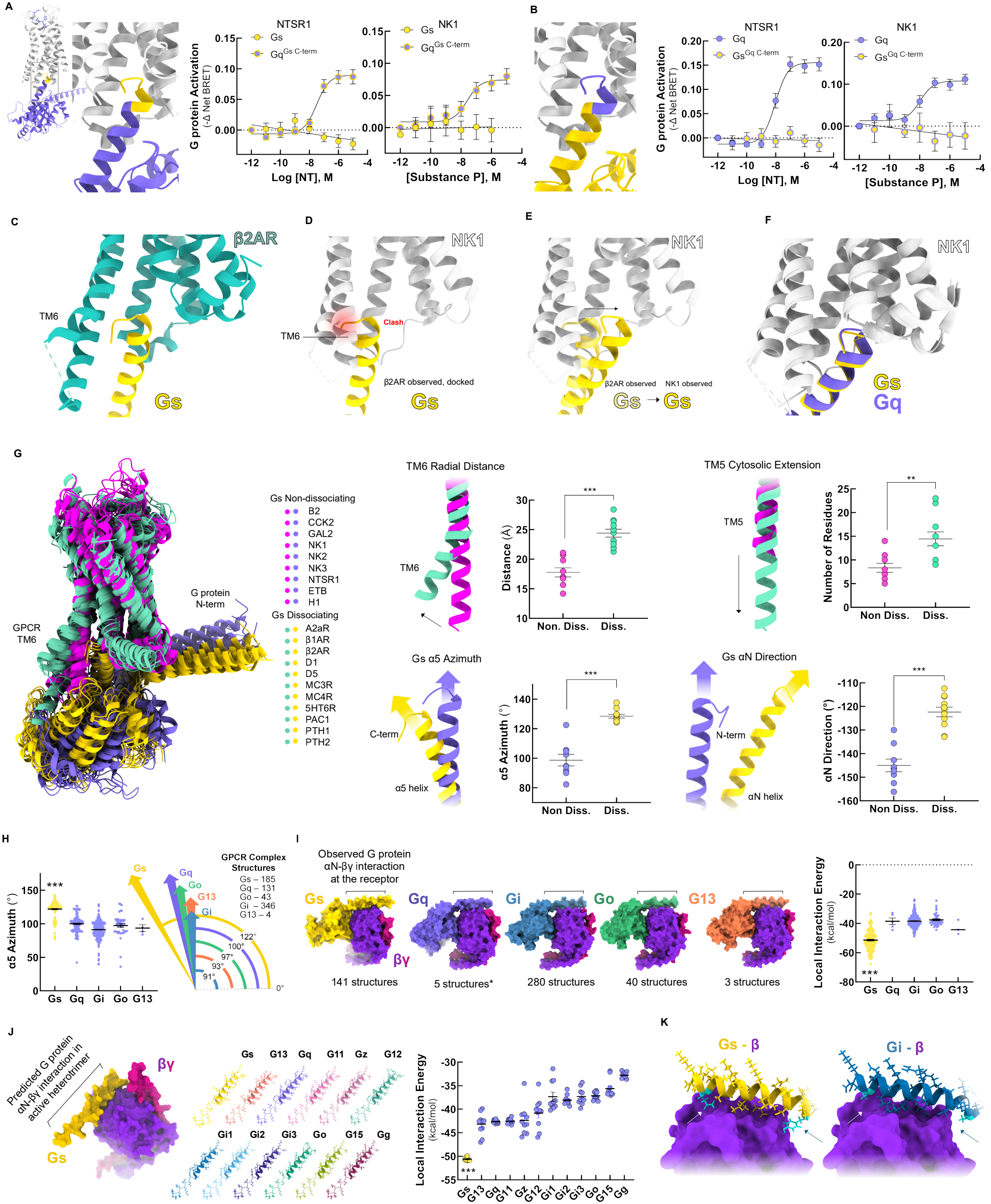
Dissociating Gs’s unusually stable αN-βγ interaction requires a pose Gq-preferring receptors cannot accommodate. **A) A Gq**^**Gs C-term**^ **chimeric G protein detects NTSR1 and NK1 Gs activation.** Gα proteins engage the GPCR with their C-termini; NTSR1-Gq (8fMZ) based illustration. The 6 C-terminal amino acids of Gq in the Gq-RLuc8 TRUPATH sensor (Gq^WT^-Rluc8) were substituted for those of Gs (Gq^Gs C-term^-Rluc8). Ligand-induced activation was assessed in cells transiently expressing NTSR1 (N=6) or NK1 (N=8). **B) A Gs**^**Gq C-term**^ **chimeric G proteins fails to detect NTSR1 and NK1 Gq activation**. The 6 C-terminal amino acids of Gs in the GsL-RLuc8 TRUPATH sensor (Gs^WT^-Rluc8) were substituted for those of Gq (Gs^Gq C-term^ Rluc8). Ligand-induced activation was assessed in cells transiently expressing NTSR1 (N=6) or NK1 (N=8). **C) In β2AR, Gs occupies a pocket created by TM6 displacement**. The outward-displaced cytoplasmic end of β2AR TM6 accommodates the Gαs α5 helix (PDB 3SN6). **D) NK1 cannot accommodate Gs in the β2AR position**. Placement of Gαs in its β2AR-bound position within NK1 illustrates a steric clash with the less outward-displaced NK1 TM6. **E) Gs adopts a different orientation in the NK1 pocket**. Comparison of the β2AR-bound Gαs position with the experimentally observed NK1-bound position (PBD 7P02), showing reorientation of the α5 helix within the narrower NK1 intracellular pocket. **F) In NK1 Gs adopts the Gq pose**. Superposition of NK1-bound Gαs (PBD 7P02) and Gαq (PBD 7P00), showing similar α5-helix docking geometries. Only receptor regions and Gα α5 helices relevant to the comparison are shown. **G) Comparison of G protein bound Gs-activating-dissociating vs Gs-activating-non-dissociating receptor structures**. *(Left)* Structures of candidate Gs-activating-non-dissociating (9) and Gs-activating-dissociating (11) GPCRs G protein complexes were aligned and compared. *(Right)* Representative structures presented next to results. Points represent individual receptor complexes. ***TM6 radial distance***. TM6 radial distance was measured in the membrane plane from the cytoplasmic TM6-tip Cα atom to the membrane-normal axis passing through the centroid of the receptor-core Cα atoms. Welch-corrected t(16.8)=6.4,***p<0.001. ***TM5 membrane extension***. Cytoplasmic extension of TM5 quantified as the number of contiguous, helical residues beyond the annotated cytoplasmic TM5 boundary. Welch-corrected t(16.5)=3.5,**p<0.01. ***Gα azimuth***. Receptor-relative azimuth of the Gα α5 helix was calculated from the membrane-plane projection of the directed, N-to-C α5 helical axis after receptor-only alignment into a common coordinate frame. Degrees relative to the β2AR TM3 centroid. Welch-corrected t(9.7)=7.2,***p<0.001. ***Gs αN direction***. Orientation of the αN helix was calculated from the membrane-plane projection of the fitted N-to-C axis of the homologous αN core (G.HN.43–53) after receptor-only alignment into a common coordinate frame. Degrees relative to the β2AR TM3 centroid. Arrows highlight differences in helix orientation, not the direction of the calculated vector. Welch-corrected t(15.7)=6.7,***p<0.001. **H) In GPCR-G protein complex structures, Gs positioning is distinct from other G proteins**. Receptor-aligned Gα α5-helix azimuths in 709 structures covering 119 distinct human class A GPCR complexes. Gs-bound complexes of primary-Gs receptors and complexes of receptors with no documented Gs coupling bound to Gq-family, Go, Gi-like, or G13 proteins (Left) Points represents individual complex structures. One-way ANOVA F(5, 1225) = 149.1,***p<0.001, followed by Tukey’s multiple comparisons. ***Gs vs each other G protein. (Right) Arrows illustrate receptor-balanced mean α5 azimuths. **I) In GPCR-G protein complex structures, Gαs αN region-βγ contacts are unusually favorable**. Calculated interaction energies of the G αN region with Gβγ in 531 GPCR-G protein complex structures of 104 unique Class A receptors. Energies were evaluated between the 31-residue Gα region homologous to Gαs residues 16–46 and the observed Gβγ core in each structure. Points represent individual complex structures. More negative values indicate more favorable interactions. One-way ANOVAF (4, 470) = 165.6, ***p<0.001, followed by Tukey’s multiple comparisons. ***Gs vs Gq, Gi, Go. *Gs vs G13. **J) In the active heterotrimer model structures, GαS αN region-βγ contacts are unusually favorable**. Gα N-terminal sequence compatibility with Gβ1γ2 in the AF3 Gs active heterotrimer. Homology models of Gα N-terminal fragments were generated by threading each sequence onto a shared Gs-derived backbone, followed by side-chain packing and restrained energy minimization in the presence of Gβ1γ2. Points show generalized Born/surface area interaction-energy scores for ten computational preparations. N = 10 preparations. One-way ANOVA F (11, 108) = 57.4,***p<0.001, followed by Tukey’s multiple comparisons. ***Gs vs each other G protein. **K) Specific Gαs residues in αN region contribute to elevated stability**. Representative Gαs-β and Gαi1-β structures. Black and white arrows highlight G protein residues at αN-β1 junction.1 (Gαs Y vs. Gαi1 A) and at GαN.36 (Gαs Q vs Gαi1 A), respectively. Gαs residues increase buried surface area, improve packing, and increase van der Waals contacts. For curve parameters and details of statistical comparisons see **Supplementary Table 6**. For lists of structures included in the analysis, see **Supplementary Tables 8 and 9**. For supporting data, see **Supplementary Figure 7**.

### Gs dissociation requires a unique position at the GPCR that Gq receptors cannot accommodate

We turned to available structural data to determine what these determinants are, examining how Gs differentially interacts with Gs-activating-dissociating vs Gs-activating-non-dissociating GPCRs. Structures of Gs at dissociating receptors have been solved for dozens of GPCRs, including the β2AR^44^. Cyro-EM structures of Gs and Gq at the Gs-activating-non-dissociating NK1 have recently been reported^45^. In the β2AR and NK1 structures, Gαs adopts different positions. Upon activation, the cytosolic end of β2AR’s transmembrane helix 6 (TM6) undergoes a large outward movement opening a cavity for the Gs C-terminus^44^ (**Fig 6C**). This pocket is absent in NK1 which undergoes a relatively smaller TM6 movement. Docking Gs observed in the β2AR position in NK1 confirms a steric clash with NK1’s less displaced TM6 (**Fig 6D**). The solved NK1 Gαs structure indicates that Gs responds to NK1’s narrower pocket by adopting a new, rotated position (**Fig 6E**): a position nearly identical to that adopted by Gq (**Fig 6F**). This is consistent with a growing body of evidence suggesting that the intracellular architecture of the GPCR constrains G protein docking geometry^46-48^.

To determine whether observations with β2AR and NK1 generalize, we superposed the G protein-bound structures of 10 candidate Gs-activating-non-dissociating receptors (all that were available) with the structures of 11 reference Gs-dissociating receptors (**Fig 6G**)^44,45,49-64^. Group-wise differences in receptor structure may drive group-wise differences in G protein position. Gs-dissociating receptors exhibited a 6.6 ± 1.0 Å greater TM6 radial distances and 6 ± 2 residue longer TM5 cytosolic extension. In Gs-dissociating receptors the G protein C-terminal α5 helix oriented into the opened larger TM6 pocket 29.8 ± 4.1°, a change propagated to the whole G protein, reorienting the αN helix direction by 22.7 ± 3.4°. These data suggest G proteins adopt different positions in Gs-dissociating vs non-dissociating receptors.

Extension of this analysis to more than 709 GPCR-G protein structures from 118 Class A receptors demonstrate that the pose Gs required for dissociation is distinct from other G proteins (**Fig 6H**). In Gs-dissociating receptors, the Gαs α5 orients 28.0 ± 1.1° from its position in dissociating receptors of Gq, Gi, Go, or G13, which position α5 comparably. This change is propagated to the Gαs αN which deviates ≥10° from all other G protein αN orientations (**Fig S8C**). These data suggest the position at the receptor Gs requires to dissociate Gα–Gβγ is distinct from other G proteins.

### The Gs αN-βγ interaction is uniquely favorable

To explore why this unique position may be necessary, we examined other G protein regions unique to Gs. We took a particular interest to the Gαs–Gβγ contacts in the αN region that co-folding models predict remain in the active Gs heterotrimer. In 475 sufficiently complete GPCR-G protein complex structures of 91 unique Class A receptors, we calculated interaction energies between this αN region and the observed Gβγ core (**Fig 6I**). Local interaction energy was lower for Gs relative to all other G proteins (i.e., Gq/11, Gi, Go, 13), suggesting a more favorable regional Gαs-Gβγ interaction that would require more energy to dissociate. This result was robust to changing solute dielectric (**Fig S8D**) and driven by improved packing and van der Waals interactions (**Fig S8E**), with the greatest contribution coming from Gs residues at the αN.36 and αN-β1 junction.1 that increase buried surface area (**S8F**).

Experimental data is limited by a relatively narrow breath of G protein complex structures with distinct G protein subtypes and their native N-terminal regions. We extended this analysis to 12 subtypes using homology modeling of the AF3 active heterotrimer (**Fig 6J**). In the predicted active pose, the Gα-Gβγ interaction was uniquely favorably for Gs relative to all over Gα proteins. This was robust to changing dielectric (**Fig S8G**) and driven by increased van der Waals interactions (**Fig S8H**), including from the previously identified Gs-favored residues at GαN.36 and αN-β1 junction.1 (**Fig 6K, Fig S8I**).

Consistent with distinct Gs activation mechanism in Gs-dissociating and Gs-non-dissociating receptors, mutating the Gs R258 residue required for intact β2AR-mediated activation, impaired β2AR- but not NTSR1-mediated activation (**Fig S8J**). Together, these data suggest that Gs dissociation requires a distinct orientation uniquely compatible with Gs-primary receptors. When Gαs engages Gq-preferring receptors, it adopts a conformation like that of other Gα proteins. In this configuration, the receptor-induced change may be insufficient to overcome a more favorable Gαs αN-Gβγ interaction.

### Endogenous NTSR1 activates Gs to elevate cAMP in neurons

Beyond reconstituted systems, we sought to understand whether endogenous NTSR1 can signal through endogenous Gs in neurons where cAMP regulates neuronal excitability and neurotransmitter release. We turned to mouse models where we have genetic tools to monitor cAMP generation in real-time and dissect the contribution of NTSR1 and Gs. As for human NTSR1, we detected cAMP generation following stimulation of mouse NTSR1 using both NT or synthetic peptide agonist PD149163 in HEK293 cells (**Fig 7A-B**). In mice, NTSR1 is expressed in neurons of the medial prefrontal cortex (mPFC), where Gαs and AC2 are the predominant Gα and AC isoforms (**Fig 7C**). We detected NTSR1, Gαs, and AC2 mRNA co-expression in mPFC cells and lost NTSR1 probe staining in a global NTSR1^−^/^−^ mouse (**Fig 7D**). To test whether endogenous NTSR1 can engage endogenous Gs to generate cAMP in cortical neurons, we prepared primary cortical cultures from C57Bl/6J and NTSR1^−^/^−^ mice. We isolated cortical neurons from neonatal mouse pups (P0–P4), cultured them for 14-21days in vitro, and infected them with a virus encoding the GloSensor cAMP biosensor (**Fig 7E**). NTSR1 stimulation with either PD149163 or NT produced robust, dose-dependent cAMP responses (**Fig 7F-G**).

**Figure 7.**
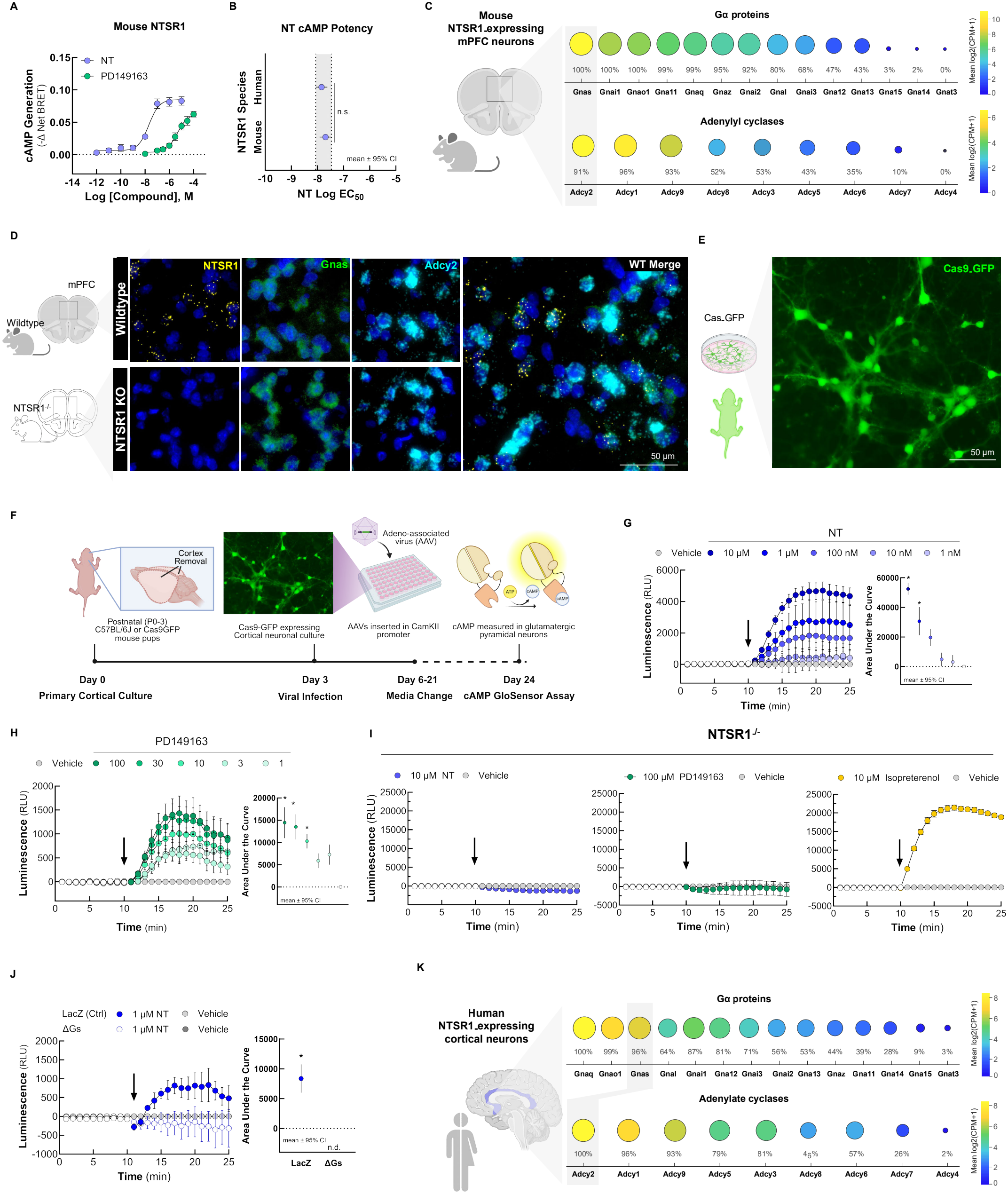
Endogenous NTSR1 drives Gs-dependent cAMP signaling in cortical neurons. A) Mouse NTSR1 cAMP Generation. In cells transiently expressing mouse NTSR1, ligand-induced cAMP was measured by EPAC BRET (N=3). **B) Comparison of NT potency (log EC**_**50**_**) at mouse and human NTSR1**. No statistically significant difference was detected (p > 0.05). **C-D) Ntsr1-positive cortical neurons express Gαs and Group II adenylyl cyclases in mice**. Expression of 14 non-retinal Gα genes and nine transmembrane adenylyl cyclases in Ntsr1-positive cells from adult mouse prelimbic/infralimbic cortex, using Allen SMART-seq data (230 of 1,456 cells; three donors). Genes are ordered by descending mean counts per million (CPM). Dot size and printed percentages indicate the fraction of cells with detectable expression; color indicates mean log_2_(CPM + 1) across all Ntsr1-positive cells (C). Representative RNA in situ hybridization images of NTSR1, GNAS, and ADCY2 in wild-type and NTSR1^−^/^−^ mouse medial prefrontal cortex. Nuclei are blue; the merged image shows wild-type tissue. Scale bar, 50 µm (D). **E) Representative image of Cas9-GFP-expressing primary cortical neurons**. Scale bar, 50 µm. **F) Experimental workflow for primary cortical neuron culture, viral transduction, and GloSensor cAMP measurements in glutamatergic pyramidal neurons. G–H) NTSR1 cAMP generation in cortical neurons**. Concentration-dependent cAMP responses to NT (G) and PD149163 (H) in primary cortical neurons, measured by GloSensor. Companion plots summarize the area under the curve (AUC). (Left) Time course mean ± s.e.m. time course, (right) AUC mean ± 95% CI. **I) NTSR1 cAMP generation is receptor dependent**. GloSensor responses to NT (10 µM), PD149163 (100 µM), and isoproterenol (10 µM) in Ntsr1^−^/^−^ cortical neurons. **J) NTSR1 cAMP generation is Gαs dependent**. NT-induced cAMP responses and corresponding AUC in Cas9-expressing cortical neurons transduced with Gnas-targeting guides or LacZ control guides. (Left) time course mean ± s.e.m. time course, (right) AUC mean ± 95% CI. **K) Ntsr1-positive cortical neurons express Gαs and Group II adenylyl cyclases in humans**. Gα and transmembrane adenylyl cyclase expression in NTSR1-positive glutamatergic nuclei from human anterior cingulate cortex, using Allen 10x single-nucleus RNA-seq data accessed through CELLxGENE Census (14,420 of 76,421 glutamatergic nuclei; five neurotypical donors). For curve parameters and details of statistical comparisons see **Supplementary Table 7**. For supporting data, see **Supplementary Figure 10**

These responses were absent in neurons from NTSR1^−^/^−^ mice, which still responded to the β2AR agonist isoproterenol (**Fig 7I**). Ablation of Gαs from these neurons showed no response following NTSR1 stimulation (**Fig 7J**). These data show that NTSR1 generates cAMP in primary cortical neurons via Gαs activation, suggesting that this signaling could contribute to NTSR1-mediated neuronal signaling and behavior^22,24,25,27,65^). Critically, the prerequisites of intact Gs heterotrimer signaling dominate the human cortex, where AC2 and Gαs are among the highest expressed isoform transcripts, including in NTSR1-expressing neurons (**Fig 7K**).

## DISCUSSION

We monitored GPCR-Gs coupling, subunit dissociation, subunit effector engagement, and cAMP generation in real-time. Combining biochemical assessments with engineered fusions, generative diffusion co-folding models, and systematic analysis of a large collection of experimentally determined GPCR:G protein complexes, we find that Gq-preferring class A GPCRs elevate cAMP through an intact Gαsβγ heterotrimer and provide a mechanism. This observation decouples G protein activation from Gs subunit dissociation in living mammalian cells and native neurons. Earlier evidence for dissociation-independent G protein signaling came from isolated membranes^7,8^, an engineered yeast fusion^9^, and live-cell FRET and BRET studies of Gi/o heterotrimers showing that apparent subunit rearrangement versus physical dissociation depends strongly on Gα subtype and probe placement^12 11^. Extending this principle to native Gs signaling resolves a major, one-directional discrepancy across GPCR coupling atlases. Dissociation-based platforms such as masGRK3ct and TRUPATH systematically under-report Gs coupling by Gq-preferring receptors relative to non-dissociation assays. Confocal imaging showing that NTSR1-activated Gαs remains anchored at the plasma membrane explains why effector membrane translocation assays (EMTA/ebBRET), which monitor Gs activation via Gαs departure from the plasma membrane^14^, align closely with subunit-dissociation screens. Without dissociation-triggered depalmitoylation and membrane release Gs will remain at the plasma membrane ^38^, making this platform blind to Gs intact-heterotrimer signaling.

Rather than indirect Gq crosstalk, NTSR1-driven cAMP production operates directly through Gs, stimulating Gs association with a more restricted subset of the adenylyl cyclases than accessible to dissociated Gαs. While Gq-coupled receptors can elevate cAMP via Ca^2+^/calmodulin-stimulated cyclases^66^, NTSR1-driven cAMP is suppressed by Gq overexpression, likely via G protein receptor competition, and requires GTP-bound Gαs and its canonical cyclase-binding interface. NTSR1 signals through the Gβγ-responsive Group II cyclases (AC2, AC4, and AC7) and retains Gαs at the plasma membrane, whereas β2AR mobilizes Gαs off the membrane and stimulates a broader cyclase repertoire. In cells lacking Gαs, covalently tethered Gαs–Gβ heterotrimers rescued NTSR1- but not β2AR-mediated cAMP. This asymmetry may reflect plasma-membrane microdomain segregation rather than failed activation. β2AR and AC5/AC6 co-localize in lipid rafts and caveolae, whereas Group II cyclases partition into non-raft domains^19,67^. As such, β2AR-activated tethered Gαs–Gβ1 may neither engage raft-resident AC5/AC6 nor dissociate to reach non-raft Group II cyclases. Conversely, NTSR1 which does not display the same membrane partitioning, has access to Group II cyclases.

Convergent AlphaFold 3 and Boltz-2 models, supported by interface mutagenesis, indicate that GTP-dependent reconfiguration disrupts the Switch II interface to expose the canonical Gαs–AC2 site without steric clash while retaining 11 of 39 αN-region contacts as Gβγ rotates across multiple orientations. This geometry provides a structural realization of the theoretical “clamshell” model, grounded in the bipartite Switch versus αN heterotrimer interfaces^12,68^ and genetically supported in yeast^69^. It fundamentally differs, however, from rearrangements inferred in classic Gi/o studies that mapped subunit rearrangement primarily to the Gαi-specific αB/αC helical-domain region^10^.

Our models depict a post-GTP, effector-engaged Gαs heterotrimer anchored through αN. Because GRK2/3ct engages Gβγ surfaces overlapping both the Switch and αN interfaces of Gα^70^, αN retention cleanly reconciles how intact Gαsβγ exposes Switch II to activate AC2 while remaining sterically inaccessible to masGRK3ct. Although BRET can, in principle, detect non-dissociative rearrangements, this depends on probe placement and dipole orientation^71^. Dissociation-oriented sensors such as TRUPATH (Rluc8 in the Gαs helical domain, GFP2 at the Gγ N terminus) can miss tethered Gβγ rotation if probes undergo minimal net displacement or sample opposing orientations whose ΔBRET signals average out across the ensemble. Detecting the activated heterotrimer rearrangement by BRET or FRET will require repositioning probes along the rotational trajectory.

On the receptor side, C-terminal swaps uncouple G protein selectivity from dissociation, and analysis of over 700 class A GPCR–G protein structures indicates that Gs dissociation requires wide outward TM6 displacement accommodating a ∼20° Gαs α5 orientation change to overcome a uniquely favorable Gαs αN–Gβγ interface relative to Gi, Go, Gq/11, and G13. This energetic asymmetry aligns with observations that active GoA dissociates more readily than Gs^72^ and that unmodified Gi/o heterotrimers extensively dissociate unless stabilized by helical-domain tag insertion^11^. Whether retained Gβγ catalytically co-stimulates group II ACs or acts solely as a membrane-anchoring scaffold remains an open question.

Based on signaling profile similarity to NTSR1, we identified 10 candidate intact-heterotrimer Gs activators, and all four receptors in our validation panel, NK1R, B2R, CCK2R, and H1R, recapitulated the Group II cyclase–mediated, tether-competent signature. Because our criteria captured only the most promiscuous profiled receptors, additional GPCRs beyond these 10 candidates almost certainly use this mechanism. Importantly, however, the pathway is not universal across Gq receptors: the canonical, less promiscuous Gq receptor 5-HT2A failed to elicit Gs-dependent cAMP or respond to AC2 or tethered Gαs–Gβ1.

Among our validated and candidate receptors, intact-heterotrimer signaling reconciles prior biochemical and physiological findings with dissociation-based coupling screens. NK1R stimulates cAMP^73^ and has been solved in complex with Gs by cryo-EM^45^ yet scored Gs-negative in dissociation screens. Likewise, B2R activates Gs to elevate cAMP and counter-regulate PKC in epithelial cells^74^, OX1R stimulates adenylyl cyclase via Gs alongside PLC in biochemical assays^75^, and H1R drives Gs- and Gβγ-dependent cAMP responses^76^. Although CCK2R is canonically classified as Gs-null relative to CCK1R^77^, gastrin-stimulated cAMP accumulation occurs in specific cellular contexts^78^, consistent with local Group II AC dependence.

Grounding this biology in native tissue, genetic ablation in mouse medial prefrontal cortex, where endogenous NTSR1, Gαs, and AC2 co-express, confirms that endogenous NTSR1 elevates neuronal cAMP via endogenous Gαs, providing a basis for PKA-dependent synaptic modulation^16^ alongside canonical Gq signaling. Although interpreting genetic Gαs loss can be complicated by feed-forward Gs/cAMP regulation of adenylyl cyclase expression^79 80^, the continued, albeit reduced, detection of β2AR-stimulated cAMP indicates that functional adenylyl cyclase expression is not wholly lost.

Persistent plasma-membrane retention of intact Gαsβγ has potential consequences for spatial cAMP signaling and cellular specificity. Because intact Gs signals without leaving the cell surface or requiring internalization, it is poised to generate cAMP selectively within plasma membrane microdomains, a compartment associated with rapid, localized PKA phosphorylation of membrane-proximal effectors such as ion channels, transporters, and synaptic machinery ^81^. In contrast, endosomal cAMP preferentially drives nuclear PKA entry and CREB-dependent transcription^82^. Evolutionarily, intact-heterotrimer signaling may have emerged to impose specificity on a ubiquitous second messenger shared by hundreds of GPCRs, allowing Gq-preferring receptors to layer localized, rapidly reversible cAMP modulation onto Gq outputs only where Group II cyclases are co-expressed, without free Gβγ release or transcriptional spillover. In intact cells, G protein engagement depends not only on intrinsic affinity but also on mass action within local signaling microdomains that can diverge from whole-cell expression profiles. Intact-heterotrimer Gs signaling adds an additional regulation point requiring co-localized access to the receptor, Gs, and Group II cyclases.

There is much to learn about this signaling mode, including what structural or sequence features distinguish promiscuous Gq-preferring receptors capable of intact-heterotrimer Gs activation from less promiscuous Gq receptors such as 5-HT2A. Yet unresolved are its kinetics, local microdomain, whether Gβγ plays a catalytic or purely anchoring role at AC2, and how it shapes circuit activity and behavior. Our structural observations rely on static complexes, computed interaction energies, and co-folding models. Our mechanistic understanding would be furthered by cryo-EM structures of the full-length AC–Gαsβγ assembly and by additional structures of Gs bound to Gs-activating-non-dissociating GPCRs.

Because profiling campaigns built on subunit-dissociation or Gαs membrane-translocation sensors systematically miss intact-heterotrimer Gs coupling, existing and emerging therapeutics targeting promiscuous GPCRs should be evaluated with second-messenger assays in Group II AC–competent contexts or paired with non-dissociation sensors or C-terminal chimeras (e.g., Gq^Gs C-term^ chimeric TRUPATH sensor) to determine whether they share the active heterotrimer mechanism. Because Group II AC expression varies across tissues, an unmeasured Gs/cAMP signal may contribute to unexpected on-target efficacy or adverse effects in vivo. Fundamentally, these findings identify an exception to the rule that G protein activation requires subunit dissociation and establish intact-heterotrimer signaling as a conserved, receptor-specified mode of Gs activation that reshapes how we map, interpret, and pharmacologically target GPCR signaling.

## MATERIAL AND METHODS

### Cell lines

HEK293T/17 (CRL-11268, RRID: CVCL_1926) cells were obtained from the American Type Culture Collection (ATCC). G-protein-deficient HEK293 cells ΔGq/11/s/olf/12/13 (clone 38)^83^, Δ*GNAQ/11*^84^, ΔGs/olf^85^ and their respective parental HEK293 cell lines as well as ΔGs/olf cells stably expressing Gαs-GFP (GNAS-EGFP)^39^ have been previously described. All cells were cultured in Dulbecco’s Modified Eagle Medium (DMEM) with 10% fetal bovine serum (FBS) (Invitrogen, CX30346) and 1× antibiotic antimycotic solution (100 units ml^−1^ penicillin, 100 µg ml^−1^ streptomycin and 250 ng ml^−1^ amphotericin B; Thermo Fisher Scientific, 15240062). Cells were grown exponentially in an incubator at 37 °C under 5% CO_2_ and subcultured at ratios of 1:2–1:10 every two to four days using 0.05% trypsin-EDTA (Thermo Fisher Scientific, 25300120).

### Chemicals

Coelenterazine *h* (CAYM-16894), coelenterazine 400a (CAY-25738) and IBMX (CAYM-13347) were obtained from Cayman Chemical. Furimazine was from Ambeed (A576445). Luciferin was from Sigma (L6882). For receptor signaling assessments, Neurotensin (Sigma, N6383) and PD149163 (Sigma, PZ0175) were maintained as 2 mM stock in 80% glycerol. Isoproterenol (Sigma, I6504) and Dopamine (Sigma, H8502) were made fresh for each experiment and resuspended in 0.03% ascorbic acid (Sigma, AX1775) in Hanks’ Balanced Salt Solution (HBSS) (ThermoFischer, 14025134). Substance P (Abcam, AB120179) was maintained as 2mM in 0.1% Acetic Acid. Bradykinin (Tocris, 3004) was maintained in 10mM stock in DMSO. Forskolin (Sigma, F3917) was maintained in a 50mM stock in DMSO. Serotonin (Tocris, 3547) was maintained in 10mM stock in sterile filtered water. Neurobasal-A medium, Dulbecco’s Modified Eagle Medium (DMEM), Glutamax, Fetal Bovine Serum (FBS), Hanks’ Balanced Salt Solution (HBSS), B27, Antibiotic/Antimycotic, and 0.05% Trypsin-EDTA were purchased from Gibco (Waltham, MA).

### Recombinant DNA plasmids

The 3×HA-NTSR1 plasmid consists of N-terminal 3×HA-tagged WT human NTSR1 cloned into the pcDNA3.1(+) vector (Invitrogen, Thermo Fisher Scientific) at KpnI (5′) and XbaI (3′), as described^27^. TRUPATH was a gift from B. Roth (Addgene kit 1000000163). The pcDNA3.1Zeo(−) vector was acquired from Invitrogen. The mVenus-β-arrestin 1 (human) and mVenus-β-arrestin 2 (human) plasmids consist of human β-arrestin 1 (cDNA Bank, ARRB100002) or human β-arrestin 2 (cDNA Bank, ARRB200001) cloned in frame, through restriction cloning (HindIII/SacI), into a pcDNA3.1 plasmid that contained the mVenus sequence in the N-terminal position. The G_q_–Rluc8 single-point mutants (corresponding G_q_ residues: V359Y, N357G, Y356C and L351N) were obtained by single-nucleotide mutagenesis using the QuikChange II XL kit (Agilent Technologies), following the manufacturer’s specifications. The mVenus-tagged mini-G_o_ was generated by G-block synthesis of the reported mini-G_o_ sequence^32^and in-frame restriction cloning into the same backbone as the rest of the mini-G constructs. (PmlI/XhoI). Human adenylyl cyclase sequences (Adcy1-9) were synthetized as geneblocks and cloned with a 3xHA tag in the N-terminus into a pCMV backbone. To obtain the mVenus-AC tagged versions HiFi Assembly (New England Biolabs) was used following manufacturer recommendations. Cloning of the tether GsL-Gbeta contructs with different size linkers (8aa, 25aa) was performed using the Q5 Site-Directed Mutagenesis Kit (New England Biolabs) with primers containing different size linkers following manufacturer recommendations. The GsLG226A, GsLR280H, AC2 (N906K, E922K, F992R) mutants, as well as the TRUPATH Gq-Gs C-terminus chimeric G-protein were obtained using the Q5 Site-Directed Mutagenesis Kit following manufacturer recommendations. Cloning of mVenus-β-arrestins, G protein sensors, AC1-9, Venus-ACs, AC single nucleotide mutants, GsL-Beta1 tether constructs, GsL single nucleotide mutants and Gq/Gs C terminal swaps were performed by the University of Minnesota Viral Vector and Cloning Core and validated through Sanger sequencing.

### TRUPATH assay of G protein activation

In the BRET2-based TRUPATH platform^6^, G protein activation results in a decrease in BRET between an Rluc8-tagged Gα and a GFP2-tagged Gγ protein. For visualization purposes, we plotted transformed (−Δ net BRET) data, such that G protein activation produces upward sloping curves. Curve height is a function of both the number of Gα–Gβγ complexes dissociating and the relative proximity of the Rluc8 and GFP2 tags. Because tag location differs among the Gα proteins and distinct γ subfamily members are used for each Gα protein, maximal changes in BRET are expected to differ among the Gα sensors. We retain the original BRET values on these curves to preserve information on sensor dynamic range. On day 1, HEK293T cells were plated in 6-well plates (750,000 per well) in DMEM containing 10% FBS and 1% 1× antibiotic antimycotic solution. On day 2, cells were transiently transfected with NTSR1 (200 ng per well), Gβ1 or Gβ3 (100 ng per well, or 500 ng for β2AR experiments), GFP2-tagged Gγ9, Gγ8, Gγ13 or Gγ1 (100 ng per well, or 500 ng for β2AR experiments) and the Gα of interest using a standard calcium phosphate transfection protocol, and the pairings of Gα, Gβ and Gγ subunits as described previously^6^. For chimera G proteins, the preferred βγ combination for the G protein base was maintained. This produces a receptor:Gα:Gβ:Gγ ratio of 2:1:1:1. On day 3, cells were plated (25,000 cells per well) onto poly-d-lysine (PDK)-coated (100 ng ml^−1^), clear-bottom, white-walled 96-well plates in Opti-MEM containing 2% FBS and 1% 1× antibiotic antimycotic solution. On day 4, cells were incubated in 80 µl per well Hanks’ balanced salt solution (HBSS) containing calcium and magnesium and 20 mM HEPES for five to six hours before treatment. The 10× ligands were freshly prepared in HBSS from concentrated stocks. For studies with Dopamine, 10x solutions were prepared in HBSS containing 0.03% ascorbic acid. A white vinyl sticker was placed on the bottom of the plate. Plates were allowed to cool to room temperature for 10 min until they reached approximately 25 °C. 10 µl of 10× ligand treatments were added 10 min before reading. 10 µl per well of a 10× concentration of coelenterazine 400a (final concentration around 7.5 µM, Cayman Chemical) was added 5 min before reading. After treatment with coelenterazine 400a, plates were protected from light. Plates were read with a Tecan SparkCyto Microplate reader at room temperature (25 °C) in ambient air every 5 min for 20 min. BRET2 ratios were computed as the ratio of GFP2 emission to Rluc8 emission. The Δ net BRET ratio was calculated by subtracting the stimulated GFP2/Rluc8 ratios from control GFP2/Rluc8 ratios for each read. The minimum Δ net BRET ratio over time was averaged within treatments and combined between experiments. Data are presented as negative mean Δ net BRET ratio ± s.e.m. from at least three independent experiments.

### Gβγ-masGRKct assay of G protein activation

G protein activation was measured using the masGRK3ct BRET biosensor, as described^86^. The membrane-associated C-terminal fragment of GRK3 is fused to NanoLuc and coexpressed with Gβ and Gγ fused to complementary fragments of Venus. Following receptor activation, Gβγ becomes available to bind masGRK3ct, bringing NanoLuc and reconstituted Venus into proximity and increasing BRET. On day 1, HEK293T cells were plated in 6-well plates (750,000 per well) in growth medium. On day 2, cells were transiently transfected with masGRKct-NLuc (200 ng per well), the receptor of interest ( 200ng of NTSR1, 400 ng of D1R, BK2R and β2AR, 1200 ng of NK1 per well), Venus-1-155 Gγ2 and Venus-156-239 Gβ1 (200 ng per well), PTX-S1 (200 ng per well) and Gα protein (200 ng per well) using a standard calcium phosphate transfection protocol. On day 3, cells were plated onto PDK-coated (100 ng ml^−1^), clear-bottom, white-walled 96-well plates (40,000 cells per well) in Opti-MEM containing 2% FBS and 1× antibiotic antimycotic solution. On day 4, cells were incubated in 80 µl per well HBSS containing calcium and magnesium and 20 mM HEPES for four to five hours before treatment. Plates were allowed to cool down to room temperature (25° C) for 10 minutes before treatment. The 10× ligands were freshly prepared in HBSS from concentrated stocks. Cells were treated with 10 µl of drug 10 minutes before reading. Ten microliters per well of a 10× concentration of coelenterazine *h* (final concentration 4.7 µM; Cayman Chemical) was added 5 min before reading. Plates were kept at room temperature during treatment. A white vinyl sticker was placed on the bottom of each plate. Plates were read with a CLARIOstar Plus microplate reader (BMG Labtech) set at 25 °C at 10, 15, 20, 25, 30 and 35 min after treatment. BRET1 ratios were computed as the ratio of Venus emission to NLuc emission. The Δ net BRET ratio was calculated by subtracting the stimulated Venus/NLuc ratios from control Venus/NLuc ratios for each read. The maximum Δ net BRET ratio over time was averaged within treatments and combined between experiments. Data are presented as mean Δ net BRET ratio ± s.e.m. from at least three independent experiments.

### Split luciferase NanoBiT assay of G protein activation

In the split luciferase NanoBiT platform, G protein activation results in a decrease in luminescence between split nano luciferase Small Bit (SmBiT) and Large Bit (LgBiT) tagged to the G protein heterotimer. Gα was tagged with LgBiT and a Gγ1 was tagged with SmBiT protein in the same positions as in TURPATH sensor^6,13^. For visualization purposes, we plotted transformed (−Δ luminescence) data, such that G protein activation produces upward sloping curves. Curve height is a function of both the number of Gα–Gβγ complexes dissociating and the relative proximity of the SmBiT and LgBiT tags. On day 1, HEK293T cells were plated in 6-well plates (750,000 per well) in DMEM containing 10% FBS and 1% 1× antibiotic antimycotic solution. On day 2, cells were transiently transfected with GCPR (200 ng per well of NTSR1 or 400 ng per well of D1R), Gβ1 (100 ng per well) SmBit-tagged Gγ1 (100 ng per well) and the LgBiT tagged GαsL or Gαq (100 ng per well) using a standard calcium phosphate transfection protocol. On day 3, cells were plated (25,000 cells per well) onto poly-d-lysine (PDK)-coated (100 ng ml^−1^), clear-bottom, white-walled 96-well plates in Opti-MEM containing 2% FBS and 1% 1× antibiotic antimycotic solution. On day 4, cells were incubated in 80 µl per well Hanks’ balanced salt solution (HBSS) containing calcium and magnesium and 20 mM HEPES for five to six hours before treatment. The 10× ligands were freshly prepared in HBSS from concentrated stocks. For studies with Dopamine, 10x solutions were prepared in HBSS containing 0.03% ascorbic acid. A white vinyl sticker was placed on the bottom of the plate. Plates were allowed to cool to room temperature for 10 min until they reached approximately 25 °C. Ten microliters of 10× ligand treatments were added 10 min before reading. Ten microliters per well of a 10× concentration of fumirizine (final concentration around 10 µM, Ambeed) was added 5 min before reading. After treatment, plates were protected from light Plates were read with a CLARIOstar Plus microplate reader (BMG Labtech) at room temperature (25 °C) in ambient air every 5 min for 30 min. The Δ luminescence ratio calculated by subtracting the stimulated values from control values for each read. The minimum Δ luminescence over time was averaged within treatments and combined between experiments. Data are presented as negative mean Δ net BRET ratio ± s.e.m. from at least three independent experiments.

### TGFα shedding assay of G protein activation

TGFα shedding assays of G protein activation were performed as described^27^. On day 1, G-protein-deficient HEK293 cells were plated in 6-well plates (750,000 per well) in growth medium. On day 2, expression vectors were transiently transfected in HEK293 cells using Lipofectamine 2000 (Invitrogen; 8 µl per well in a six-well plate). Expression vectors included 1.875 µg AP-TGFα, 750 ng HA-tagged NTSR1 and 375 ng of Gα protein. On day 3, transfected cells were detached with a brief rinse (1 ml, around 30 s) of phosphate-buffered saline (PBS) followed by 0.5 ml per well of 0.05% trypsin-EDTA (Gibco). The cell suspension was pelleted by centrifugation (200*g*, 5 min), followed by a resuspension in 3 ml HBSS containing 5 mM HEPES (pH 7.4) and a 10-min incubation at room temperature. Cells were again centrifuged (200*g*, 5 min) and resuspended in 4 ml HBSS containing 5 mM HEPES (pH 7.4). The resuspended cells were plated in 80 µl per well in a 96-well plate and placed in an incubator at 37 °C with 5% CO_2_. After a 30-min incubation, cells were treated with 10 µl vehicle, 10× final concentrations of NT or DA, and incubated at 37 °C and incubated at 37 °C for one hour. For preparation of 10× stocks, NT was diluted directly from 2 mM 80% glycerol stocks into HBSS and DA was prepared as a fresh 20 mM stock in HBSS (0.03% ascorbic acid). Plates were centrifuged (190*g*, 2 min) and conditioned medium (80 µl) was transferred into a new 96-well plate. After a 20-min incubation at room temperature, 2 mM 4-MUP-containing solution was added (80 µl per well) to both the conditioned medium and the cell plate. Alkaline phosphatase activity was measured using a CLARIOstar Plus microplate reader set to 25 °C. Data were collected before and after a one-hour incubation at 37 °C. Excitation was set at 360 nm (±10 nm) and emission at 450 nm (±15 nm). TGFα shedding activity was calculated by dividing the amount of phosphatase activity present in the conditioned medium by the amount present on the cells plus the conditioned medium. All values were standardized to background shedding activity.

### Mini-G protein recruitment assay of G protein activation

Mini-G The recruitment of Venus-tagged mini-G proteins to Rluc8-tagged NTSR1 was assessed by BRET, as described (). On day 1, HEK293T cells were plated in 6-well plates (750,000 per well) in growth medium. On day 2, cells were transiently transfected with Rluc8-tagged NTSR1 (100 ng per well), a Venus-tagged mini-G protein and pcDNA3.1 (1.5 µg per well or 2.65 µg per well) using a standard calcium phosphate transfection protocol. Cells transfected with a Venus-tagged mini-G_q_ or mini-G_i1_ received 250 ng per well. Cells transfected with a Venus-tagged mini-G_s_ received 1.5 µg per well. On day 3, cells were plated onto PDK-coated (100 ng ml^−1^), clear-bottom, white-walled 96-well plates (40,000 cells per well) in Opti-MEM containing 2% FBS and 1× antibiotic antimycotic solution. On day 4, cells were incubated in 80 µl per well HBSS containing calcium and magnesium and 20 mM HEPES for three to four hours before treatment. Cells were pretreated with 10 µl of 10× ligand treatment 20 min before reading. Finally, cells were treated with 10 µl per well of a 10× concentration of coelenterazine *h* (final concentration 4.7 µM) 5 min before reading. Plates were read on a CLARIOstar Plus microplate reader set at 25 °C at 5, 10, 15 and 30 min after treatment. Mini-G protein recruitment was calculated by subtracting the stimulated Venus/Rluc8 ratios from control Venus/Rluc8 ratios for each read (Δ net BRET).

### cAMP measurement by BRET-based EPAC sensor

cAMP production was measured using an EPAC-based BRET biosensor in which EPAC is tagged with NanoLuc and mVenus–Venus. In the absence of cAMP, the tags remain in proximity and produce a BRET signal. cAMP binding induces a conformational change in EPAC that reduces BRET between NanoLuc and mVenus–Venus. For visualization purposes, we plotted transformed (−Δ net BRET) data, such that cAMP production produces upward-sloping curves. On day 1, HEK293T cells were plated in 6-well plates (750,000 per well) in growth medium. On day 2, cells were transiently transfected with EPAC Biosensor (100 ng per well) and the receptor of interest (200ng of NTSR1, 400 ng of D1R, BK2R and β2AR, 1200 ng of NK1 per well). Of note, for most measurements using Isoproterenol, no β2AR was expressed unless otherwise noted. For rescue experiments or where overexpression of mutants was required, those plasmids were usually overexpressed to 1000 ng per well unless otherwise noted in figure legend. Transfections were done using a standard calcium phosphate transfection protocol. On day 3, cells were plated onto PDK-coated (100 ng ml^−1^), clear-bottom, white-walled 96-well plates (40,000 cells per well) in Opti-MEM containing 2% FBS and 1× antibiotic antimycotic solution. On day 4, cells were incubated in 80 µl per well HBSS containing calcium and magnesium and 20 mM HEPES for four to five hours before treatment. If cells were to be treated with more than one ligand, the volume of HBSS was adjusted such that the final volume while reading was 100 µL. Plates were allowed to cool down to room temperature (25° C) for 10 minutes before treatment. The 10× ligands were freshly prepared in HBSS from concentrated stocks. Cells were treated with 10 µl of drug 25 minutes before reading. Ten microliters per well of a 10× concentration of coelenterazine *h* (final concentration 4.7 µM; Cayman Chemical) was added 5 min before reading. Plates were kept at room temperature during treatment. A white vinyl sticker was placed on the bottom of each plate. Plates were read with a CLARIOstar Plus microplate reader (BMG Labtech) set at 25 °C at 30, 35, 40, 45, 50 and 55 min after treatment. BRET1 ratios were computed as the ratio of Venus emission to NLuc emission. The Δ net BRET ratio was calculated by subtracting the stimulated Venus/NLuc ratios from control Venus/NLuc ratios for each read. The maximum Δ net BRET ratio over time was averaged within treatments and combined between experiments. Data are presented as mean Δ net BRET ratio ± s.e.m. from at least three independent experiments.

### Luciferase-based GloSensor™ cAMP assay

cAMP accumulation was measured using the pGloSensor-22F biosensor^87^. This biosensor consists of a genetically modified firefly luciferase containing a cAMP-binding domain; cAMP binding increases luciferase activity and, in the presence of D-luciferin, increases luminescence. On day 1, HEK293T cells were plated in 6-well plates (750,000 cells per well) in DMEM containing 10% FBS and 1% 1× antibiotic–antimycotic solution. On day 2, cells were transiently transfected with pGloSensor-22F cAMP biosensor (1000 ng per well), and 3xHA-NTSR1 (200 ng per well) or D1R (400 ng per well) using a standard calcium phosphate transfection protocol. On day 3, cells were plated (25,000 cells per well) onto PDK-coated (100 ng ml^−1^), clear-bottom, white-walled 96-well plates in Opti-MEM containing 2% FBS and 1% 1× antibiotic–antimycotic solution. On day 4, cells were incubated in 90 µl per well of HBSS containing calcium and magnesium, 20 mM HEPES, and 0.3 mg/ml D-luciferin for 20–30 min at 37 °C and protected from light. D-luciferin was freshly prepared from a 75 mg/ml stock in assay buffer and mixed gently without vortexing. Plates were then equilibrated at the reader temperature for 5–10 min before baseline acquisition. Baseline luminescence was measured every minute for 5 min using a CLARIOstar microplate reader. Agonists (NT or Dopamine) or vehicle controls were prepared at 10× final concentration in HBSS containing calcium and magnesium and 20 mM HEPES. Ten microliters per well of 10× treatment were added to achieve the indicated final concentrations in a final volume of 100 µl per well. Total luminescence was measured ∼every 2 minutes for 30 min following treatment. Responses were calculated by subtracting the mean vehicle luminescence from each subsequent measurement. Δ luminescence was calculated by subtracting stimulated values from vehicle. The maximum Δ luminescence value over the 30-min post-treatment interval was averaged within treatments and combined across independent experiments. Data are presented as mean Δ relative luminescence units ± s.e.m. from at least three independent experiments.

### Pairwise AC similarity analysis for descriptive heatmap

Full-length, reviewed human adenylyl cyclase protein sequences encoded by ADCY1–ADCY9 were retrieved from UniProtKB in October 2026 using gene-name, organism (Homo sapiens; taxonomy identifier 9606), and reviewed-entry filters. The sequences analyzed were obtained from UniProt. All 36 unique protein pairs were aligned independently using global pairwise alignment implemented in Biopython v1.85 (Bio.Align.PairwiseAligner), with the BLOSUM62 substitution matrix, a gap-opening score of −11, and a gap-extension score of −1. For each alignment, percent similarity was calculated as: Similarity (%) = 100 × number of nongap residue pairs with a BLOSUM62 score >0 / total number of alignment columns. Comparisons used the complete protein sequences.

### Adenylyl cyclase recruitment of Gα protein subunits

Recruitment of Rluc8-tagged Gα to mVenus-tagged AC was assessed in HEK293T cells using BRET1 assay. On day 1, HEK293T cells were plated in 6-well plates (750,000 per well) in growth medium. On day 2, cells were transiently transfected with Rluc8-tagged Gα (200 ng per well), untagged Gβ3 and Gγ9 (200 ng per well), Venus-tagged Adenylyl Cyclase 2 or Venus-tagged Adenylyl Cyclase 5 (600 ng per well), and 3xHA-NTSR1 (200 ng per well) using a standard calcium phosphate transfection protocol. On day 3, cells were plated onto PDK-coated (100 ng ml^−1^), clear-bottom, white-walled 96-well plates (30,000 cells per well) in Opti-MEM containing 2% FBS and 1× antibiotic antimycotic solution. On day 4, cells were incubated in 80 µl per well HBSS containing calcium and magnesium and 20 mM HEPES for four to five hours before treatment. Plates were allowed to cool down to room temperature (25° C) for 10 minutes before treatment. The 10× ligands were freshly prepared in HBSS from concentrated stocks. Cells were treated with 10 µl of drug 10 minutes before reading. Ten microliters per well of a 10× concentration of coelenterazine *h* (final concentration 4.7 µM; Cayman Chemical) was added 5 min before reading. Plates were kept at room temperature during treatment. A white vinyl sticker was placed on the bottom of each plate. Plates were read with a CLARIOstar Plus microplate reader (BMG Labtech) set at 25 °C at 10, 15, 20, 25, 30 and 35 min after treatment. BRET1 ratios were computed as the ratio of Venus emission to Rluc8 emission. The Δ net BRET ratio was calculated by subtracting the stimulated Venus/Rluc8 ratios from control Venus/Rluc8 ratios for each read. The maximum Δ net BRET ratio over time was averaged within treatments and combined between experiments. Data are presented as mean Δ net BRET ratio ± s.e.m. from at least three independent experiments.

#### Tethered construct integrity assessed by Western blot analysis

Gαs expression was detected by Western blot. On day 1, ΔGs/olf cells were plated at 750,000 cells per well onto 6-well plates. On day 2, cells were transiently transfected with GαsL, GαsL-β1, or empty vector pcDNA (1000ng per well). Cells were allowed to grow for 48 hours. On day 4, cells were transfected with lysed on ice in 2× sample buffer. Whole-cell lysates were sonicated and then analysed for expression of Gs/olf, and GAPDH was used a loading control. Cell protein samples (10 μl) were resolved on 10% SDS–polyacrylamide gels (NuPAGE, Bis-Tris; Thermo Fisher Scientific) and transferred to nitrocellulose membranes (0.45 μm pore size; Thermo Fisher Scientific). The membrane was rinsed with Tris-buffered saline (TBS; Li-Cor Biosciences) and then stained with Ponceau S solution (Sigma-Aldrich, 6226-79-5) to visualize protein loading. Membranes were rinsed three times with 50% TBS containing 0.1% Tween-20 (v/v; TBST) and incubated in Odyssey Blocking Buffer for one hour at room temperature. Blocked membranes were incubated overnight at 4 °C with mouse anti-Gs/olf (Santa Cruz Biotechnology, #sc-55546) or mouse anti-GAPDH (Proteintech, 60004-1-Ig) in 50% blocking buffer and 50% TBST at a 1:1,000 or 1:5000 dilution, respectively. Membranes were washed with TBST before and after incubation with infrared secondary antibodies IRDye® 800CW Donkey Anti-Mouse IgG (Fischer Scientific, NC9744100) at a 1:5,000 dilution for one hour at room temperature. Membranes were imaged on a LI-COR Biosciences Odyssey imaging system.

### Visualization of Gs plasma membrane dissociation by confocal microscopy

On day 1, monoclonal ΔGs/olf HEK293 cells stably expressing EGFP-GNAS (BLC037)^39^ were seeded at 600,000 cells/dish into PDL-coated 35 mm glass-bottom dishes. At the same time, cells were transfected with 200 ng of 3xHA-NTSR1-mScarlet or HaloTag-β2AR using Lipofectamine 3000 (1:6 DNA:Lipofectamine). Cells were serum-starved overnight on the evening of day 2. On day 3, cells were washed and equilibrated for 10 min at 37°C in assay buffer (135 mM NaCl, 5 mM KCl, 0.4 mM MgCl_2_, 1.8 mM CaCl_2_, 20 mM Hepes pH 7.4, 5 mM d-glucose). For HaloTag-β2AR-transfected cells, the assay buffer also contained the cell-impermeant HaloTag dye (JF635i-HTL, 200 nM) to label surface receptors. Cells were then imaged, stimulated with 1 µM NT or isoproterenol, returned to the 37°C incubator for 30 min, and then imaged again. Images were acquired on a Nikon Ti2 inverted microscope equipped with a CrestOptics X-Light spinning disk confocal and a Plan Apo λD 100X oil-immersion objective (NA 1.45). Gs (exc. 488 nm, em. 515/30 nm) and receptor channels (NTSR1: exc. 561 nm, em. 595/31; β2AR: exc. 640 nm, em. 441/511/593/684/817 nm multiband) were captured sequentially.

### Alphafold3 AC2-Gs heterotrimer structure prediction

Full-length AC2, long-form Gαs, Gβ1, and Gγ2 were modeled with Boltz-2 at 1:1:1:1 stoichiometry with one GTP molecule using the Alphafold3 server^88^. No structural templates, experimental contact restraints, membrane, or protein lipid modifications were specified. Gγ2 was modeled without C-terminal processing or prenylation. The predicted Local Distance Difference Test (pLDDT) was used to assess model quality.

### Boltz-2 AC2-Gs heterotrimer structure prediction

Full-length AC2, long-form Gαs, Gβ1, and Gγ2 were modeled with Boltz-2 at 1:1:1:1 stoichiometry with one GTP molecule, using the same protein sequences as the AF3 comparison. No structural templates, experimental contact restraints, membrane, or protein lipid modifications were specified. Gγ2 was modeled without C-terminal processing or prenylation. Twenty usable predictions were generated using one diffusion sample per run, three recycling steps, 200 sampling steps, a diffusion step scale of 1.5, and MSA subsampling to 1,024 sequences. Controlled runs used Boltz version 2.2.1.

Precomputed multiple sequence alignments (MSAs) were reused across runs, with random subsampling to 1,024 sequences per prediction. Initial quality checks assessed sequence coverage, coordinate finiteness, backbone completeness, and confidence outputs. The two predictions with the lowest ipTM scores were retrospectively excluded, leaving 18 models for comparison. Assessment included pTM, ipTM, protein-only mean pLDDT, experimental Boltz-2 complexes were superposed onto the AF3 reference by least-squares rigid-body fitting of AC2 C2-domain Cα atoms (residues 871–1082; 212 atoms). The resulting rotation and translation were applied to the entire complex, without independently fitting the G protein subunits. After this alignment, backbone RMSDs relative to AF3 averaged. AC2–Gαs contact recovery, and enumeration of interprotein heavy-atom pairs separated by <2 Å without coordinate repair or relaxation. The representative model was selected for detailed visualization and residue-footprint comparisons because it uniquely combined maximal experimental-contact recovery within the retained ensemble, 38 of 44 mapped AC2 C1–Gαs residue-pair contacts at a minimum heavy-atom distance ≤5 Å, with no interprotein heavy-atom separations <2 Å.

### Comparison of active Gs heterotrimer models with previously observed G protein and AC interfaces

Previously generated AlphaFold 3 and Boltz-2 (model 20) complexes were compared with experimental references: the hybrid adenylyl cyclase–Gαs assembly (PDB 1AZS, chain B, AC2-derived C2; chain C, Gαs) and the nucleotide-free β2AR–Gs complex (PDB 3SN6, chain A, Gαs; chain B, Gβ1; chain G, Gγ2). Experimental residues were sequence-aligned to human-model numbering. Comparisons included only unambiguously mapped residue pairs with heavy-atom coordinates in both models and the reference. Interprotein residue pairs were contacting if their minimum heavy-atom distance was ≤5.0 Å, excluding hydrogen and deuterium. Coordinates were used without atom completion, relaxation, or confidence filtering; only the designated protein interfaces were analyzed. Contacts were reduced to unique-residue footprints on AC2 for AC2–Gαs and on Gαs for Gαs–Gβγ, combining β1 and γ2 contacts. Each focal residue was counted once; footprint overlap did not require identical contacting partners. ***Literature annotation of AC2–Gβγ interaction regions***. Predicted AC2–Gβγ footprints^20,89^ were calculated using the same contact criterion over shared full-length modeled coverage. AC2-specific peptide-binding, cross-linking, mutagenesis, domain-substitution, and region-level evidence was mapped to human-model numbering. The 169-position literature union was partitioned into nonoverlapping C1-associated regions (340–361, 469–554, 579–603) and C2-associated regions (927–935, 957–983). These intervals indicate implicated regions, not direct contact by every residue. The C1-associated set includes C1a, PFAHL-containing C1b regions, a separate C1b peptide, and coarse domain-level evidence. The C2-associated set includes the QEHA-containing region and KF-loop.

### Gs heterotrimer binding site similarity assessment across cyclases

The Alphafold3 predicted structure of the Gαs-Gβ1-Gγ2 heterotrimer in complex with AC2 was analyzed using the Protein Interfaces, Surfaces, and Assemblies (PISA) tool^90^ to identify within AC2 that mediate this interaction. The amino acid sequences of adenylate cyclases 1-9 (AC1-AC9) were subsequently aligned using ClustalW^91^ with the BLOSUM62 substitution matrix^92^. Residues corresponding to the AC2 interacting interface were then evaluated across all nine cyclases and their conservation quantified using BLOSUM62 to assess the potential compatibility of each cyclase with the predicted interaction orientation.

### Comparison of Gs-activating-dissociating vs Gs-activating-non-dissociating receptor structures

G protein-bound structures of candidate Gs-activating-non-dissociating and known Gs-activating-dissociating receptors were compared. One experimental complex per receptor was analyzed. Non-dissociating receptors were B2 (7F6I), CCK2 (7F8W), ETB (8XVE), GAL2 (7WQ4), H1 (7DFL), NK1 (7P00), NK2 (9W2J), NK3 (8JBG), and NTSR1 (9VAW). OX1 was not included because no experimental OX1–G protein complex was identified in the structure search. Dissociating receptors were A2aR (6GDG), β1AR (9L84), β2AR (3SN6), D1 (7CKW), D5 (8IRV), MC3R (9K3F), MC4R (9K3K), 5HT6R (7YS6), PAC1 (8E3X), PTH1 (8FLQ), and PTH2 (7F16). Groups describe receptor phenotype, not deposited Gα identity. All Gαs in the Gs-activating-non-dissociating group are Gq. Complexes were placed in a common membrane-oriented frame using receptor-only TM1/TM2/TM3/TM7 Cα superposition. Initial fits were refined by excluding residue pairs with residuals >2.5 Å. Class-B receptors were registered through a PTH1 reference; MC4R correspondence used GPCR generic numbering. G proteins were excluded from alignment. ***TM6 radial distance***. The cytoplasmic TM6 tip was identified by extending from the UniProt-annotated TM6 boundary toward ICL3 while local helical geometry remained continuous. Its Cα radial distance was calculated in the membrane plane relative to the membrane-normal axis through the retained matched-core Cα centroid. ***TM5 membrane extension***. Resolved residues extending cytoplasmically beyond the UniProt TM5 boundary were counted consecutively while at least one available local i↔i+3 Cα distance was 4.6–6.5 Å. Counting stopped at a failed criterion, unresolved residue, or interhelical boundary guard. ***Gα5 azimuth***. A principal-component axis was fitted to the ten consecutive Cα atoms ending at the deposited α5 helix annotation and oriented N-to-C. Its membrane-plane projection defined α5 azimuth. The zero-angle direction pointed toward the membrane-plane projection of the reference β2AR TM3 centroid; positive angles were counterclockwise when viewed from the cytoplasmic side. ***Gs αN direction***. A principal-component axis was fitted to the 11 homologous αN-core Cα atoms, G.HN.43–53, oriented N-to-C, and projected onto the membrane plane. Both helical-axis angles used the β2AR TM3–defined zero direction, with counterclockwise rotation positive when viewed cytoplasmically. As for the α5 azimuth, the zero-angle direction pointed toward the membrane-plane projection of the reference β2AR TM3 centroid; positive angles were counterclockwise when viewed from the cytoplasmic side.

### G protein positioning (α5 azimuth and αN direction) in Class A GPCR-G protein structures

Experimental human class A GPCR–G-protein complexes were identified from GPCRdb and RCSB PDB records available in November2026. The α5 analysis included 709 structures/119 distinct receptors: Gs, 185/32; Gq-family, 131/35; Go, 43/16; Gi-like, 346/62; and G13, 4/4. Receptors represented in multiple families contributed to each applicable group; overall receptor counts were deduplicated. Receptor-coupling assignments used the GPCRdb/GproteinDb merged dataset. The Gs group comprised Gs-bound complexes of primary-Gs receptors; other groups required no database-ranked Gs coupling or verified Gs-bound structure. Unknown Gs status and lower-ranked Gs coupling were excluded. Bound-family assignments followed the final five biological α5 residues (G.H5.22–26), excluding appended tags; these labels may differ from engineered Gα scaffold identities. Construct sequences were mapped to canonical sequences using global BLOSUM62 alignment with gap-opening/extension penalties of −10/−0.5. Deposited model-1, positive-occupancy Cα coordinates were used, selecting the highest-occupancy alternate without modeling unresolved residues. Receptors were superposed onto OPM-oriented β2AR (PDB 3SN6) by Kabsch fitting of corresponding GPCRdb generic positions within UniProt-defined TM1, TM2, TM3, and TM7 spans. Fits required ≥20 matched positions across ≥3 helices, without residual-based trimming. Gα underwent the same transformation but did not contribute to fitting. The α5 axis was fitted to the ten resolved Cα positions G.H5.14–23. The αN axis used the eleven homologous Cα positions G.HN.43–53 in the same receptor-aligned frame. αN mapping selected the highest-scoring N-domain reference using BLOSUM62 local alignment with the same gap penalties and required agreement with full-sequence alignment and among equally scoring mappings. All eleven positions had to be resolved and consecutive, with adjacent Cα distances of 3.4–4.2 Å. Nine structures lacked an eligible αN core, leaving 700 structures/118 receptors: Gs, 184/31; Gq-family, 131/35; Go, 43/16; Gi-like, 338/62; and G13, 4/4. Each helix axis was defined by its first principal component, oriented N-to-C and projected onto the membrane plane. Signed directions were measured relative to the projected vector from the reference receptor’s seven-TM centroid toward its TM3 centroid, with counterclockwise rotation positive when viewed from the cytoplasmic side. Note that the αN direction indicates helix-axis orientation, not centroid-position azimuth.

### Gα αN-region–Gβγ interaction-energy calculations in Class A GPCR-G protein structures

Receptor-coupling groups were retained, but non-Gs groups excluded fragments uniquely closest to Gs by maximum identity across the scored window; cross-family ties were retained. The Gq/11 group additionally required exact Gq/G11 reference-window matches. Many GPCR–Gq/11 structures employ chimeric Gα subunits bearing a Gi-derived N-terminal αN helix to enable binding of the stabilizing antibody fragment scFv16, which recognizes a composite epitope spanning the Gαi αN helix and Gβ subunit. The final restrained-coordinate cohort comprised 475 structures from 91 unique Class A receptors: Gs, 147; Gi, 280; Go, 40; Gq/11, 5; and G13, 3. Deposited Gα constructs and Gα–Gβγ orientations were analyzed without common-pose threading. The scored fragment comprised 31 homologous positions corresponding to Gαs residues 16–46 (G.HN.33–53, G. hns1.01–03, G.S1.01–07), mapped using BLOSUM62 alignment with gap-opening/extension penalties of −10/−0.5. Eligibility required complete backbone N, Cα, C, and O atoms throughout the fragment, adjacent observed atoms for terminal capping, and continuous observed Gβ/Gγ cores. Unresolved partner-terminal cuts had to lie outside an 8 Å fragment shell, with artificial caps ≥3 Å from the fragment. Failed mappings, internal backbone gaps, ambiguous partners, and unsupported chemistry were excluded. Missing backbone segments were not modeled. Missing standard side-chain atoms were rebuilt with PDBFixer 1.12; hydrogens were added at nominal pH 7, histidines assigned neutral HIE, and peptide termini capped with ACE/NME. The fragment and partner residues within 8 Å underwent restrained minimization, with backbone/cap restraints of 10,000 kJ mol^−1^ nm^−2^ and distant atoms fixed. Omitted receptor, Gα, nucleotide, and stabilizing-protein context provided repulsive guards during preparation only. Minimization used a solute dielectric of 2, 4 or 8, a tolerance of 3 kJ mol^−1^ nm^−1^, and ≤2,000 iterations. Energies were calculated with OpenMM 8.6.1 (CPU), Amber14 protein parameters (amber14-all.xml), and OBC2 generalized-Born/surface-area implicit solvent. Following an MM/GBSA-type energy-subtraction framework, local interaction energies were calculated as the molecular-mechanics plus implicit-solvation energy of the capped Gα-fragment–Gβγ complex minus those of its separated components at identical coordinates^93^. Calculations used solute/solvent dielectrics of 2/78.5, no nonbonded cutoff or added ionic screening, and a surface-area coefficient of 2.25936 kJ mol^−1^ nm^−2^. Direct electrostatic charge products were divided by the solute dielectric; generalized-Born calculations used unscaled charges and the specified dielectrics. Caps were included in scoring.

### Gα αN-region–Gβγ interaction-energy calculations in AF3 Gs heterotrimer model

G protein homology models were built based on the AlphaFold 3^88^. Human Gα sequences were threaded onto the Gs-derived backbone and side chains packed using FASPR^94^. The modeled fragment comprised the same 31 positions analyzed above (G.HN.33–53, G.hns1.01–03, G.S1.01–07; Gs-template residues 16–46). Twelve unique sequences represented 13 subtype labels because the GαoA/GαoB fragments were identical. A common 33-residue partner union shell, defined using an 8 Å cutoff, was used across constructs; full Gβ1γ2 was retained for scoring. Ten preparations were evaluated per sequence. Preparation 0 retained the unperturbed FASPR-packed coordinates; preparations 1–9 used topology-permitted χ1/χ2 perturbations sampled uniformly within ±35°, excluding proline. NumPy’s default random generator used residue-specific seeds derived from the first 16 hexadecimal characters of SHA256 (seed|chain|residue_id). Preparation indices were matched across groups. All ten preparations were pooled without outcome-dependent seed replacement or outlier removal. Capping, force-field/solvation settings, positional restraints, minimization parameters, and fixed-coordinate interaction-energy scoring followed the preceding energy-calculation section, using OpenMM 8.6. Remaining Gα, AC2, and GTP atoms supplied repulsive context during refinement only. The guard used a force constant of 100,000 kJ mol^−1^ nm^−2^, initial 10 Å candidate neighbors, covalent/1–3 exclusions and contact distances equal to summed atomic radii minus 0.5 Å. Accepted preparations required a movable force-component RMS ≤10 kJ mol^−1^ nm^−1^. The primary analysis used solute dielectric ε = 2. Identical refined coordinates were rescored at ε = 4 and 8.

### Lennard–Jones interactions, buried surface area, and residue-level mapping

Lennard–Jones (LJ) energies were evaluated from the previously prepared coordinates using Amber14 all-atom parameters and the standard 12–6 potential, with arithmetic-mean atomic σ values and geometric-mean well depths. Attractive and repulsive contributions were summed over all cross-interface atom pairs, including hydrogens, without a distance cutoff; each pair was counted once. LJ terms were evaluated separately from electrostatic and implicit-solvation contributions. Terminal caps were included in total interaction scores but excluded from residue-level heat maps. ***Buried surface area***. Heavy-atom solvent-accessible surface area (SASA) was calculated using the Shrake–Rupley algorithm implemented in Biopython (Bio.PDB)^95^, with default atomic radii, a 1.4 Å probe, and 960 surface points per atom^96^.Heavy-atom solvent-accessible surface area (SASA) was calculated using the Shrake–Rupley algorithm implemented in Biopython (Bio.PDB)^95^, with default atomic radii, a 1.4 Å probe, and 960 surface points per atom^96^. Burial was defined as the SASA of the isolated prepared Gα fragment minus its SASA in the Gα-fragment–Gβγ complex, summed by residue without dividing by two. For observed structures, values were averaged within each receptor/cohort and then equally across receptors. Receptor-balanced means were mapped onto representative Gα surfaces. ***Residue-level LJ heat maps***. Cross-interface LJ contributions were summed for each Gα residue across 31 aligned positions: G.HN.33–53, G.hns1.01–03, and G.S1.01–07, corresponding to the αN helix, αN–β1 junction, and adjacent Gα β1 strand^97^. The observed-structure heat map included Gβ interactions only, whereas the common-backbone model heat map included Gβγ interactions. Observed values were averaged within receptor/cohort and then equally across receptors; modeled values were averaged across ten preparations per sequence. Each heat-map value was the corresponding cohort or sequence mean minus the Gs mean at the same position.

### Gα and adenylyl cyclase expression in cortical NTSR1-positive cells

Mouse data were obtained from the Allen Mouse Whole Cortex and Hippocampus SMART-seq atlas. The cohort comprised 1,456 reporter-selected cells from the combined prelimbic–infralimbic (PL–ILA) dissection of donors 364568, 365876, and 366289 (two male, one female). All 230 cells with ≥1 raw Ntsr1 read were included. Released SMART-seq counts included intronic and exonic reads and were not UMI counts. Human data were obtained from the Allen human neocortex anterior cingulate cortex dataset through CELLxGENE Census release 2025-11-08. The dataset comprised 135,462 nuclei profiled using 10x Chromium 3′ v3 from five neurotypical donors: H19.30.001, H19.30.002, H18.30.002, H18.30.001, and H200.1023 (three male, two female). Using released cell-type annotations, analyses included 14,420 NTSR1-positive glutamatergic nuclei (≥1 UMI). Counts per million (CPM) were calculated as 10^6^× gene count divided by total library counts, using all 45,768 matrix genes for mouse and per-nucleus raw-count totals from Census metadata for human. Within each target population, detection percentage was the percentage of cells or nuclei with ≥1 raw read (mouse) or ≥1 UMI (human). Expression was summarized as the arithmetic mean of per-cell or per-nucleus log_2_(CPM+1), including zeros, across pooled donors without equal-donor weighting. Dot size represented detection percentage and color represented mean log_2_(CPM+1). Genes were ordered by descending mean CPM. The panel comprised GNAS, GNAL, GNAQ, GNA11, GNA14, GNA15, GNAI1, GNAI2, GNAI3, GNAO1, GNAZ, GNA12, GNA13, GNAT3, and ADCY1–ADCY9, using species-appropriate gene symbols. Data retrieval and analysis were performed using Biomni (Phylo) under author supervision.

### NTSR1 knockout and Gαs and adenylyl cyclase co-expression validation by RNAscope RNA in situ hybridization

Gαs and adenylyl cyclase expression was confirmed in NTSR1 expressing mouse cortical brain slices using RNAScope. Subjects were euthanized with a lethal dose of isofluorane (Piramal Critical Care, Bethelham, PA) and sacrificed by rapid decapitation. Brains were extracted, frozen in optimum cutting temperature compound (VWR Scientific Products) and stored at -80° C. Brains were later sliced coronally on a cryostat at 14 µm thickness and sections were mounted on Colorfrost Plus slides (Fisher Scientific, Waltham, MA, USA). Slides were stored at -80° C until RNAscope procedure treatment. The procedure labeled for mRNA expression of NTSR1 (Mm-Ntsr1-C1), GNAS (Mm-Gnas-O1-C3), and Adacy2 (Mm-Adcy2-C2). The protocol follows the manufacturer’s protocol from the Multiplex fluorescent v2 assay produced by Advanced Cell Diagnostics (ACD) (Neward, CA, United States) as described below. Slides were removed from -80° C storage and fixed in 10% neutral buffered formalin (Sigma Aldrich, Burlington, MA, USA) for 15 minutes at 4°C. Slides were rinsed twice in phosphate-buffered saline (9.8 g/L PBS), which contains 80 g/L sodium chloride, 14 g/L sodium phosphate dibasic, 3 g/L sodium phosphate monobasic, and 2 g/L potassium chloride (Fisher Scientific), at pH 7.4 and then dehydrated for 5 minutes each in 50%, 70%, 100%, and 100% ethanol at room temperature. After air-drying for 5 minutes, hydrophobic barriers were drawn around the tissue to minimize loss of applied solutions. Slides were treated with Protease IV, incubated at room temperature for 30 minutes, and washed twice for 2 minutes in 1xPBS. Probes were diluted to a 50:50 ratio of probe mixture and probe diluent. Each probe mixture contained a 50:1 ratio of C1:C2 and/or C3. After applying 75 uL of probes to each slice, the slides were incubated at 40°C for 2 h. Following incubation, tissues were washed twice at room temperature for 2 minutes each with a washing buffer solution (8.7g/L of sodium chloride, 4.41g/L of sodium citrate, 3g/L of sodium dodecylsulfate) as previously described^98^. Tissues were then incubated with amplifying probes (AMP1, AMP2, and AMP3, Advanced Cell Diagnostics) at 40° C for 30 minutes, 30 minutes, and 15 minutes, respectively. Slides were washed with washing buffer solution twice at room temperature for 2 minutes each between each incubation step. Slides were incubated with horseradish peroxidase (HRP) (Advanced Cell Diagnostics) for the corresponding channel at 40° C for 15 minutes, then with a fluorescent Opal dye probe at 40° C for 30 minutes, and finally with HRP blocker (Advanced Cell Diagnostics) at 40° C for 15 minutes. Opal dyes were diluted to a concentration of 1:750 for all channels using TSA buffer. Slides were washed with washing buffer solution twice at room temperature for 2 minutes each between each incubation step. Slides were coverslipped with ProLong Gold Antifade Mountant (Advanced Cell Diagnostics) and stored at 4°C. Tissue slices were scanned with a fluorescent microscope for visual inspection of gene expression within specific brain regions, confirmed using a Mouse Stereotaxic Atlas. Sections were taken at matched locations across brains, representing a rostral-caudal distance of <0.5 mm. All images were captured using a Leica TCS SPE confocal microscope under standardized parameters. Images were obtained from both hemispheres of two tissue sections per brain region per subject, resulting in four images per brain region per subject, with a 60x advanced correction system objective. All images were analyzed using Imaris software (Oxford Instruments, version 9.7.2). Each image was a composite of the following: NTSR1 (yellow), Gnas (green), or Adcy2 (cyan). Each image was analyzed using the surface model with the filters of area and volume. The average surface count for each animal was calculated by adding the total number of surfaces generated by the model for all images for each subject and dividing that by the number of images for each subject.

### Animals

All mouse studies were performed in accordance with the National Institutes of Health Guidelines for Animal Care and Use of Laboratory Animals and with approved animal protocols from the University of Minnesota University Animal Care and Use Committee. The mice studied included: C57BL/6J mice (Jackson Laboratory, 000664), global *Ntsr1*^−/−^ mice (B6.129P2-Ntsr1tm1Dgen/J, Deltagen, Jackson Laboratory strain 005826) and their WT littermates. All mouse lines were backcrossed onto a C57BL/6J genetic background for at least ten generations before use. Experiments included both male and female mice. *Ntsr1*^−/−^ mice for experimental use were exclusively generated by *Ntsr1*^+/−^ × *Ntsr1*^+/−^ breeding, such that littermate WT mice could serve as controls. Homozygous Cas9GFP mice (B6J.129(Cg)-Gt(ROSA)26SORtm1.1/(CAG-cas9*,-EGFP)Fezh/J; strain #026179) mice were purchased from the Jackson Laboratory (Bar Harbor, ME) and were bred in-house to generate offspring used for ablation studies in cortical cultures. Mice were group housed in conventional cages with Teklad irradiated corncob bedding (Inotiv) and Enviro-Dri nesting material (Fibercore) and maintained on a 14-h– 10-h light–dark cycle. Tap water and standard laboratory chow were supplied ad libitum, except during testing.

### AAV design and production

Adeno-Associated Viruses (AVVs) used in this study were designed and generated by the University of Minnesota Viral Vector and Cloning Core (Minneapolis, MN). To determine cAMP dynamics in C57Bl/6J and Ntsr1^−/−^ an AAV in which expression of the GloSensor is controlled by the short (0.4Kb) CaMKII promoter^99^ in excitatory neurons was developed using standard cloning procedures. For Gs ablation studies, the Cas9-GFP mouse line was used in combination with an AAV that, in addition to the GloSensor, expressed gRNAs against the mouse Gs subunit (or LacZ control) driven by the U6 promoter. gRNA sequences used were: Gs: 5’-CGTTAAACCCATTAACATGC-3’ and 5’-CATTGACAGACCATTCCGCG-3’, and LacZ: 5’-CCCGAATCTCTATCGTGCGG -3’. AAVs were packaged in PHP.eB serotype (>1x10^12^ genocopies/mL) and purified using established procedures. The GloSensor sequence (pGloSensor-22F cAMP) was obtained from Promega Corporation (Madison, WI). Two packaging plasmids were obtained from Addgene (Watertown, MA): pUCmini-iCAP-PHP.eB (Addgene plasmid #103005) was a gift from Viviana Gradinaru and pAdDeltaF6 (Addgene plasmid #112867) was a gift from James M. Target-specific gRNAs were designed with CRISPOR and ChopChop using the Genome Reference Consortium Mouse Build 39 (C57BL/6J strain) for alignment. AAVs were stored at -80°C in single-use aliquots.

### Primary cortical neuron culture and cAMP measurement by GloSensor

Cortical neuron culture was prepared from neonatal (P0-3) mouse pups as described^100^, with minor modifications. Briefly, a pup was decapitated, and the brain was removed and placed on a 40-mm petri dish containing HBSS (Ca^2+^- and Mg^2+^-free, with 1 mM HEPES) and FBS (5% v/v). Cerebellum and olfactory bulbs were removed, and the brain was bisected along the sagittal plane. Meninges were carefully removed, and cortices were isolated from remaining brain tissues. Cortices were cut into several pieces and washed with HBSS twice. Subsequently, tissue fragments were placed into HBSS containing 0.05% Trypsin-EDTA (20% v/v) for enzymatic digestion and incubated at 37°C for 10 min. Trypsin solution was removed, and tissues were immediately washed with ice-cold HBSS containing FBS (5% v/v) twice, followed by DMEM containing FBS (10% v/v). Cortical tissues were manually dissociated by gentle trituration in DMEM containing FBS (10% v/v), and dissociated cell suspension was filtered through 40-µm cell strainer. Cells were counted using a hemocytometer. 30,000 cells (for cAMP bioluminescence assay) were plated in each well of a 96-well plate. Cells were maintained in an incubator at 37°C with 5% CO_2_ for 2 hours. DMEM media was removed and replaced with growth medium (Neurobasal-A medium, 1x Glutamax, 1x antibiotic/antimycotic, 1x B27). Half of the medium was replaced with a fresh growth medium every 3 days. Neuronal infection was performed on the first media change. Adeno-associated virus (AAV) vectors were mixed to the fresh growth medium, and 0.5 µL of virus was added each well. After viral infection, cells were incubated at 37°C for 14 or 21 days. To perform the cAMP GloSensor assay, culture medium in a 96-well plate was removed and replaced with HBSS (containing Ca^2+^ and Mg^2+^) with D-luciferin (250 µM) and TTX (0.5 µM). Then, the plate was incubated for 30 min at 37°C. The plate was inserted to CLARIOstar^®^ Plus plate reader (BMG Labtech; Ortenberg, Germany) to measure luminescence. Baseline luminescence was measured for 10 cycles (1 min/cycle), followed by agonist-induced luminescence for additional 15 cycles.

### AI-assisted computational analysis

Biomni (Phylo), an AI-assisted research platform, was used to support computational workflows for Boltz-2 model building, structural comparisons, interaction-energy calculations, RNA-sequencing analysis, building supplementary tables with curve parameters and statistics, and citation organization. All analyses were conducted under the direction and supervision of the authors, who retain responsibility for methodological decisions, evaluation of the outputs, and interpretation of the results. Custom analysis scripts are available from the corresponding author upon request.

### Statistical analysis

All data are represented as mean ± s.e.m., unless otherwise indicated. Data were analyzed and plotted using the software GraphPad Prism v.10.1.2. Information on curve fitting, statistical tests and *n* numbers are provided in figure legends and Supplementary Tables 1–6. In Supplementary Tables 1–6, N represents the number of biological replicates, unless otherwise indicated. All data represent the average of at least three biological replicates from three independent experiments. Cell-based experiments included two or three technical replicates for every condition. A *P* value of less than 0.05 was accepted as statistically significant. All data are presented as mean ± SEM, unless otherwise indicated. Points were fitted to lines or sigmoidal curves, with curve bottom, EC_50_ and top (maximum effect, E_max_) unconstrained. “N” represents independent biological replicates, unless otherwise indicated.

## Figure illustrations

Method and concept figure illustrations were created using BioRender. Images of GPCR, G protein, and AC structures were created in ChimeraX (UCSF, v.1.12).

## Abbreviations

AC: adenylyl cyclase
AF3: AlphaFold 3
BRET: bioluminescence resonance energy transfer
EPAC: exchange protein directly activated by cAMP
GαsL/GαsS: long/short splice isoforms of Gαs
masGRK3ct: membrane-associated C-terminal fragment of GRK3
mPFC: medial prefrontal cortex
NT: neurotensin

## SUPPLEMENTAL INFORMATION

Attached as a separate file.

## DATA AVAILABILITY

The data that support the findings of this study will be deposited in the Harvard Dataverse Repository and are available from the corresponding author upon request.

## ACKNOWLEDGEMENTS

This work was supported, in part, by NIH/NIDA R01 DA061773 (L.M.S., S.H.O.), NINDS UG3 NS141745 (L.M.S., S.H.O.), NIDA R00 DA048970 (L.M.S.), NIDA F31 DA062411 (M.N.M.), NIDA UH3 DA050316 (L.M.S., S.H.O.), NIDA T32 DA007234 (K.L.P.), NIGMS R00 GM151441 (E.E.B.), R01 NS121093 (K.W.) and the University of Minnesota Foundation AP-0323-04 (L.M.S.). This work was also supported by the NIH/NIDA P30DA048742-sponsored Viral Innovation Core and Viral Vector and Cloning Core at the University of Minnesota (E.M.). A.I. was funded by KAKENHI JP21H05113 and JP24K21281 from the Japan Society for the Promotion of Science (JSPS), JP22ama121038 and JP22zf0127007 from the Japan Agency for Medical Research and Development (AMED), and JPMJFR215T and JPMJMS2023 from the Japan Science and Technology Agency (JST). TRUPATH was a gift from Bryan Roth (Addgene kit #1000000163). We thank Dr. Luke Lavis (Janelia) for providing Halo Tag dye JF635i-HTL, and Dr. Margaret Titus (University of Minnesota) for the use of their microscope. We thank Crystal Lemchi for preparing mouse brain sections for RNAscope. We thank Maddison Shackelford for their support with Western blotting. We are grateful to Dr. Kirill Martemyanov (University of Miami) for sharing the masGRKct sensor constructs and Dr. Mikel Garcia-Marcos (Boston University) for sharing the Gs inhibitor BP2. We thank Dr. Mark von Zastrow (UCSF) for sharing ΔGs/olf EGFP-GNAS HEK293 cells.

## AUTHORS CONTRIBUTIONS

Study design: L.M.S, V.L.R, S.H.O., E.M.F.d.V, M.S, K.L.P., R.K.A., M.N.M., J.K., M.H., E.B., and C.M.; Funding acquisition: L.M.S., M.S., K.W., E.B. and S.H.O.; Data collection: V.L.R, K.L.P., R.K.A., J.K., M.N.M., C.M., M.S., and M.H. Data analysis: V.L.R, K.L.P., R.K.A., J.K., M.N.M., C.M., M.S., and M.H Data interpretation: L.M.S, V.L.R, S.H.O., M.S., K.L.P., R.K.A., J.K., M.N.M., E.B., C.M., and M.H.; Drafting paper: L.M.S, V.L.R, E.M.F.d.V, M.N.M, M.S., E.M., and C.M.; Revised paper critically for intellectual content: L.M.S, V.L.R, S.H.O., E.M.F.d.V, M.S., K.L.P., R.K.A., J.K., M.N.M., E.B., C.M., and M.H.

