## Supplementary Information for "Intact Gs heterotrimer signaling by Gq-preferring GPCRs"

*Correspondence: lslosky@umn.edu


### Contents:


I. Supplemental Figures (legends) ... 3

II. Supplemental Tables ... 16


### I. Supplemental Figure List:


**Figure S1.** Comparison of primary and secondary Gs coupling detection across GPCR datasets ... 3
**Figure S2.** Genetic and mutational evidence for Gαs-dependent cAMP signaling by NTSR1 and β2AR. ... 4
**Figure S3.** β2AR overexpression does not change lack of group II cyclase cAMP potentiation ... 5
**Figure S4.** Tethering and localization studies support NTSR1 signaling through intact Gs heterotrimers. ... 7
**Figure S5.** Structural modeling and functional support for Gs heterotrimer–adenylyl cyclase coupling. ... 9
**Figure S6.** NK1 and BK2 promote Gβγ recruitment to AC2 without detectable Gs dissociation. ... 11
**Figure S7.**FDA-approved agents and selected US clinical trials for compounds targeting candidate Gs heterotrimer activating receptors. ... 12
**Figure S8.** Gs-favored αN–Gβγ interface energetics and chimera specificity controls ... 13
**Figure S9.** cAMP in cortical neurons supplemental data. ... 15


### II. Supplemental Table List:


**Table S1.** Figure 1 curve parameters and statistics ... 16
**Table S2.** Figure 2 curve parameters and statistics ... 19
**Table S3.** Figure 3 curve parameters and statistics ... 22
**Table S4.** Figure 4 curve parameters and statistics ... 25
**Table S5.** Figure 5 curve parameters and statistics ... 28
**Table S6.** Figure 6 curve parameters and statistics ... 32
**Table S7.** Figure 7 curve parameters and statistics ... 34
**Table S8.** Receptors/PDBs for G-protein position analyses ... 36
**Table S9.** Receptors/PDBs for αN-region–Gβγ energy analysis ... 39

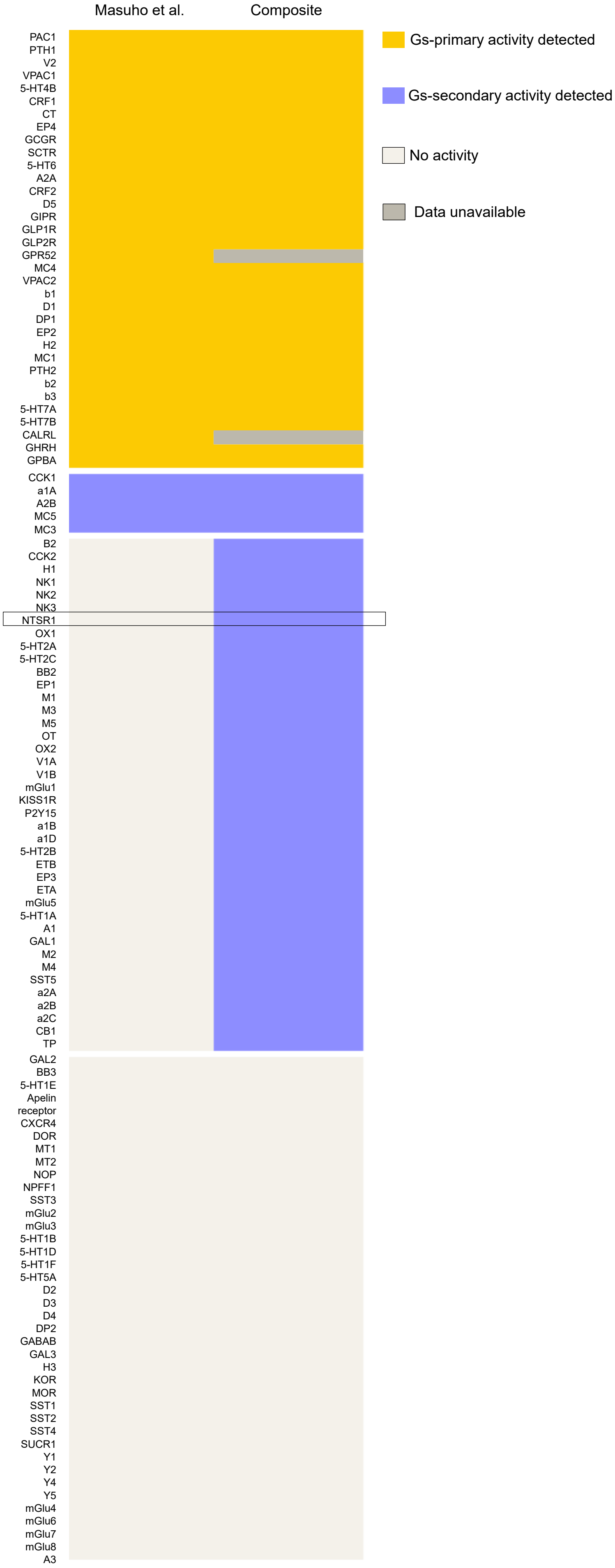

Masuho et al.
Composite
PAC1
PTH1
V2
VPAC1
5-HT4B
CRF1
CT
EP4
GCGR
SCTR
5-HT6
A2A
CRF2
D5
GIPR
GLP1R
GLP2R
GPR52
MC4
VPAC2
b1
D1
DP1
EP2
H2
MC1
PTH2
b2
b3
5-HT7A
5-HT7B
CALRL
GHRH
GPBA
CCK1
a1A
A2B
MC5
MC3
B2
CCK2
H1
NK1
NK2
NK3
NTSR1
OX1
5-HT2A
5-HT2C
BB2
EP1
M1
M3
M5
OT
OX2
V1A
V1B
mGlu1
KISS1R
P2Y15
a1B
a1D
5-HT2B
ETB
EP3
ETA
mGlu5
5-HT1A
A1
GAL1
M2
M4
SST5
a2A
a2B
a2C
CB1
TP
GAL2
BB3
5-HT1E
Apelin receptor
CXCR4
DOR
MT1
MT2
NOP
NPFF1
SST3
mGlu2
mGlu3
5-HT1B
5-HT1D
5-HT1F
5-HT5A
D2
D3
D4
DP2
GABAB
GAL3
H3
KOR
MOR
SST1
SST2
SST4
SUCR1
Y1
Y2
Y4
Y5
mGlu4
mGlu6
mGlu7
mGlu8
A3
Gs-primary activity detected
Gs-secondary activity detected
No activity
Data unavailable

**Supplemental Figure 1. Comparison of primary and secondary Gs coupling detection across GPCR datasets - Supporting Figure 1.** Each row represents one of 118 mammalian GPCRs. The Masuho et al. column shows Gs activity detected using a kinetic BRET assay that monitors the availability of free Gβγ following receptor stimulation. In this dataset, primary coupling was assigned to the G protein with the fastest activation rate, whereas other G proteins showing statistically significant activation were classified as secondary couplings. The composite column summarizes coupling evidence from the Inoue et al. (2019) chimeric-Gα TGFα-shedding screen, the Avet et al. (2022) EMTA/ebBRET screen, and expert-curated IUPHAR/BPS Guide to Pharmacology annotations, accessed through GproteinDb. These sources combine quantitative pharmacological measurements with literature-based primary/secondary transducer assignments. Yellow indicates Gs classified as a primary or preferred transducer; purple indicates Gs activity or coupling classified as secondary to another preferred G-protein pathway; off-white indicates no Gs activity detected; and gray indicates unavailable data. Primary and secondary classifications reflect the rankings or annotations of the respective sources, not a shared quantitative response threshold. Among non-Gs-primary receptors, 40 had a composite Gs assignment not detected in the Masuho dataset; none showed the reverse discrepancy. The outlined NTSR1 row highlights secondary Gs coupling in the composite dataset despite no detectable Gs-dependent dissociated-Gβγ response in the Masuho assay. Colors indicate categorical assignments rather than response magnitudes.

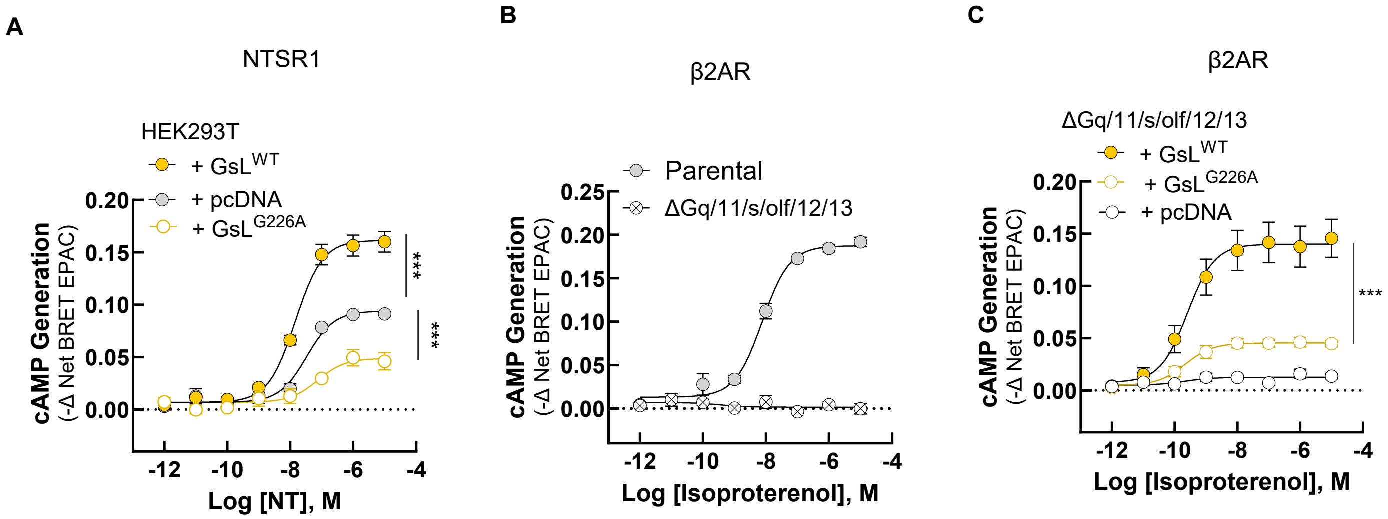


**Supplemental Figure 2. Genetic and mutational evidence for Gαs-dependent cAMP signaling by NTSR1 and β2AR. Supporting Figure 2.**

**A) NTSR1 cAMP generation requires G protein GTP exchange.** HEK293T cells transiently expressing NTSR1 were supplement with either WT GαsL, G226A GαsL or pcDNA. Ligand-induced cAMP generation was measured by EPAC BRET (N=3). pcDNA vs $GsL^{WT}$ $F (1, 90) = 140.8$, ***$p<0.0001$. pcDNA vs $GsL^{G226A}$ $F (1, 90) = 50.66$ ***$p<0.0001$.

***Curve Fits:***
*+ pcDNA Slope: 0.001362 (0.0004559 to 0.002268)*
*+ $GsL^{WT}$: $EC_{50}$ 2.5e-10 (8.1e-11 to 8.4e-10), Top 0.14 (0.12 to 0.16)*
*+ $GsL^{G226A}$: $EC_{50}$ 2.2e-10 (7.9e-11 to 6.6e-10), Top 0.045 (0.041 to 0.050).*

**B) β2AR cAMP generation is Gαs dependent.** In cells lacking every Gα isoform but Gi/o (ΔGq/11/s/olf/12/13 and their parentals endogenous β2AR ligand-induced cAMP generation was measured by EPAC BRET (N=3).

***Curve Fits:***
*Parental: $EC_{50}$ 7.6e-9 (5.3e-9 to 1.1e-8), Top 0.19 (0.18 to 0.20)*
*ΔGq/11/s/olf/12/13: Slope: 457.2 (-463.5 to 1378)*

**C) β2AR cAMP generation required G protein GTP exchange.** In ΔGq/11/s/olf/12/13 cells with endogenous β2AR supplemented with either WT GαsL, G226A GαsL or pcDNA, ligand-induced cAMP generation was measured by EPAC BRET (N=3). WT vs G226A $F(1, 122) = 16.19$ ***$p<0.0001$ (N=3).

***Curve Fits:***
*+ $GsL^{WT}$: $EC_{50}$ 3.4e-8 (2.1e-8 to 5.4e-8), Top -0.094 (-0.10 to -0.087)*
*+ $GsL^{G226A}$: $EC_{50}$ 6.4e-8 (1.4e-8 to 2.2e-7), Top -0.049 (-0.058 to -0.040).*

For all graphs, points were fitted to lines or sigmoidal curves, with curve bottom, $EC_{50}$ and top (maximum effect, $E_{max}$) unconstrained. Data are mean ± s.e.m. “N” denotes independent biological replicates.

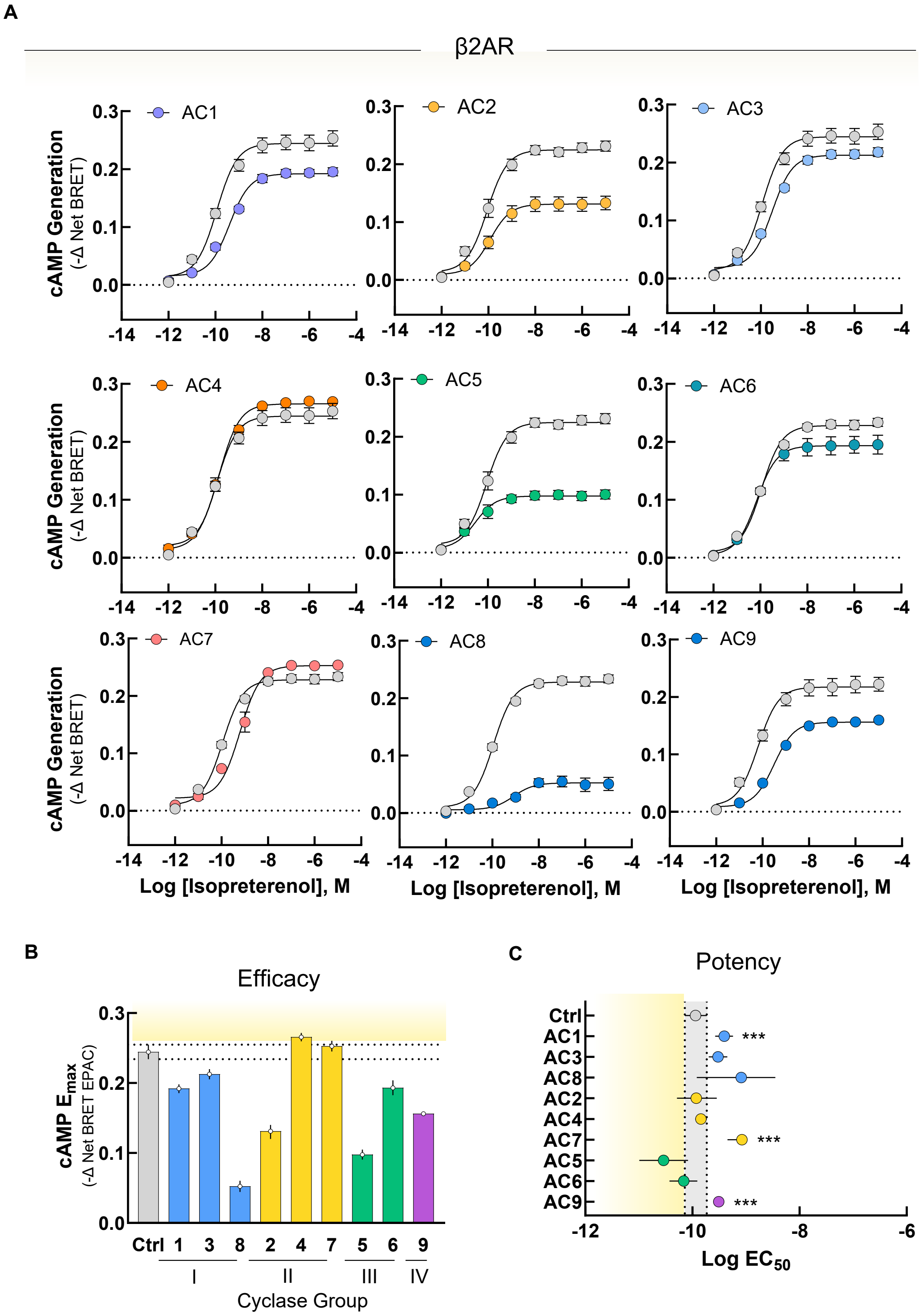



**Supplemental Figure 3. β2AR overexpression does not change lack of group II cyclase cAMP potentiation. Supporting Figure 3.**

**A) Transiently expressed β2AR cAMP generation not potentiated by AC overexpression.** HEK293T cells transiently expressing β2AR were supplement with AC1, AC2, AC3, AC4, AC5, AC6, AC7, AC8, AC9, or pcDNA. Ligand-induced cAMP generation was measured by EPAC BRET. (N=3).

***Curve Fits:***

*AC1 (N=3).* pcDNA: $EC_{50}$ 1.1e-10 (7.3e-11 to 1.8e-10), Top 0.24 (0.23 to 0.25); AC1: $EC_{50}$ 3.9e-10 (2.7e-10 to 5.7e-10), Top 0.19 (0.19 to 0.20).

*AC2 (N=3).* pcDNA: $EC_{50}$ 8.8e-11 (5.6e-11 to 1.4e-10), Top 0.22 (0.22 to 0.23); AC2: $EC_{50}$ 1.2e-10 (5.1e-11 to 2.9e-10), Top 0.13 (0.12 to 0.14).

*AC3 (N=3).* pcDNA: $EC_{50}$ 1.1e-10 (7.3e-11 to 1.8e-10), Top 0.24 (0.23 to 0.25); AC3: $EC_{50}$ 3.0e-10 (2.0e-10 to 4.5e-10), Top 0.21 (0.21 to 0.22).

*AC4 (N=3).* pcDNA: $EC_{50}$ 1.1e-10 (7.3e-11 to 1.8e-10), Top 0.24 (0.23 to 0.25); AC4: $EC_{50}$ 1.4e-10 (1.1e-10 to 1.9e-10), Top 0.27 (0.26 to 0.27).

*AC5 (N=3).* pcDNA: $EC_{50}$ 8.8e-11 (5.6e-11 to 1.4e-10), Top 0.22 (0.22 to 0.23); AC5: $EC_{50}$ 2.9e-11 (1.0e-11 to 8.3e-11), Top 0.098 (0.091 to 0.10).

*AC6 (N=3***).** pcDNA: $EC_{50}$ 1.1e-10 (8.5e-11 to 1.5e-10), Top 0.23 (0.22 to 0.23); AC6: $EC_{50}$ 6.9e-11 (3.8e-11 to 1.2e-10), Top 0.19 (0.18 to 0.20).

*AC7 (N=3).* pcDNA: $EC_{50}$ 1.1e-10 (8.5e-11 to 1.5e-10), Top 0.23 (0.22 to 0.23); AC7: $EC_{50}$ 6.2e-10 (4.5e-10 to 8.4e-10), Top 0.25 (0.25 to 0.26).

*AC8 (N=3).* pcDNA: $EC_{50}$ 1.1e-10 (8.5e-11 to 1.5e-10), Top 0.23 (0.22 to 0.23); AC8: $EC_{50}$ 8.2e-10 (1.2e-10 to 3.5e-9), Top 0.052 (0.044 to 0.060).

*AC9 (N=3).* pcDNA: $EC_{50}$ 6.4e-11 (3.5e-11 to 1.1e-10), Top 0.22 (0.21 to 0.23); AC9: $EC_{50}$ 3.1e-10 (2.6e-10 to 3.7e-10), Top 0.16 (0.15 to 0.16).

**B) Individual isoproterenol concentration-response curves.** *β2AR overexpression efficacy summary.*

**C) Efficacy and potency summary data.** *β2AR overexpression potency summary.*

For all graphs, points were fitted to lines or sigmoidal curves, with curve bottom, $EC_{50}$ and top (maximum effect, $E_{max}$) unconstrained. Data are mean ± s.e.m. “N” denotes independent biological replicates.

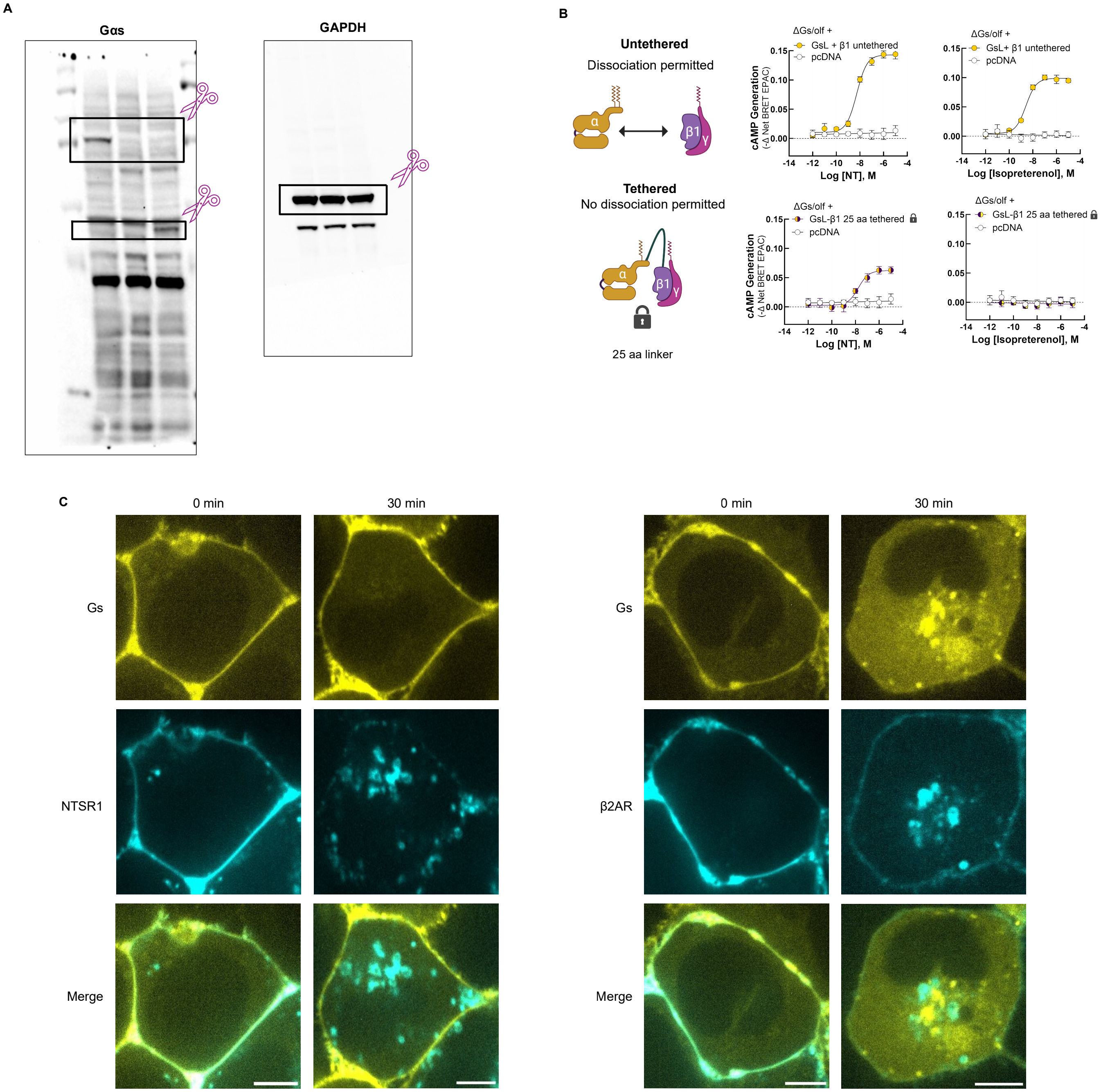


**Supplemental Figure 4. Tethering and localization studies support NTSR1 signaling through intact Gs heterotrimers.** Supporting **Figure 4.**

**A) Uncropped/Unaltered representative western blots for Gs/olf and GAPDH in ΔGs/olf cell lysates.**

**B) GsL-β1 tethered construct elevates NTSR1- but not β2AR-medicated cAMP generation in genetically intact cells.** HEK293T cells transiently expressing NTSR1 or endogenous β2AR were supplemented with either tethered GsL-β1 with a longer 25 amino acid or the equivalent amount of empty pcDNA vector. Ligand-induced cAMP generation was measured by EPAC BRET (N=3).

***Curve Fits:***
*NTSR1untethered GsL-β1 pcDNA: Linear fit, Slope 4.8e-4 (-1.4e-3 to 2.4e-3) −Δ Net BRET / log10(M); GsL + β1 untethered: $EC_{50}$ 5.4e-9 (3.6e-9 to 7.9e-9), Top 0.14 (0.14 to 0.15).*

*β2AR; untethered GsL-β1 pcDNA: $EC_{50}$ NA (linear fit), Top NA (linear fit), Slope -4.0e-4 (-2.5e-3 to 1.7e-3) −Δ Net BRET / log10(M); GsL + β1 untethered: $EC_{50}$ 2.6e-9 (1.8e-9 to 3.8e-9), Top 0.099 (0.094 to 0.10).*

*NTSR1; 25-aa tether GsL / β1 pcDNA: $EC_{50}$ NA (linear fit), Top NA (linear fit), Slope 4.8e-4 (-1.4e-3 to 2.4e-3) −Δ Net BRET / log10(M); GsL-β1 25 aa tethered: $EC_{50}$ 1.7e-8 (6.1e-9 to 5.7e-8), Top 0.062 (0.053 to 0.072).*

*β2AR; 25-aa tether GsL / β1 pcDNA: $EC_{50}$ NA (linear fit), Top NA (linear fit), Slope -4.0e-4 (-2.5e-3 to 1.7e-3) −Δ Net BRET / log10(M); GsL-β1 25 aa tethered: Linear fit, Slope -3.7e-4 (-2.0e-3 to 1.3e-3) −Δ Net BRET / log10(M).*

**C) Activated NTSR1 does not promote Gs internalization, whereas activated β2AR does.** ΔGs/olf HEK293 cell stably expressing EGFP-GNAS *(Top row)* and transiently expressing 3xHA-NTSR1-mScarlet or HaloTag-β2AR *(Middle row)* were treated with 1μM NT or isoproterenol for the indicated times. Bottom row shows the merged image. Images are representative of N=3 biological replicates. Scale bar = 10μm.

For all graphs, points were fitted to lines or sigmoidal curves, with curve bottom, $EC_{50}$ and top (maximum effect, $E_{max}$) unconstrained. Data are mean ± s.e.m. “N” denotes independent biological replicates.

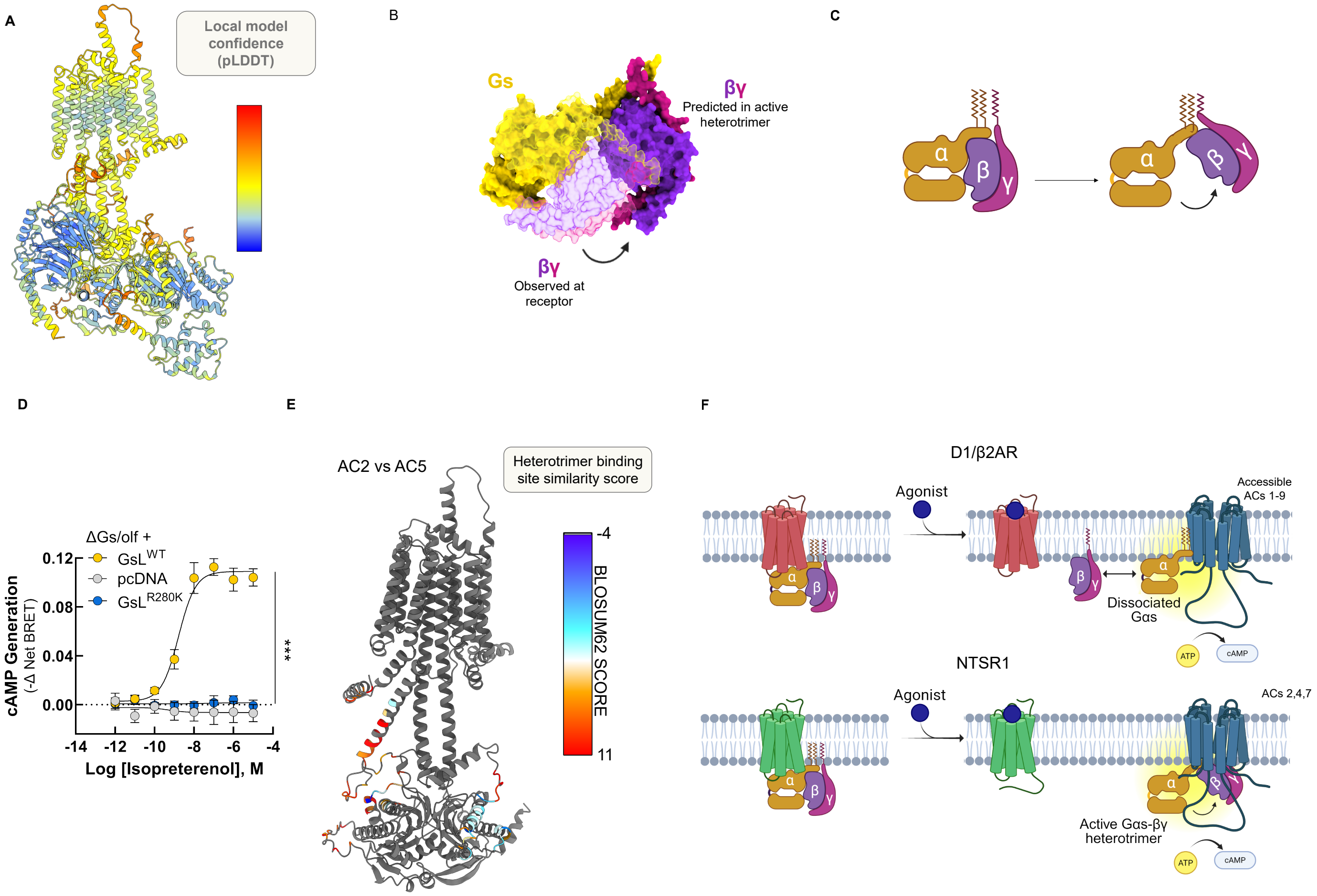


**Supplemental Figure 5. Structural modeling and functional support for Gs heterotrimer–adenylyl cyclase coupling. Related to Figure 4.**

**(A) Structural confidence of the AlphaFold 3–predicted AC2–Gs heterotrimer complex, comprising full-length AC2, long-form Gαs (GαsL), Gβ1, and Gγ2.** The model is colored by predicted local distance difference test (pLDDT) score, with blue indicating higher local structural confidence and red indicating lower confidence. These scores describe confidence in local structure rather than experimental validation of the predicted interprotein arrangement.

**(B) Comparison of Gβγ positioning in receptor-bound Gs and the predicted AC2-associated Gs heterotrimer.** AlphaFold 3 and Boltz-2 models predict that Gβγ reorients relative to Gαs, exposing the canonical adenylyl cyclase–binding surface while retaining contacts with the N-terminal αN region of Gαs. Gαs is shown in yellow, Gβ in purple, and Gγ in magenta; the receptor-associated Gβγ position is shown semitransparently. The curved arrow indicates the proposed reorientation. Across the computational models, canonical Gαs–AC docking is more consistent than the precise placement of Gβγ against AC2.

**(C) Schematic of the proposed clamshell-like rearrangement of the Gs heterotrimer.** Relative movement of Gαs and Gβγ opens the interface that otherwise occludes the AC-binding surface of Gαs, while preserving association near αN. This arrangement provides a structural model for effector engagement without complete Gαs–Gβγ dissociation. The schematic illustrates a proposed conformational transition, not an experimentally resolved intermediate.

**(D) Mutation of the canonical AC-contact residue R280 in GαsL prevents rescue of β2AR-mediated cAMP generation.** Isoproterenol concentration–response curves were measured using the BRET-based EPAC cAMP biosensor in HEK293 ΔGs/olf cells supplemented with wild-type GαsL, GαsL R280K, or empty pcDNA vector. Wild-type GαsL restored cAMP generation, whereas R280K did not, consistent with a requirement for the canonical Gαs–AC interface in β2AR signaling as well as in the NTSR1-mediated response examined in Figure 4. Responses are plotted as −Δ net BRET, such that increasing values indicate increased cAMP. N = 3. Wild-type GαsL versus GαsL R280K: extra sum-of-squares F test, $F(4, 224) = 22.30$, **$P < 0.0001$.

***Curve Fits:***

*β2AR; GsL mutant; ΔGs/olf (N=3). pcDNA: $EC_{50}$ NA (linear fit), Top NA (linear fit), Slope -0.0008297 (-0.002994 to 0.001335); GsLWT: $EC_{50}$ 1.6e-9 (9.4e-10 to 2.9e-9), Top 0.11 (0.10 to 0.12); GsLR280H: $EC_{50}$ NA (linear fit), Top NA (linear fit), Slope: -5.299e-005 (-0.001248 to 0.001142).*

For all graphs, points were fitted to lines or sigmoidal curves, with curve bottom, $EC_{50}$ and top (maximum effect, $E_{max}$) unconstrained. Data are mean ± s.e.m. “N” denotes independent biological replicates.

**(E) Amino-acid similarity between AC2 and AC5 mapped onto the predicted Gs heterotrimer–binding interface of AC2.** Interface residues identified from the AlphaFold 3 complex were compared at aligned positions using BLOSUM62 substitution scores. Red indicates lower similarity between AC2 and AC5; residues outside the evaluated interface are shown in gray. This comparison highlights sequence differences at the proposed heterotrimer-contact surface that may contribute to cyclase isoform selectivity.

**(F) Summary model of receptor-dependent Gs signaling and adenylyl cyclase selectivity.** Canonical Gs-coupled receptors, exemplified by D1R and β2AR, promote Gαs–Gβγ dissociation, enabling activated Gαs to engage a broad range of membrane adenylyl cyclases. In contrast, NTSR1 stimulates Gs-dependent cAMP generation without detectable heterotrimer dissociation. NTSR1 promotes recruitment of both Gαs and Gβγ to AC2, but not AC5, and retains signaling through non-dissociable Gαs–Gβ tethered constructs, supporting effector activation by an associated heterotrimer. Structural modeling suggests that Gβγ reorientation exposes the canonical Gαs–AC interface while preserving αN-associated contacts. Functional screening identifies AC2, AC4, and AC7 as the cyclases that selectively potentiate NTSR1-mediated cAMP generation. Together with conservation of the predicted heterotrimer-contact surface within this group, these findings support a model in which group II cyclases (i.e., AC2, AC4, and AC7) are uniquely compatible among AC1–AC9 with the proposed heterotrimer-binding mode.

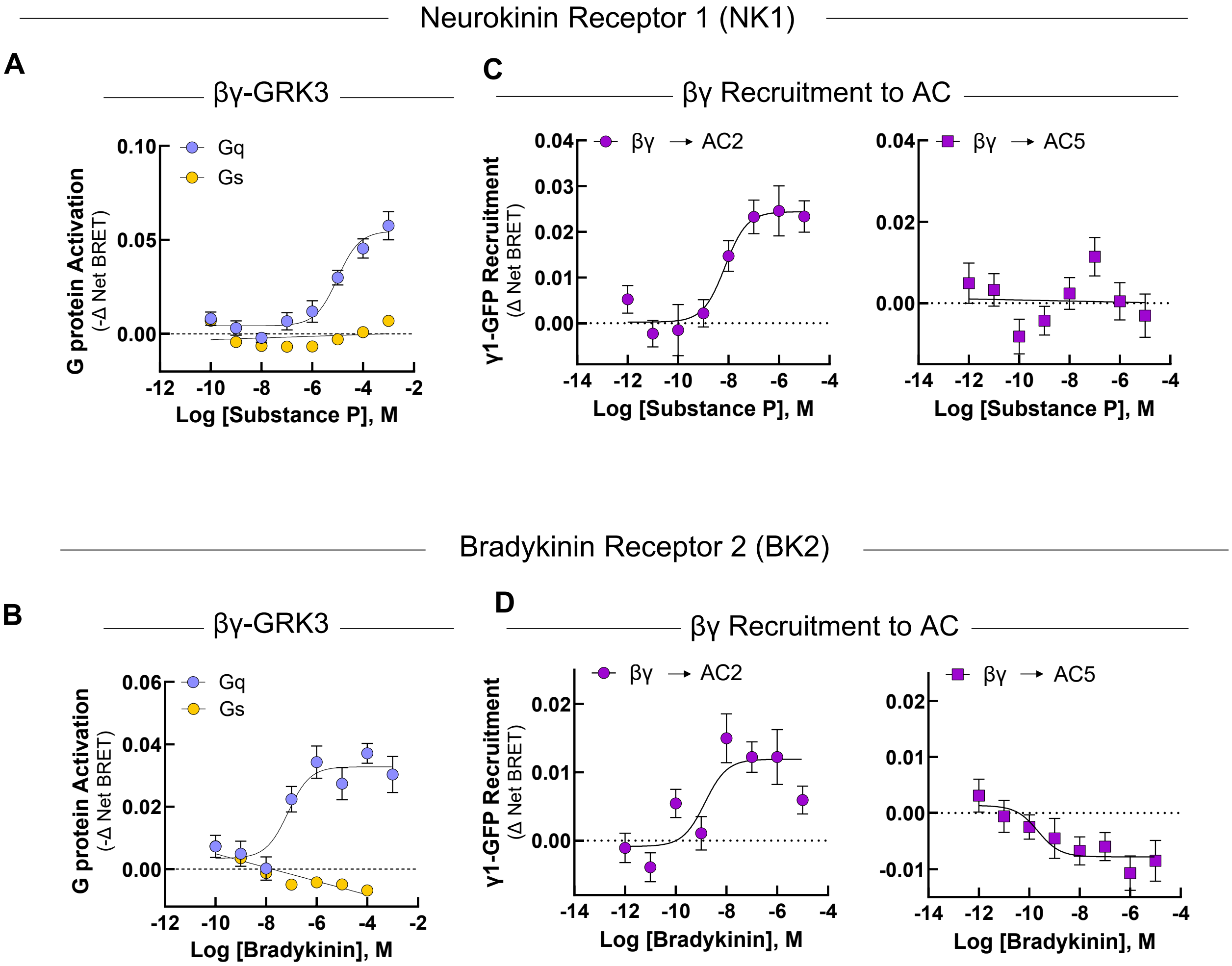


**Supplemental Figure 6. NK1 and BK2 promote Gβγ recruitment to AC2 without detectable Gs dissociation. Supporting Figure 5.**

**A-B) Dissociation-based masGRKct sensors function but not do detect NK1 or BK2 Gs activation.** In cells transiently expressing NK1 or BK2, ligand-induced activation of Gαq or Gαs was measured by Gβγ-masGRKct (N=4).

***Curve fits:***
*NK1; βγ-masGRK3ct (N=4). Gq: $EC_{50}$ 9.8e-6 (3.5e-6 to 2.7e-5), Top 0.055 (0.047 to 0.063); Gs: Linear fit, Slope 4.6e-4 (-9.1e-4 to 1.8e-3) Δ Net BRET / log10(M).*
*BK2; βγ-masGRK3ct (N=4). Gq: $EC_{50}$ 7.3e-8 (2.4e-8 to 2.3e-7), Top 0.033 (0.028 to 0.038); Gs: Linear fit, Slope -2.2e-3 (-3.4e-3 to -1.0e-3) Δ Net BRET / log10(M).*

**C-D) Receptor activation-induced Gβγ association with ACs.** In cells transiently expressing NK1 (N=5) or BK2 (N=6), ligand-induced Gγ-GFP2 recruitment to Rluc8-AC2 or Rluc8-AC5 was measured by BRET.

***Curve fits:***
*NK1; Gγ recruitment to AC2 (N=5). βγ → AC2: $EC_{50}$ 7.2e-9 (1.8e-9 to 2.8e-8), Top 0.024 (0.020 to 0.029).*
*NK1; Gγ recruitment to AC5 (N=5). βγ → AC5: Linear fit, Slope -1.3e-4 (-1.5e-3 to 1.2e-3) Δ Net BRET / log10(M).*
*BK2; Gγ recruitment to AC2 (N=6). βγ → AC2: $EC_{50}$ 1.4e-9 (6.2e-11 to 6.0e-9), Top 0.012 (8.9e-3 to 0.015).*
*BK2; Gγ recruitment to AC5 (N=6). βγ → AC5: $EC_{50}$ 2.2e-10 (1.0e-12 to 1.3e-7), Top -7.8e-3 (-0.012 to -4.8e-3).*

For all graphs, points were fitted to lines or sigmoidal curves, with curve bottom, $EC_{50}$ and top (maximum effect, $E_{max}$) unconstrained. Data are mean ± s.e.m. “N” denotes independent biological replicates.

| NTSR1 | NK1 | BK2 | CCK2 | H1 | ETB | GAL2 | NK2 | NK3 | OX1 |
| --- | --- | --- | --- | --- | --- | --- | --- | --- | --- |
| **FDA approved**<br>None | **FDA approved**<br>**NK1 antagonists***<br>Aprepitant<br>Chemo N/V prevention<br>Fosaprepitant<br>Chemo N/V prevention<br>Netupitant/palonosetron<br>Chemo N/V prevention<br>Fosnetupitant/palonosetron<br>Chemo N/V prevention<br>Rolapitant<br>Chemo N/V prevention<br>Tradipitant<br>Motion emesis prevention<br>Elinzanetant*<br>Menopausal hot flashes | **FDA approved**<br>**B2 antagonist**<br>Icatibant<br>HAE attacks | **FDA approved**<br>None | **FDA approved**<br>**H1 antagonists**<br>Alcaftadine Eye allergy<br>Azelastine Nasal allergy<br>Bepotastine Eye allergy<br>Brompheniramine Allergy<br>Carbinoxamine Allergy<br>Cetirizine Allergy<br>Chlorpheniramine Allergy<br>Clemastine Allergy<br>Cyproheptadine Allergy<br>Desloratadine Allergy<br>Dexchlorpheniramine Allergy<br>Dimenhydrinate Motion N/V<br>Diphenhydramine Allergy<br>Doxepin Insomnia<br>Doxylamine Insomnia<br>Epinastine Eye allergy<br>Fexofenadine Allergy<br>Hydroxyzine Anxiety/itch<br>Ketotifen Eye allergy<br>Levocetirizine Allergy<br>Loratadine Allergy<br>Meclizine Motion N/V<br>Olopatadine Eye allergy<br>Pheniramine Eye allergy<br>Promethazine Nausea<br>Triprolidine Allergy | **FDA approved**<br>**Dual ETA/ETB antagonists***<br>Bosentan<br>PAH<br>Macitentan<br>PAH<br>Macitentan/tadalafil<br>PAH<br>Aprocitentan<br>Hypertension | **FDA approved**<br>None | **FDA approved**<br>None | **FDA approved**<br>**NK3 antagonists***<br>Fezolinetant<br>Menopausal hot flashes<br>Elinzanetant*<br>Menopausal hot flashes | **FDA approved**<br>**Dual OX1/OX2 antagonists**<br>Suvorexant<br>Insomnia<br>Lemborexant<br>Insomnia<br>Daridorexant<br>Insomnia |
| **US trials**<br>**Targeted delivery / imaging**<br>**Phase I**<br>SKL35501 (therapy)<br>Solid tumors<br>SKL35502 (imaging)<br>Solid tumors | **US trials**<br>None identified | **US trials**<br>**B2 antagonist**<br>**Phase III**<br>Deucrictibant<br>HAE | **US trials**<br>**CCK1/CCK2 antagonist**<br>**Phase II**<br>Proglumide<br>Pancreatic cancer | **US trials**<br>**Phase III**<br>EPX-100 (clemizole)‡<br>Dravet / LGS<br>**Phase I/II**<br>*Planned*<br>Dexbrompheniramine§<br>High-grade glioma | **US trials**<br>**ETB agonist**<br>**Phase III**<br>Sovateltide<br>Ischemic stroke | **US trials**<br>None identified | **US trials**<br>**NK2 agonist**<br>**Phase I**<br>DTI-117<br>Neurogenic bowel† | **US trials**<br>None identified | **US trials**<br>**Dual OX1/OX2 antagonist**<br>**Phase III**<br>Suvorexant<br>Insomnia in opioid use disorder |

*At least 40 FDA-approved products target these receptors.*

**Supplemental Figure 7. FDA-approved agents and selected US clinical trials for compounds targeting candidate Gs heterotrimer activating receptors.** Supporting **Figure 5.** Purple headers identify receptors; cream panels list approved drugs, and yellow panels summarize selected trials by pharmacological class and phase. Small gray labels give representative, formulation-dependent uses or trial conditions, not exhaustive indication lists. Eligible trials have a listed US site and a status of Recruiting, Not yet recruiting, Enrolling by invitation, or Active, not recruiting. “Planned” indicates Not yet recruiting, not confirmed dosing. Trial entries include new uses of approved drugs. Sources: FDA and ClinicalTrials.gov; updated November 2026. Abbreviations: HAE, hereditary angioedema; PAH, pulmonary arterial hypertension; N/V, nausea/vomiting; LGS, Lennox–Gastaut syndrome. *Elinzanetant targets both NK1 and NK3. [1]H1 antihistamines include inverse agonists, although conventionally termed antagonists. ‡Clemizole has H1 activity, but its epilepsy development is based on 5-HT2 agonism. §Dexbrompheniramine has historical FDA-approved combination products; its use in glioma is investigational. †DTI-117 is being evaluated in healthy volunteers for development in neurogenic bowel dysfunction.

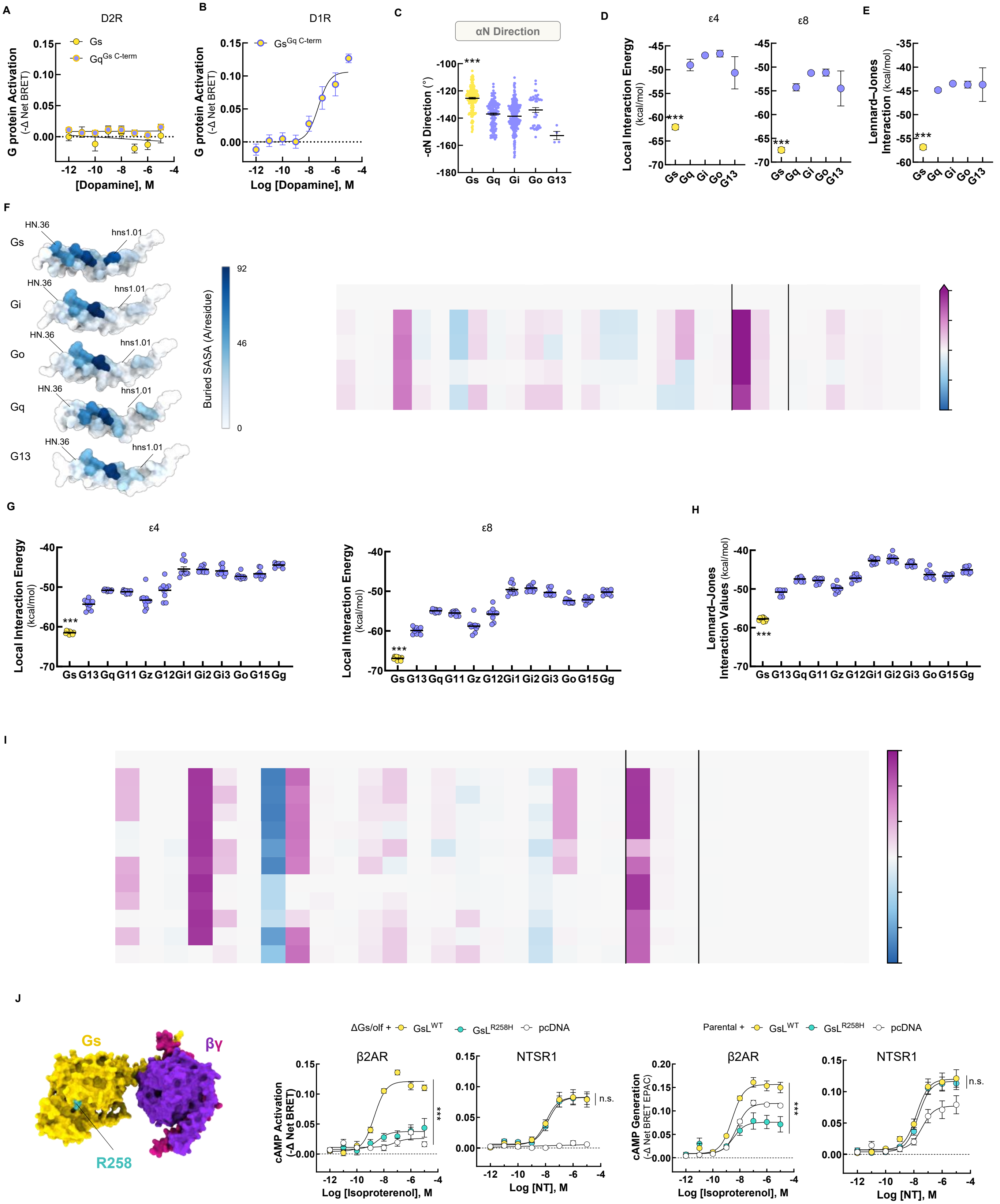


**Supplemental Figure 8. Gs-favored αN–Gβγ interface energetics and chimera specificity controls. Supporting Figure 6.**

**A) A Gq-Gs C-term chimeric G proteins detects Gs activation selectively.** In cells transiently expressing D2R, ligand-included Gs activation was measured via BRET based TRUPATH assay with WT Gs-Rluc8 and Gq-Gs C-term-Rluc8 (N=6).

**Curve Fits:**
*D2R; C-terminal chimeric G proteins (N=6). GqGs C-term: Linear fit, Slope 1.2e-4 (-1.2e-3 to 1.5e-3) −Δ Net BRET / log10(M); Gs: Linear fit, Slope -1.4e-3 (-4.1e-3 to 1.4e-3) −Δ Net BRET / log10(M).*

**B) A Gs-Gq C-term chimeric G proteins can still detect Gq activation for D1R.** In cells transiently expressing D1R, Gq activation was measured via BRET based TRUPATH assay with $\text{Gs-Gq}^{\text{C-term-Rluc8}}$ (N=5). *D1R; Gs–Gq C-terminal chimera (N=5).* $\text{Gs}^{\text{Gq C-term}}$: $EC_{50}$ 5.1e-8 (1.2e-8 to 1.9e-7), Top 0.11 (0.085 to 0.13).

**C) Gs displays smaller αN direction angles than the other G-protein families. αN-helix direction in receptor-bound structures, grouped by G-protein family.** Welch-corrected $t(377.0) = 16.34$,***$p<0.001$.

**D) Gs has the most favorable local interaction scores in observed structures.** Receptor-balanced N-terminal interaction scores calculated at solute dielectric constants $ε = 4$ and 8. One-way ANOVA $ε = 4$ $F(4, 470) = 10.43$, $ε = 8$ $F(4, 470) = 9.816$, ***$p<0.001$, followed by Tukey’s multiple comparisons. ***Gs vs each other G protein.

**E) Gs shows more favorable N-terminal packing in observed structures.** Lennard–Jones (LJ) interaction energies for the indicated G-protein families; more negative values indicate more favorable calculated interactions. The LJ term approximates van der Waals interaction energy as the balance between attractive dispersion and short-range atomic repulsion. This makes it sensitive to interfacial packing, favoring appropriate atomic contact distances and penalizing steric crowding. The LJ term stays constant when dielectric ε changes at fixed coordinates. The data suggest that, in the common modeled pose, the Gs fragment has a more favorable net van der Waals interaction with Gβγ than the other tested fragments. One-way ANOVA $F(4, 470) = 7.904$ ***$p<0.001$, followed by Tukey’s multiple comparisons. ***Gs vs each other G protein.

**F) Gs-favored packing differences concentrate at αN and the αN–β1 junction.** Left, receptor-balanced mean burial by Gβγ mapped onto representative Gα surfaces, with darker blue indicating greater buried surface area. Right, residue-level Gα–Gβ LJ differences relative to Gs, highlighting G.HN.36 and G.hns1.01. Letters indicate modal observed residues. Asterisks denote sequence heterogeneity, and *n* indicates the number of structures. One-way ANOVA $ε = 4$ $F (11, 108) = 2.114$, $ε = 8$ $F (11, 108) = 1.296$ ***$p<0.001$, followed by Tukey’s multiple comparisons. ***Gs vs each other G protein.

**G) Gs retains the most favorable local interaction scores on the common active heterotrimer backbone.** Interaction scores for the indicated Gα N-terminal sequences modeled on the same structural backbone at $ε = 4$ and 8. Points represent ten independent preparations per unique sequence. One-way ANOVA $F(11, 108) = 0.5217$**,** ***$p<0.001$, followed by Tukey’s multiple comparisons. ***Gs vs each other G protein.

**H) The Gs LJ advantage persists on the common active heterotrimer backbone.** N-terminal LJ interaction energies for the models in G.

**I) Active heterotrimer model highlight Gs-favored contributions at αN and the αN–β1 junction.** Residue-level Gα–Gβγ LJ differences relative to Gs, averaged across ten preparations per sequence. Letters indicate modeled residues.
For both heat maps, ΔLJ = comparator − Gs; red indicates less favorable and blue more favorable contributions than Gs.

**J) The determinants of Gs activation are different for β2AR and NTSR1.** ΔGs/olf (I) or their parental (J) cell lines transiently expressing NTSR1 or endogenous β2AR were supplemented with WT GαsL, GαsL R258H, or empty vector pcDNA. Ligand-induced cAMP generation was measured by EPAC BRET (N=3). ΔGs/olf $F(1, 89) = 25.23$, Parental $F (1, 90) = 49.08$, ***$p<0.0001$.

**Curve Fits:**
*NTSR1; GsL R258H; parental (N=3). pcDNA: $EC_{50}$ 3.7e-8 (1.2e-8 to 1.1e-7), Top 0.077 (0.065 to 0.090); GsLWT: $EC_{50}$ 1.5e-8 (7.4e-9 to 3.2e- 8), Top 0.12 (0.11 to 0.13); GsLR258H: $EC_{50}$ 2.0e-8 (1.2e-8 to 3.3e-8), Top 0.12 (0.11 to 0.13).*
*β2AR; GsL mutant; ΔGs/olf (N=3). pcDNA: $EC_{50}$ 6.0e-8 (7.9e-10 to 9.7e-7), Top 0.026 (0.017 to 0.036); GsLWT: $EC_{50}$ 2.0e-9 (1.3e-9 to 3.0e-9), Top 0.12 (0.11 to 0.13); GsLR258H: $EC_{50}$ 3.6e-9 (1.9e-10 to 2.6e-7), Top 0.037 (0.028 to 0.050).*

*NTSR1; GsL mutant; ΔGs/olf (N=3). pcDNA: Linear fit, Slope 0.0005763 (-0.0002522 to 0.001405); GsLWT: $EC_{50}$ 1.1e-8 (4.3e-9 to 2.8e-8), Top 0.083 (0.072 to 0.093); GsLR258H: $EC_{50}$ 1.5e-8 (7.7e-9 to 3.1e-8), Top 0.082 (0.074 to 0.091)*
*β2AR; GsL R258H; parental (N=3). pcDNA: $EC_{50}$ 5.7e-9 (3.3e-9 to 9.6e-9), Top 0.12 (0.11 to 0.12); GsLWT: $EC_{50}$ 2.7e-9 (1.8e-9 to 4.0e-9), Top 0.16 (0.15 to 0.16); GsLR258H: $EC_{50}$ 3.3e-9 (1.3e-9 to 8.0e-9), Top 0.076 (0.068 to 0.084).*

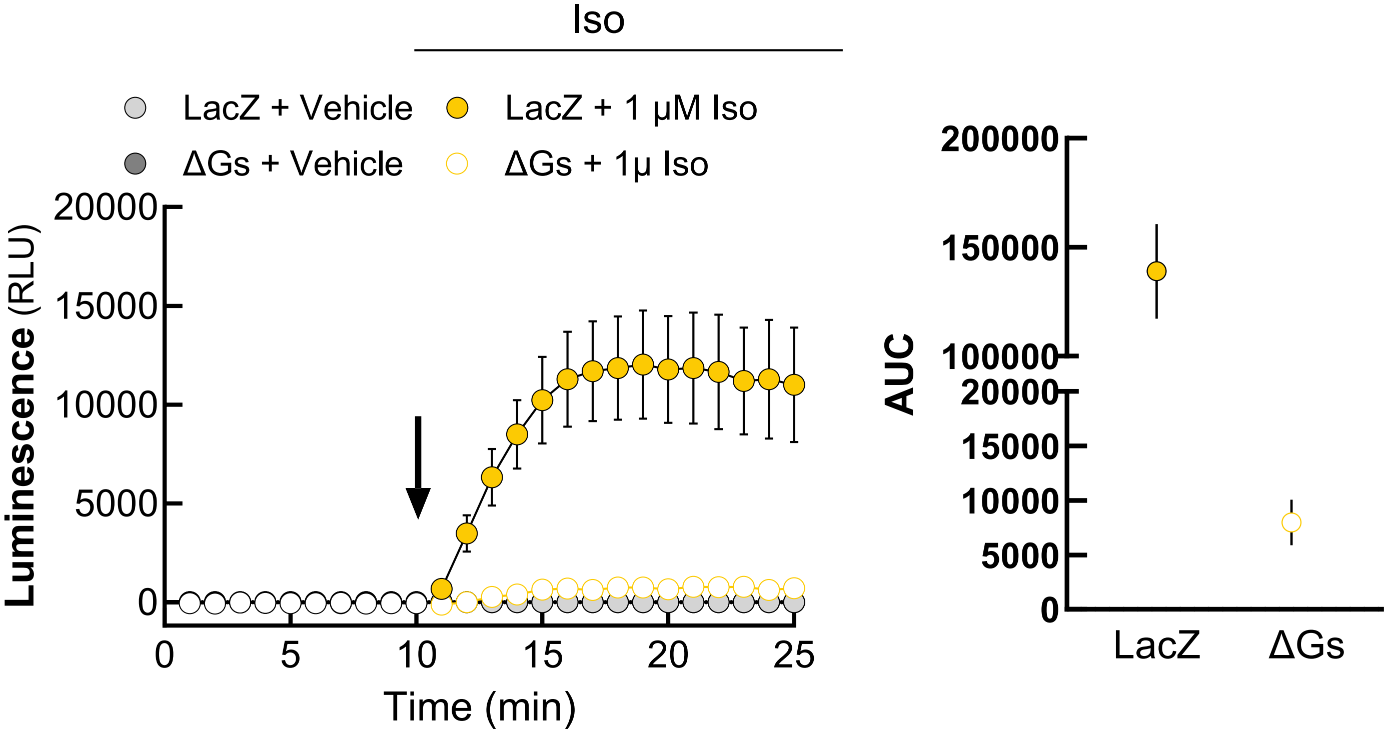


**Supplemental Figure 9. β2AR cAMP generation in primary cortical neurons is Gs-dependent. Supporting Figure 7.**

Ligand-stimulated β2AR cAMP generation was measured by GloSensor over time in Cas9 expressing cortical neurons that had been virally infected with either LacZ control or guides for GNAS ablation. Time course presented as mean ± s.e.m. The companion plot shows area-under-the-curve (AUC) summaries as means with 95% CI. N=cultures derived from 3 mice.

### Supplementary Table 1. Curve parameters and statistical comparisons presented in Figure 1.

| Fig | Panel | Description | N | Condition | Parameter | Mean (95% CI) | Units |
|---|---|---|---|---|---|---|---|
| **1** | **A** | Gs activity agreement | NA | Literature comparison schematic. | | | |
| **1** | **B** | Secondary coupling frequency | NA | Categorical literature summary.Displayed source conditions: G15, Gi/o, G12/13, Gs. | | | |
| **1** | **C** | G-protein activation across assays | NA | Categorical assay comparison. | | | |
| **1** | **D** | NTSR1; TRUPATH | 3–4 | Gs | $EC_{50}$ | NA (linear fit) | M |
| | | | | | Top | NA (linear fit) | −Δ Net BRET |
| | | | | | Slope | 2.2e-3 (-3.2e-3 to 7.5e-3) | −Δ Net BRET / log10(M) |
| | | NTSR1; βγ-masGRK3ct | 5 | Gs | $EC_{50}$ | NA (linear fit) | M |
| | | | | | Top | NA (linear fit) | Δ Net BRET |
| | | | | | Slope | -1.3e-3 (-2.2e-3 to -4.4e-4) | Δ Net BRET / log10(M) |
| | | NTSR1; NanoBiT | 4 | GsL | $EC_{50}$ | NA (linear fit) | M |
| | | | | | Top<br>Slope | NA (linear fit)<br>101.8 (-182.7 to 220.2) | −Δ Luminescence |
| | | NTSR1; TGFα shedding | 3 | Gs | $EC_{50}$ | 3.0e-8 (1.4e-8 to 6.4e-8) | M |
| | | | | | Top | 17 (15 to 19) | Standardized TGFα shedding |
| | | NTSR1; MiniG recruitment | 3 | Mini Gs | $EC_{50}$ | 1.6e-8 (1.1e-8 to 2.2e-8) | M |
| | | | | | Top | 0.021 (0.020 to 0.022) | Δ Net BRET |
| **1** | **E** | NTSR1; TRUPATH | 3–4 | Gq | $EC_{50}$ | 7.1e-8 (4.9e-8 to 1.0e-7) | M |
| | | | | | Top | 0.19 (0.18 to 0.20) | −Δ Net BRET |
| | | | | Gs (Long) | $EC_{50}$ | NA (linear fit) | M |
| | | | | | Top | NA (linear fit) | −Δ Net BRET |
| | | | | | Slope | 2.5e-3 (-5.8e-4 to 5.6e-3) | −Δ Net BRET / log10(M) |
| | | | | Gs (Short) | $EC_{50}$ | NA (linear fit) | M |
| | | | | | Top | NA (linear fit) | −Δ Net BRET |
| | | | | | Slope | 3.2e-4 (-7.5e-3 to 8.1e-3) | −Δ Net BRET / log10(M) |
| | | D1R; TRUPATH | 3 | Gs (Short) | $EC_{50}$ | 4.9e-7 (2.2e-7 to 1.9e-6) | M |
| | | | | | Top | 0.25 (0.22 to 0.30) | −Δ Net BRET |
| | | | | Gs (Long) | $EC_{50}$ | 3.3e-7 (7.6e-8 to 1.1e-5) | M |
| | | | | | Top | 0.20 (0.16 to 0.29) | −Δ Net BRET |
| | | β2AR; TRUPATH | 3 | Gs (Long) | $EC_{50}$ | 5.8e-8 (1.7e-8 to 3.5e-7) | M |
| | | | | | Top | 0.13 (0.11 to 0.17) | −Δ Net BRET |
| | | | | Gs (Short) | $EC_{50}$ | 5.6e-8 (2.4e-8 to 1.7e-7) | M |
| | | | | | Top | 0.18 (0.16 to 0.21) | −Δ Net BRET |
| **1** | **F** | NTSR1; Gs (Short); βγ isoforms | 3 | γ1β3 | $EC_{50}$ | NA (linear fit) | M |
| | | | | | Top | NA (linear fit) | −Δ Net BRET |
| | | | | | Slope | 5.9e-3 (-3.5e-3 to 0.015) | −Δ Net BRET / log10(M) |
| | | | | γ9β3 | $EC_{50}$ | NA (linear fit) | M |
| | | | | | Top | NA (linear fit) | −Δ Net BRET |
| | | | | | Slope | 2.4e-3 (-5.6e-3 to 0.010) | −Δ Net BRET / log10(M) |
| | | | | γ8β1 | $EC_{50}$ | NA (linear fit) | M |
| | | | | | Top | NA (linear fit) | −Δ Net BRET |
| | | | | | Slope | 4.3e-3 (-6.6e-3 to 0.015) | −Δ Net BRET / log10(M) |
| | | | | γ8β3 | $EC_{50}$ | NA (linear fit) | M |

| Fig | Panel | Description | N | Condition | Parameter | Mean (95% CI) | Units |
|---|---|---|---|---|---|---|---|
| | | | | | Top | NA (linear fit) | −Δ Net BRET |
| | | | | | Slope | 8.2e-6 (-9.8e-3 to 9.8e-3) | −Δ Net BRET / log10(M) |
| | | | | γ1β1 | $EC_{50}$ | NA (linear fit) | M |
| | | | | | Top | NA (linear fit) | −Δ Net BRET |
| | | | | | Slope | -9.3e-3 (-0.019 to 1.3e-4) | −Δ Net BRET / log10(M) |
| | | | | γ9β1 | $EC_{50}$ | NA (linear fit) | M |
| | | | | | Top | NA (linear fit) | −Δ Net BRET |
| | | | | | Slope | 3.0e-4 (-0.016 to 0.017) | −Δ Net BRET / log10(M) |
| | | NTSR1; Gs (Long); βγ isoforms | 3 | γ8β1 | $EC_{50}$ | NA (linear fit) | M |
| | | | | | Top | NA (linear fit) | −Δ Net BRET |
| | | | | | Slope | -4.3e-3 (-8.9e-3 to 2.4e-4) | −Δ Net BRET / log10(M) |
| | | | | γ1β3 | $EC_{50}$ | NA (linear fit) | M |
| | | | | | Top | NA (linear fit) | −Δ Net BRET |
| | | | | | Slope | -6.7e-3 (-0.015 to 1.6e-3) | −Δ Net BRET / log10(M) |
| | | | | γ9β1 | $EC_{50}$ | NA (linear fit) | M |
| | | | | | Top | NA (linear fit) | −Δ Net BRET |
| | | | | | Slope | -1.2e-3 (-9.7e-3 to 7.2e-3) | −Δ Net BRET / log10(M) |
| | | | | γ9β3 | $EC_{50}$ | NA (linear fit) | M |
| | | | | | Top | NA (linear fit) | −Δ Net BRET |
| | | | | | Slope | -5.6e-3 (-0.016 to 4.9e-3) | −Δ Net BRET / log10(M) |
| | | | | γ8β3 | $EC_{50}$ | NA (linear fit) | M |
| | | | | | Top | NA (linear fit) | −Δ Net BRET |
| | | | | | Slope | -3.1e-4 (-5.4e-3 to 4.8e-3) | −Δ Net BRET / log10(M) |
| | | | | γ1β1 | $EC_{50}$ | NA (linear fit) | M |
| | | | | | Top | NA (linear fit) | −Δ Net BRET |
| | | | | | Slope | -1.6e-3 (-0.011 to 7.8e-3) | −Δ Net BRET / log10(M) |
| **1** | **G** | NTSR1; βγ-masGRK3ct | 5 | Gq | $EC_{50}$ | 1.5e-9 (4.5e-10 to 5.0e-9) | M |
| | | | | | Top | 0.026 (0.021 to 0.031) | Δ Net BRET |
| | | | | Gs | $EC_{50}$ | NA (linear fit) | M |
| | | | | | Top | NA (linear fit) | Δ Net BRET |
| | | | | | Slope | -1.3e-3 (-2.2e-3 to -4.4e-4) | Δ Net BRET / log10(M) |
| | | | | Model comparison. Gq: saved extra sum-of-squares F test, Line vs Sigmoidal dose-response; F(1, 158)=10; P=0.0015. Preferred model: Sigmoidal dose-response. | | | |
| | | | | Model comparison. Gs: saved extra sum-of-squares F test, Line vs Sigmoidal dose-response; F(1, 159)=11; P=0.0009. Preferred model: Sigmoidal dose-response. | | | |
| | | D1R; βγ-masGRK3ct | 3 | Gs | $EC_{50}$ | 7.6e-9 (8.7e-10 to 5.3e-8) | M |
| | | | | | Top | 0.018 (0.014 to 0.022) | Δ Net BRET |
| **1** | **H** | NTSR1; NanoBiT | 4 | GsL | $EC_{50}$ | NA (linear fit) | M |
| | | | | | Top<br>Slope | NA (linear fit)<br>101.8 (-182.7 to 220.2) | −Δ Luminescence |
| | | | | Gq | $EC_{50}$ | 1.7e-9 (1.5e-10 to 1.1e-8) | M |
| | | | | | Top | 1.9e4 (1.5e4 to 2.4e4) | −Δ Luminescence |
| | | D1R; NanoBiT | 4 | Gs | $EC_{50}$ | 1.1e-7 (3.5e-8 to 3.6e-7) | M |
| | | | | | Top | 1.0e4 (7.9e3 to 1.2e4) | −Δ Luminescence |

| Fig | Panel | Description | N | Condition | Parameter | Mean (95% CI) | Units |
| --- | --- | --- | --- | --- | --- | --- | --- |
| **1** | **I** | NTSR1; TGFα shedding | 3 | Gs | $EC_{50}$ | 3.0e-8 (1.4e-8 to 6.4e-8) | M |
| | | | | | Top | 17 (15 to 19) | Standardized TGFα shedding |
| | | | | Gq | $EC_{50}$ | 1.9e-9 (8.9e-10 to 4.7e-9) | M |
| | | | | | Top | 17 (15 to 18) | Standardized TGFα shedding |
| | | D2R; TGFα shedding | 3 | Go | $EC_{50}$ | 4.9e-9 (2.5e-9 to 8.9e-9) | M |
| | | | | | Top | 16 (14 to 18) | Standardized TGFα shedding |
| | | | | Gs | $EC_{50}$ | NA (linear fit) | M |
| | | | | | Top | NA (linear fit) | Standardized TGFα shedding |
| | | | | | Slope | 0.26 (-0.053 to 0.58) | Standardized TGFα shedding / log10(M) |
| **1** | **J** | NTSR1; MiniG recruitment | 3 | Mini Gs | $EC_{50}$ | 1.6e-8 (6.4e-9 to 4.0e-8) | M |
| | | | | | Top | 0.021 (0.018 to 0.023) | Δ Net BRET |
| | | | | Mini Gq | $EC_{50}$ | 8.1e-9 (7.5e-9 to 8.7e-9) | M |
| | | | | | Top | 0.22 (0.22 to 0.22) | Δ Net BRET |
| | | D2R; MiniG recruitment | 3 | Mini Gs | $EC_{50}$ | NA (linear fit) | M |
| | | | | | Top | NA (linear fit) | Δ Net BRET |
| | | | | | Slope | 3.3e-4 (6.4e-5 to 6.0e-4) | Δ Net BRET / log10(M) |
| | | | | Mini Gi1 | $EC_{50}$ | 1.0e-7 (7.8e-8 to 1.4e-7) | M |
| | | | | | Top | 0.14 (0.14 to 0.15) | Δ Net BRET |
| | | | | Model comparison. Mini Gi1: saved extra sum-of-squares F test, Sigmoidal dose-response vs Line; F(0, 142)=ND; P=ND. Preferred model: Sigmoidal dose-response. | | | |
| | | | | Model comparison. Mini Gs: saved extra sum-of-squares F test, Sigmoidal dose-response vs Line; F(0, 140)=ND; P=ND. Preferred model: Line. | | | |

### Supplementary Table 2. Curve parameters and statistical comparisons presented in Figure 2.

| Fig | Panel | Description | N | Condition | Parameter | Mean (95% CI) | Units |
|---|---|---|---|---|---|---|---|
| **2** | **A** | EPAC illustration / illustrative curve | NA | Illustrative assay response. | | | |
| **2** | **A** | Endogenous β2AR; EPAC | 3 | Endogenous β2AR | $EC_{50}$ | 7.3e-9 (5.2e-9 to 1.0e-8) | M |
| | | | | | Top | 0.082 (0.079 to 0.085) | −Δ Net BRET |
| | | D1R; EPAC | 3 | + D1R | $EC_{50}$ | 3.3e-10 (2.0e-10 to 5.3e-10) | M |
| | | | | | Top | 0.15 (0.14 to 0.16) | −Δ Net BRET |
| | | NTSR1; EPAC | 3 | + NTSR1 | $EC_{50}$ | 3.4e-8 (2.2e-8 to 5.1e-8) | M |
| | | | | | Top | 0.066 (0.062 to 0.071) | −Δ Net BRET |
| | | | | − NTSR1 | $EC_{50}$ | NA (linear fit) | M |
| | | | | | Top | NA (linear fit) | −Δ Net BRET |
| | | | | | Slope | 8.4e-4 (2.2e-4 to 1.5e-3) | −Δ Net BRET / log10(M) |
| **2** | **B-C** | NTSR1; Gα isoform screen | 9 | pcDNA | $EC_{50}$ | 1.7e-8 (1.2e-8 to 2.5e-8) | M |
| | | | | | Top | 0.079 (0.075 to 0.084) | −Δ Net BRET |
| | | | 3 | GsL | $EC_{50}$ | 7.0e-9 (5.2e-9 to 9.2e-9) | M |
| | | | | | Top | 0.16 (0.15 to 0.17) | −Δ Net BRET |
| | | | | GsS | $EC_{50}$ | 9.9e-9 (7.5e-9 to 1.3e-8) | M |
| | | | | | Top | 0.17 (0.16 to 0.17) | −Δ Net BRET |
| | | | | Gi1 | $EC_{50}$ | 3.3e-8 (5.4e-9 to 1.7e-7) | M |
| | | | | | Top | 0.032 (0.024 to 0.041) | −Δ Net BRET |
| | | | | Gq | $EC_{50}$ | 1.6e-8 (6.5e-10 to 9.8e-8) | M |
| | | | | | Top | 0.027 (0.020 to 0.035) | −Δ Net BRET |
| | | | | GoA | $EC_{50}$ | 2.2e-8 (1.1e-9 to 1.7e-7) | M |
| | | | | | Top | 0.023 (0.016 to 0.031) | −Δ Net BRET |
| | | | | Gg | $EC_{50}$ | 1.1e-8 (4.9e-9 to 2.4e-8) | M |
| | | | | | Top | 0.066 (0.058 to 0.073) | −Δ Net BRET |
| | | | | G11 | $EC_{50}$ | NA (linear fit) | M |
| | | | | | Top | NA (linear fit) | −Δ Net BRET |
| | | | | | Slope | -3.7e-4 (-3.1e-3 to 2.4e-3) | −Δ Net BRET / log10(M) |
| | | | | G12 | $EC_{50}$ | 2.6e-8 (5.8e-9 to 1.1e-7) | M |
| | | | | | Top | 0.039 (0.031 to 0.048) | −Δ Net BRET |
| | | | | G13 | $EC_{50}$ | 5.6e-8 (4.8e-9 to 7.5e-7) | M |
| | | | | | Top | 0.023 (0.015 to 0.032) | −Δ Net BRET |
| | | | | G15 | $EC_{50}$ | 1.8e-8 (4.7e-10 to 6.2e-7) | M |
| | | | | | Top | 0.022 (0.014 to 0.033) | −Δ Net BRET |
| | | | | Gi2 | $EC_{50}$ | 4.4e-4 (ND to ND) † | M |
| | | | | | Top | 0.34 (ND to ND) † | −Δ Net BRET |
| | | | | Gi3 | $EC_{50}$ | NA (linear fit) | M |
| | | | | | Top | NA (linear fit) | −Δ Net BRET |
| | | | | | Slope | 1.7e-3 (1.0e-3 to 2.4e-3) | −Δ Net BRET / log10(M) |
| | | | | GoB | $EC_{50}$ | 5.4e-4 (ND to ND) † | M |
| | | | | | Top | 0.41 (ND to ND) † | −Δ Net BRET |
| | | | | Gz | $EC_{50}$ | NA (linear fit) | M |
| | | | | | Top | NA (linear fit) | −Δ Net BRET |
| | | | | | Slope | 3.2e-3 (2.3e-3 to 4.2e-3) | −Δ Net BRET / log10(M) |
| | | | 3; pcDNA 9 | Model comparison. Saved global analysis: saved extra sum-of-squares F test, Straight line vs Sigmoidal dose-response; $F(1, 761)=4.1e2$; $P<0.0001$. Preferred model: Sigmoidal dose-response. | | | |
| | | NTSR1; maximal cAMP relative to pcDNA | 3 | Gq | Mean | 0.31 (0.044 to 0.58) | Fold pcDNA |
| | | | | G11 | Mean | 0.028 (-0.24 to 0.30) | Fold pcDNA |
| | | | | G15 | Mean | 0.21 (-0.027 to 0.45) | Fold pcDNA |

| Fig | Panel | Description | N | Condition | Parameter | Mean (95% CI) | Units |
|---|---|---|---|---|---|---|---|
| | | | | Gi1 | Mean | 0.43 (0.28 to 0.59) | Fold pcDNA |
| | | | | Gi2 | Mean | 0.13 (0.019 to 0.24) | Fold pcDNA |
| | | | | Gi3 | Mean | 0.13 (0.065 to 0.19) | Fold pcDNA |
| | | | | GoA | Mean | 0.29 (0.17 to 0.41) | Fold pcDNA |
| | | | | GoB | Mean | 0.13 (0.063 to 0.19) | Fold pcDNA |
| | | | | Gz | Mean | 0.26 (0.12 to 0.40) | Fold pcDNA |
| | | | | Gg | Mean | 0.88 (0.66 to 1.1) | Fold pcDNA |
| | | | | GsS | Mean | 2.1 (1.8 to 2.4) | Fold pcDNA |
| | | | | GsL | Mean | 2.0 (1.8 to 2.3) | Fold pcDNA |
| | | | | G12 | Mean | 0.55 (0.48 to 0.61) | Fold pcDNA |
| | | | | G13 | Mean | 0.32 (0.21 to 0.44) | Fold pcDNA |
| | | | 3; pcDNA 9 | One-way ANOVA; F(14, 84)=76; P<0.0001, followed by Dunnett multiple-comparison adjustment; pcDNA vs each G protein. | | | |
| **2** | **D** | NTSR1; parental vs ΔGq/11/s/olf/12/13 | 3 | Parental | $EC_{50}$ | 1.8e-8 (1.0e-8 to 3.2e-8) | M |
| | | | | | Top | 0.12 (0.11 to 0.13) | −Δ Net BRET |
| | | | | ΔGq/11/s/olf/12/13 | $EC_{50}$ | NA (linear fit) | M |
| | | | | | Top | NA (linear fit) | −Δ Net BRET |
| | | | | | Slope | -0.0002399 (-0.001193 to 0.0007136) | |
| | | NTSR1; parental vs ΔGq/11 | 3 | Parental | $EC_{50}$ | 4.4e-8 (3.2e-8 to 5.9e-8) | M |
| | | | | | Top | 0.13 (0.12 to 0.13) | −Δ Net BRET |
| | | | | ΔGq/11 | $EC_{50}$ | 3.3e-8 (2.5e-8 to 4.3e-8) | M |
| | | | | | Top | 0.14 (0.13 to 0.15) | −Δ Net BRET |
| | | NTSR1; parental vs ΔGs/olf | 3 | Parental | $EC_{50}$ | 3.2e-8 (2.1e-8 to 4.9e-8) | M |
| | | | | | Top | 0.11 (0.10 to 0.12) | −Δ Net BRET |
| | | | | ΔGs/olf | $EC_{50}$ | NA (linear fit) | M |
| | | | | | Top | NA (linear fit) | −Δ Net BRET |
| | | | | | Slope | 0.0007730 (-0.001186 to 0.002732) | |
| **2** | **E** | NTSR1; ΔGq/11/s/olf/12/13 rescue by Gq | 4 | + pcDNA | $EC_{50}$ | NA (linear fit) | M |
| | | | | | Top | NA (linear fit) | −Δ Net BRET |
| | | | | | Slope | 9.8e-4 (3.5e-5 to 1.9e-3) | −Δ Net BRET / log10(M) |
| | | | | +Gq | $EC_{50}$ | NA (linear fit) | M |
| | | | | | Top | NA (linear fit) | −Δ Net BRET |
| | | | | | Slope | 9.2e-4 (-4.2e-4 to 2.3e-3) | −Δ Net BRET / log10(M) |
| | | NTSR1; ΔGq/11/s/olf/12/13 rescue by Gs | 4 | + pcDNA | $EC_{50}$ | NA (linear fit) | M |
| | | | | | Top | NA (linear fit) | −Δ Net BRET |
| | | | | | Slope | 9.8e-4 (3.5e-5 to 1.9e-3) | −Δ Net BRET / log10(M) |
| | | | | + GsS | $EC_{50}$ | 2.1e-8 (9.1e-9 to 5.3e-8) | M |
| | | | | | Top | 0.065 (0.056 to 0.074) | −Δ Net BRET |
| | | | | + GsL | $EC_{50}$ | 1.7e-8 (1.0e-8 to 2.8e-8) | M |
| | | | | | Top | 0.078 (0.072 to 0.084) | −Δ Net BRET |
| **2** | **F** | NTSR1; TRUPATH-tagged Gs rescue | 6 | + pcDNA | $EC_{50}$ | NA (linear fit) | M |
| | | | | | Top | NA (linear fit) | −Δ Net BRET |
| | | | | | Slope | 5.1e-4 (-4.6e-4 to 1.5e-3) | −Δ Net BRET / log10(M) |
| | | | | + TRUPATH GsS-Rluc8 | $EC_{50}$ | 3.2e-8 (8.8e-9 to 1.2e-7) | M |
| | | | | | Top | 0.015 (0.012 to 0.019) | −Δ Net BRET |
| | | | | + TRUPATH GsL-Rluc8 | $EC_{50}$ | 2.5e-8 (1.4e-8 to 4.3e-8) | M |
| | | | | | Top | 0.037 (0.034 to 0.041) | −Δ Net BRET |

| Fig | Panel | Description | N | Condition | Parameter | Mean (95% CI) | Units |
|---|---|---|---|---|---|---|---|
| **2** | **G** | NTSR1; GsL G226A rescue | 4 | + pcDNA | $EC_{50}$ | NA (linear fit) | M |
| | | | | | Top | NA (linear fit) | −Δ Net BRET |
| | | | | | Slope | 1.0e-3 (4.2e-5 to 2.0e-3) | −Δ Net BRET / log10(M) |
| | | | | + $GsL^{G226A}$ (GTP activation deficient) | $EC_{50}$ | NA (linear fit) | M |
| | | | | | Top | NA (linear fit) | −Δ Net BRET |
| | | | | | Slope | 2.6e-3 (1.7e-3 to 3.6e-3) | −Δ Net BRET / log10(M) |
| | | | | + $GsL^{WT}$ | $EC_{50}$ | 1.5e-8 (9.5e-9 to 2.5e-8) | M |
| | | | | | Top | 0.10 (0.095 to 0.11) | −Δ Net BRET |
| | | | | Model comparison (top) by extra sum-of-squares F test GsL WT vs pcDNA (1, 90) = 140.8, F test GsL G226A vs pcDNA (1, 90) = 50.66 ***p<0.0001 | | | |
| **2** | **H** | Endogenous β2AR; BP2 inhibition | 3 | + pcDNA | $EC_{50}$ | 5.7e-9 (4.3e-9 to 7.3e-9) | M |
| | | | | | Top | 0.085 (0.082 to 0.088) | −Δ Net BRET |
| | | | | + BP2 W11A (inactive ctrl) | $EC_{50}$ | 6.2e-9 (4.7e-9 to 8.3e-9) | M |
| | | | | | Top | 0.089 (0.085 to 0.092) | −Δ Net BRET |
| | | | | + BP2 | $EC_{50}$ | 4.8e-9 (1.3e-9 to 1.5e-8) | M |
| | | | | | Top | 0.026 (0.022 to 0.029) | −Δ Net BRET |
| | | | | Model comparison (top) by extra sum-of-squares F test β2AR (1, 90)=1.1e2; P<0.0001. | | | |
| | | NTSR1; BP2 inhibition | 3 | + pcDNA | $EC_{50}$ | 2.8e-8 (1.8e-8 to 4.3e-8) | M |
| | | | | | Top | 0.090 (0.084 to 0.097) | −Δ Net BRET |
| | | | | + BP2 | $EC_{50}$ | 3.4e-8 (7.6e-9 to 1.4e-7) | M |
| | | | | | Top | 0.013 (0.010 to 0.016) | −Δ Net BRET |
| | | | | + BP2 W11A (inactive ctrl) | $EC_{50}$ | 2.5e-8 (1.6e-8 to 3.7e-8) | M |
| | | | | | Top | 0.085 (0.080 to 0.091) | −Δ Net BRET |
| | | | | Model comparison (top) by extra sum-of-squares F test NTSR1 (1, 90)=10; P<0.0001. | | | |
| **2** | **I** | GloSensor assay illustration | NA | Illustration. | | | |
| **2** | **J** | Endogenous β2AR; GloSensor | 6 | Endogenous β2AR | $EC_{50}$ | 2.0e-8 (8.0e-9 to 5.3e-8) | M |
| | | | | | Top | 3.3e4 (2.9e4 to 3.7e4) | Δ Luminescence |
| | | D1R; GloSensor | 6 | − D1R | $EC_{50}$ | 6.5e-8 (3.6e-9 to 4.6e-7) | M |
| | | | | | Top | 8.0e2 (5.5e2 to 1.2e3) | Δ Luminescence |
| | | | | + D1R | $EC_{50}$ | 1.0e-10 (4.1e-11 to 2.5e-10) | M |
| | | | | | Top | 8.7e4 (7.8e4 to 9.7e4) | Δ Luminescence |
| | | NTSR1; GloSensor | 6 | − NTSR1 | $EC_{50}$ | 3.8e-9 (1.1e-10 to 4.1e-8) | M |
| | | | | | Top | 2.3e2 (1.9e2 to 2.8e2) | Δ Luminescence |
| | | | | + NTSR1 | $EC_{50}$ | 1.1e-8 (4.0e-9 to 2.7e-8) | M |
| | | | | | Top | 1.2e4 (1.0e4 to 1.4e4) | Δ Luminescence |
| **2** | **K** | NTSR1; GsL / BP2; GloSensor | 6 | + pcDNA | $EC_{50}$ | 1.3e-8 (5.3e-9 to 3.1e-8) | M |
| | | | | | Top | 9.9e3 (8.6e3 to 1.1e4) | Δ Luminescence |
| | | | | + GsL | $EC_{50}$ | 4.9e-9 (2.5e-9 to 8.8e-9) | M |
| | | | | | Top | 2.1e4 (2.0e4 to 2.3e4) | Δ Luminescence |
| | | | | + BP2 | $EC_{50}$ | 5.0e-8 (1.0e-8 to 2.2e-7) | M |
| | | | | | Top | 6.8e2 (5.5e2 to 8.3e2) | Δ Luminescence |
| | | | | Model comparison (top) by extra sum-of-squares F test GsL vs pcDNA (2, 423)=88; BP2 vs pcDNA (2, 423)=6.4; P<0.0001. | | | |

### Supplementary Table 3. Curve parameters and statistical comparisons presented in Figure 3.

| Fig | Panel | Description | N | Condition | Parameter | Mean (95% CI) | Units |
|---|---|---|---|---|---|---|---|
| **3** | **A** | Cyclase regulation by G proteins | NA | Categorical literature summary; $EC_{50}$ and Top are NA. | | | |
| **3** | **B** | Adenylyl cyclase sequence similarity | NA | Cyclase sequence comparison: AC1, AC3, AC8, AC2, AC4, AC7, AC5, AC6, AC9. | | | |
| **3** | **C** | NTSR1; AC1 overexpression | 3 | pcDNA | $EC_{50}$ | 1.4e-8 (1.0e-8 to 2.0e-8) | M |
| | | | | | Top | 0.075 (0.071 to 0.078) | −Δ Net BRET |
| | | | | AC1 | $EC_{50}$ | 3.3e-8 (1.1e-8 to 8.7e-8) | M |
| | | | | | Top | 0.048 (0.043 to 0.053) | −Δ Net BRET |
| | | NTSR1; AC2 overexpression | 6 | pcDNA | $EC_{50}$ | 2.731e-008 (1.235e-008 to 6.099e-008) | M |
| | | | | | Top | 0.0572 (0.05091 to 0.06389) | −Δ Net BRET |
| | | | | AC2 | $EC_{50}$ | 2.365e-009 (1.300e-009 to 4.453e-009) | M |
| | | | | | Top | 0.165 (0.155 to 0.176) | −Δ Net BRET |
| | | NTSR1; AC3 overexpression | 3 | pcDNA | $EC_{50}$ | 1.4e-8 (1.0e-8 to 2.0e-8) | M |
| | | | | | Top | 0.075 (0.071 to 0.078) | −Δ Net BRET |
| | | | | AC3 | $EC_{50}$ | 1.2e-8 (5.8e-9 to 2.4e-8) | M |
| | | | | | Top | 0.059 (0.054 to 0.065) | −Δ Net BRET |
| | | NTSR1; AC4 overexpression | 3 | pcDNA | $EC_{50}$ | 1.4e-8 (1.0e-8 to 2.0e-8) | M |
| | | | | | Top | 0.075 (0.071 to 0.078) | −Δ Net BRET |
| | | | | AC4 | $EC_{50}$ | 1.0e-8 (7.7e-9 to 1.3e-8) | M |
| | | | | | Top | 0.19 (0.18 to 0.19) | −Δ Net BRET |
| | | NTSR1; AC5 overexpression | 6 | pcDNA | $EC_{50}$ | 2.7e-8 (1.2e-8 to 6.1e-8) | M |
| | | | | | Top | 0.057 (0.051 to 0.064) | −Δ Net BRET |
| | | | | AC5 | $EC_{50}$ | 3.4e-9 (7.3e-10 to 1.6e-8) | M |
| | | | | | Top | -3.8e-3 (-7.9e-3 to 2.0e-4) | −Δ Net BRET |
| | | NTSR1; AC6 overexpression | 3 | pcDNA | $EC_{50}$ | 2.0e-8 (1.4e-8 to 2.7e-8) | M |
| | | | | | Top | 0.081 (0.078 to 0.085) | −Δ Net BRET |
| | | | | AC6 | $EC_{50}$ | 6.5e-8 (3.4e-8 to 1.2e-7) | M |
| | | | | | Top | 0.034 (0.030 to 0.037) | −Δ Net BRET |
| | | NTSR1; AC7 overexpression | 3 | pcDNA | $EC_{50}$ | 2.0e-8 (1.4e-8 to 2.7e-8) | M |
| | | | | | Top | 0.081 (0.078 to 0.085) | −Δ Net BRET |
| | | | | AC7 | $EC_{50}$ | 3.4e-9 (2.9e-9 to 4.0e-9) | M |
| | | | | | Top | 0.28 (0.27 to 0.28) | −Δ Net BRET |
| | | NTSR1; AC8 overexpression | 3 | pcDNA | $EC_{50}$ | 2.0e-8 (1.4e-8 to 2.7e-8) | M |
| | | | | | Top | 0.081 (0.078 to 0.085) | −Δ Net BRET |
| | | | | AC8 | $EC_{50}$ | NA (linear fit) | M |
| | | | | | Top | NA (linear fit) | −Δ Net BRET |
| | | | | | Slope | 2.1e-3 (4.2e-4 to 3.7e-3) | −Δ Net BRET / log10(M) |
| | | NTSR1; AC9 overexpression | 3 | pcDNA | $EC_{50}$ | 2.9e-8 (1.8e-8 to 4.9e-8) | M |
| | | | | | Top | 0.072 (0.066 to 0.078) | −Δ Net BRET |
| | | | | AC9 | $EC_{50}$ | 1.3e-7 (5.4e-8 to 3.3e-7) | M |
| | | | | | Top | 0.029 (0.025 to 0.033) | −Δ Net BRET |
| **3** | **D** | NTSR1 efficacy summary | 3–6 | Ctrl | Top | 0.075 (0.071 to 0.078) | −Δ Net BRET |
| | | | | AC1 | Top | 0.046 (0.039 to 0.053) | −Δ Net BRET |
| | | | | AC3 | Top | 0.059 (0.054 to 0.065) | −Δ Net BRET |
| | | | | AC2 | Top | 0.17 (0.15 to 0.18) | −Δ Net BRET |
| | | | | AC4 | Top | 0.19 (0.18 to 0.19) | −Δ Net BRET |
| | | | | AC7 | Top | 0.28 (0.27 to 0.28) | −Δ Net BRET |
| | | | | AC5 | Top | -3.8e-3 (-7.9e-3 to 2.0e-4) | −Δ Net BRET |

| Fig | Panel | Description | N | Condition | Parameter | Mean (95% CI) | Units |
|---|---|---|---|---|---|---|---|
| | | | | AC6 | Top | 0.034 (0.030 to 0.037) | −Δ Net BRET |
| | | | | AC9 | Top | 0.029 (0.025 to 0.033) | −Δ Net BRET |
| | | NTSR1 potency summary | 3–6 | Ctrl | $LogEC_{50}$ | -7.8 (-8.0 to -7.7) | log10(M) |
| | | | | AC9 | $LogEC_{50}$ | -6.9 (-7.3 to -6.5) | log10(M) |
| | | | | AC6 | $LogEC_{50}$ | -7.2 (-7.5 to -6.9) | log10(M) |
| | | | | AC7 | $LogEC_{50}$ | -8.5 (-8.5 to -8.4) | log10(M) |
| | | | | AC4 | $LogEC_{50}$ | -8.0 (-8.1 to -7.9) | log10(M) |
| | | | | AC2 | $LogEC_{50}$ | -8.6 (-8.9 to -8.4) | log10(M) |
| | | | | AC3 | $LogEC_{50}$ | -7.9 (-8.2 to -7.6) | log10(M) |
| | | | | AC1 | $LogEC_{50}$ | -7.5 (-7.9 to -7.1) | log10(M) |
| **3** | **E** | Endogenous β2AR; AC1 overexpression | 3 | pcDNA | $EC_{50}$ | 6.3e-9 (4.1e-9 to 9.7e-9) | M |
| | | | | | Top | 0.087 (0.082 to 0.092) | −Δ Net BRET |
| | | | | AC1 | $EC_{50}$ | 4.7e-9 (2.7e-9 to 8.1e-9) | M |
| | | | | | Top | 0.046 (0.043 to 0.050) | −Δ Net BRET |
| | | Endogenous β2AR; AC2 overexpression | 3 | pcDNA | $EC_{50}$ | 4.8e-9 (3.1e-9 to 7.5e-9) | M |
| | | | | | Top | 0.071 (0.067 to 0.076) | −Δ Net BRET |
| | | | | AC2 | $EC_{50}$ | NA (linear fit) | M |
| | | | | | Top | NA (linear fit) | −Δ Net BRET |
| | | | | | Slope | 4.1e-3 (2.3e-3 to 5.9e-3) | −Δ Net BRET / log10(M) |
| | | Endogenous β2AR; AC3 overexpression | 3 | pcDNA | $EC_{50}$ | 6.3e-9 (4.1e-9 to 9.7e-9) | M |
| | | | | | Top | 0.087 (0.082 to 0.092) | −Δ Net BRET |
| | | | | AC3 | $EC_{50}$ | 4.7e-9 (2.8e-9 to 7.6e-9) | M |
| | | | | | Top | 0.067 (0.063 to 0.071) | −Δ Net BRET |
| | | Endogenous β2AR; AC4 overexpression | 3 | pcDNA | $EC_{50}$ | 6.3e-9 (4.1e-9 to 9.7e-9) | M |
| | | | | | Top | 0.087 (0.082 to 0.092) | −Δ Net BRET |
| | | | | AC4 | $EC_{50}$ | 5.5e-9 (1.8e-9 to 1.5e-8) | M |
| | | | | | Top | 0.081 (0.072 to 0.089) | −Δ Net BRET |
| | | Endogenous β2AR; AC5 overexpression | 3 | pcDNA | $EC_{50}$ | 4.8e-9 (3.1e-9 to 7.5e-9) | M |
| | | | | | Top | 0.071 (0.067 to 0.076) | −Δ Net BRET |
| | | | | AC5 | $EC_{50}$ | 8.5e-9 (5.1e-9 to 1.4e-8) | M |
| | | | | | Top | 0.068 (0.064 to 0.073) | −Δ Net BRET |
| | | Endogenous β2AR; AC6 overexpression | 3 | pcDNA | $EC_{50}$ | 4.7e-9 (3.4e-9 to 6.5e-9) | M |
| | | | | | Top | 0.091 (0.087 to 0.095) | −Δ Net BRET |
| | | | | AC6 | $EC_{50}$ | 5.0e-9 (4.1e-9 to 6.0e-9) | M |
| | | | | | Top | 0.13 (0.13 to 0.14) | −Δ Net BRET |
| | | Endogenous β2AR; AC7 overexpression | 3 | pcDNA | $EC_{50}$ | 4.7e-9 (3.4e-9 to 6.5e-9) | M |
| | | | | | Top | 0.091 (0.087 to 0.095) | −Δ Net BRET |
| | | | | AC7 | $EC_{50}$ | 1.1e-8 (4.0e-9 to 3.2e-8) | M |
| | | | | | Top | 0.041 (0.036 to 0.047) | −Δ Net BRET |
| | | Endogenous β2AR; AC8 overexpression | 3 | pcDNA | $EC_{50}$ | 4.7e-9 (3.4e-9 to 6.5e-9) | M |
| | | | | | Top | 0.091 (0.087 to 0.095) | −Δ Net BRET |
| | | | | AC8 | $EC_{50}$ | 4.0e-9 (7.2e-10 to 1.8e-8) | M |
| | | | | | Top | 0.021 (0.018 to 0.025) | −Δ Net BRET |
| | | Endogenous β2AR; AC9 overexpression | 3 | pcDNA | $EC_{50}$ | 2.0e-9 (6.8e-10 to 6.3e-9) | M |
| | | | | | Top | 0.085 (0.077 to 0.093) | −Δ Net BRET |
| | | | | AC9 | $EC_{50}$ | 2.8e-9 (4.2e-10 to 1.7e-8) | M |
| | | | | | Top | 0.040 (0.034 to 0.047) | −Δ Net BRET |
| **3** | **F** | | 3 | Ctrl | Top | 0.087 (0.082 to 0.092) | −Δ Net BRET |

| Fig | Panel | Description | N | Condition | Parameter | Mean (95% CI) | Units |
|---|---|---|---|---|---|---|---|
| | | Endogenous β2AR efficacy summary | | AC1 | Top | 0.046 (0.043 to 0.050) | −Δ Net BRET |
| | | | | AC3 | Top | 0.067 (0.063 to 0.071) | −Δ Net BRET |
| | | | | AC8 | Top | 0.021 (0.018 to 0.024) | −Δ Net BRET |
| | | | | AC4 | Top | 0.086 (0.072 to 0.089) | −Δ Net BRET |
| | | | | AC7 | Top | 0.041 (0.036 to 0.046) | −Δ Net BRET |
| | | | | AC5 | Top | 0.068 (0.063 to 0.073) | −Δ Net BRET |
| | | | | AC6 | Top | 0.13 (0.13 to 0.14) | −Δ Net BRET |
| | | | | AC9 | Top | 0.040 (0.033 to 0.047) | −Δ Net BRET |
| | | Endogenous β2AR potency summary | 3 | Ctrl | $LogEC_{50}$ | -8.2 (-8.4 to -8.0) | log10(M) |
| | | | | AC9 | $LogEC_{50}$ | -8.6 (-9.4 to -7.8) | log10(M) |
| | | | | AC6 | $LogEC_{50}$ | -8.3 (-8.4 to -8.2) | log10(M) |
| | | | | AC5 | $LogEC_{50}$ | -8.1 (-8.3 to -7.9) | log10(M) |
| | | | | AC7 | $LogEC_{50}$ | -8.0 (-8.4 to -7.9) | log10(M) |
| | | | | AC4 | $LogEC_{50}$ | -8.3 (-8.8 to -7.8) | log10(M) |
| | | | | AC8 | $LogEC_{50}$ | -8.4 (-9.1 to -7.7) | log10(M) |
| | | | | AC3 | $LogEC_{50}$ | -8.3 (-8.6 to -8.1) | log10(M) |
| | | | | AC1 | $LogEC_{50}$ | -8.3 (-8.6 to -8.1) | log10(M) |

**Supplementary Table 4. Curve parameters and statistical comparisons presented in Figure 4.**

| Fig | Panel | Description | N | Condition | Parameter | Mean (95% CI) | Units |
|---|---|---|---|---|---|---|---|
| **4** | **A** | NTSR1; Gγ recruitment to AC2 | 3 | βγ → AC2 | $EC_{50}$ | 9.7e-10 (2.4e-10 to 3.5e-9) | M |
| | | | | | Top | 0.018 (0.015 to 0.021) | Δ Net BRET |
| | | NTSR1; Gγ recruitment to AC5 | 3 | βγ → AC5 | $EC_{50}$ | NA (linear fit) | M |
| | | | | | Top | NA (linear fit) | Δ Net BRET |
| | | | | | Slope | -5.5e-4 (-1.1e-3 to -3.2e-5) | Δ Net BRET / log10(M) |
| | | β2AR; Gγ recruitment to AC2 | 6 | βγ → AC2 | $EC_{50}$ | NA (linear fit) | M |
| | | | | | Top | NA (linear fit) | Δ Net BRET |
| | | | | | Slope | 1.2e-3 (1.8e-4 to 2.1e-3) | Δ Net BRET / log10(M) |
| | | β2AR; Gγ recruitment to AC5 | 6 | βγ → AC5 | $EC_{50}$ | 6.0e-10 (4.4e-11 to 1.7e-6) | M |
| | | | | | Top | -0.016 (-0.032 to -0.011) | Δ Net BRET |
| **4** | **B** | NTSR1; Gs recruitment to AC2 | 4 | Gs → AC2 | $EC_{50}$ | 9.8e-9 (3.8e-9 to 2.6e-8) | M |
| | | | | | Top | 0.017 (0.015 to 0.019) | Δ Net BRET |
| | | NTSR1; Gs recruitment to AC5 | 4 | Gs → AC5 | $EC_{50}$ | NA (linear fit) | M |
| | | | | | Top | NA (linear fit) | Δ Net BRET |
| | | | | | Slope | 5.1e-4 (2.4e-4 to 7.7e-4) | Δ Net BRET / log10(M) |
| | | NTSR1; Gi1 / Gq recruitment to AC2 | 5 | Gi1 → AC2 | $EC_{50}$ | NA (linear fit) | M |
| | | | | | Top | NA (linear fit) | Δ Net BRET |
| | | | | | Slope | 2.7e-4 (-5.8e-5 to 6.1e-4) | Δ Net BRET / log10(M) |
| | | | | Gq → AC2 | $EC_{50}$ | NA (linear fit) | M |
| | | | | | Top | NA (linear fit) | Δ Net BRET |
| | | | | | Slope | 6.4e-4 (3.4e-4 to 9.4e-4) | Δ Net BRET / log10(M) |
| | | β2AR; Gs recruitment to AC2 / AC5 | 4 | Gs → AC2 | $EC_{50}$ | 9.3e-10 (3.2e-10 to 2.9e-9) | M |
| | | | | | Top | 0.024 (0.021 to 0.026) | Δ Net BRET |
| | | | | Gs → AC5 | $EC_{50}$ | 1.1e-9 (4.4e-10 to 2.8e-9) | M |
| | | | | | Top | 0.030 (0.027 to 0.033) | Δ Net BRET |
| **4** | **C** | NTSR1; untethered GsL + β1; ΔGs/olf | 3 | pcDNA | $EC_{50}$ | NA (linear fit) | M |
| | | | | | Top | NA (linear fit) | −Δ Net BRET |
| | | | | | Slope | 0.00047 (-0.001448 to 0.002404) | |
| | | | | GsL and β1 | $EC_{50}$ | 5.4e-9 (3.6e-9 to 7.9e-9) | M |
| | | | | | Top | 0.14 (0.14 to 0.15) | −Δ Net BRET |
| | | β2AR; untethered GsL + β1; ΔGs/olf | 3 | pcDNA | $EC_{50}$ | NA (linear fit) | M |
| | | | | | Top | NA (linear fit) | −Δ Net BRET |
| | | | | | Slope | -0.0003990 (-0.002506 to 0.001708) | |
| | | | | GsL and β1 | $EC_{50}$ | 2.6e-9 (1.8e-9 to 3.8e-9) | M |
| | | | | | Top | 0.099 (0.094 to 0.10) | −Δ Net BRET |
| | | NTSR1; GsL–β1 8-aa tether; ΔGs/olf | 3 | pcDNA | $EC_{50}$ | NA (linear fit) | M |
| | | | | | Top | NA (linear fit) | −Δ Net BRET |
| | | | | | Slope | -0.0003990 (-0.002506 to 0.001708) | |
| | | | | GsL-β1 | $EC_{50}$ | 1.7e-8 (9.0e-9 to 3.2e-8) | M |
| | | | | | Top | 0.090 (0.082 to 0.099) | −Δ Net BRET |
| | | β2AR; GsL–β1 8-aa tether; ΔGs/olf | 4 | pcDNA | $EC_{50}$ | NA (linear fit) | M |
| | | | | | Top | NA (linear fit) | −Δ Net BRET |
| | | | | | Slope | 5.1e-4 (-2.9e-4 to 1.3e-3) | −Δ Net BRET / log10(M) |
| | | | | GsL-β1 | $EC_{50}$ | NA (linear fit) | M |
| | | | | | Top | NA (linear fit) | −Δ Net BRET |
| | | | | | Slope | 9.0e-4 (-2.2e-4 to 2.0e-3) | −Δ Net BRET / log10(M) |

| Fig | Panel | Description | N | Condition | Parameter | Mean (95% CI) | Units |
|---|---|---|---|---|---|---|---|
| **4** | **D** | GsL–β1 immunoblot | Not reported | Representative immunoblot. | | | |
| **4** | **E** | NTSR1; GsL–β1 tether; parental | 4 | pcDNA | $EC_{50}$ | 1.5e-8 (1.2e-8 to 1.9e-8) | M |
| | | | | | Top | 0.052 (0.050 to 0.053) | −Δ Net BRET |
| | | | | GsL-β1 | $EC_{50}$ | 9.0e-9 (7.3e-9 to 1.1e-8) | M |
| | | | | | Top | 0.14 (0.13 to 0.14) | −Δ Net BRET |
| | | | | Model comparison (top) by extra sum-of-squares F test (1, 138)=4.6e2; ***P<0.0001. | | | |
| | | β2AR; GsL–β1 tether; parental | 3 | pcDNA | $EC_{50}$ | 5.0e-9 (2.2e-9 to 1.1e-8) | M |
| | | | | | Top | 0.060 (0.054 to 0.066) | −Δ Net BRET |
| | | | | GsL-β1 | $EC_{50}$ | 5.9e-9 (2.9e-9 to 1.2e-8) | M |
| | | | | | Top | 0.056 (0.051 to 0.061) | −Δ Net BRET |
| **4** | **F** | NTSR1; GsL–β1–4 tethers; ΔGs/olf | Not reported | pcDNA | $EC_{50}$ | NA (linear fit) | M |
| | | | | | Top | NA (linear fit) | −Δ Net BRET |
| | | | | | Slope | -3.6e-4 (-1.2e-3 to 4.6e-4) | −Δ Net BRET / log10(M) |
| | | | | GsL-β1 | $EC_{50}$ | 3.0e-8 (1.1e-8 to 7.9e-8) | M |
| | | | | | Top | 0.040 (0.034 to 0.047) | −Δ Net BRET |
| | | | | GsL-β2 | $EC_{50}$ | 1.1e-7 (4.0e-8 to 3.7e-7) | M |
| | | | | | Top | 0.038 (0.032 to 0.046) | −Δ Net BRET |
| | | | | GsL-β3 | $EC_{50}$ | 4.8e-8 (1.4e-8 to 1.7e-7) | M |
| | | | | | Top | 0.018 (0.014 to 0.023) | −Δ Net BRET |
| | | | | GsL-β4 | $EC_{50}$ | 4.9e-8 (1.8e-8 to 1.3e-7) | M |
| | | | | | Top | 0.027 (0.023 to 0.032) | −Δ Net BRET |
| | | β2AR; GsL–β1–4 tethers; ΔGs/olf | Not reported | pcDNA | $EC_{50}$ | NA (linear fit) | M |
| | | | | | Top | NA (linear fit) | −Δ Net BRET |
| | | | | | Slope | -1.2e-3 (-2.9e-3 to 4.8e-4) | −Δ Net BRET / log10(M) |
| | | | | GsL-β1 | $EC_{50}$ | NA (linear fit) | M |
| | | | | | Top | NA (linear fit) | −Δ Net BRET |
| | | | | | Slope | -3.0e-4 (-1.6e-3 to 1.0e-3) | −Δ Net BRET / log10(M) |
| | | | | GsL-β2 | $EC_{50}$ | NA (linear fit) | M |
| | | | | | Top | NA (linear fit) | −Δ Net BRET |
| | | | | | Slope | 9.9e-4 (-4.0e-4 to 2.4e-3) | −Δ Net BRET / log10(M) |
| | | | | GsL-β3 | $EC_{50}$ | NA (linear fit) | M |
| | | | | | Top | NA (linear fit) | −Δ Net BRET |
| | | | | | Slope | -8.5e-4 (-1.9e-3 to 1.7e-4) | −Δ Net BRET / log10(M) |
| | | | | GsL-β4 | $EC_{50}$ | NA (linear fit) | M |
| | | | | | Top | NA (linear fit) | −Δ Net BRET |
| | | | | | Slope | 3.4e-4 (-1.1e-3 to 1.8e-3) | −Δ Net BRET / log10(M) |
| **4** | **G** | Gs localization after agonist | 3 | Representative microscopy. | | | |
| **4** | **H** | AlphaFold 3 AC2–Gs complex | NA | Structural illustration. | | | |
| **4** | **I** | Boltz-2 AC2–Gs complex | 18 predictions | Structural model overlay. | | | |
| **4** | **J** | Model / experimental contact overlap | NA | Venn diagrams. | | | |
| **4** | **K** | Reorientation of heterotrimer interfaces | NA | Structural comparison. | | | |

| Fig | Panel | Description | N | Condition | Parameter | Mean (95% CI) | Units |
|---|---|---|---|---|---|---|---|
| **4** | **L** | NTSR1; GsL R280K; ΔGs/olf | Not reported | pcDNA | $EC_{50}$ | NA (linear fit) | M |
| | | | | | Top | NA (linear fit) | −Δ Net BRET |
| | | | | | Slope | 3.7e-4 (-6.6e-4 to 1.4e-3) | −Δ Net BRET / log10(M) |
| | | | | $GsL^{R280K}$ | $EC_{50}$ | NA (linear fit) | M |
| | | | | | Top | NA (linear fit) | −Δ Net BRET |
| | | | | | Slope | 1.5e-3 (-3.7e-4 to 3.4e-3) | −Δ Net BRET / log10(M) |
| | | | | $GsL^{WT}$ | $EC_{50}$ | 9.6e-9 (5.0e-9 to 1.8e-8) | M |
| | | | | | Top | 0.060 (0.055 to 0.065) | −Δ Net BRET |
| **4** | **M** | NTSR1; AC2 contact mutants | 3 | pcDNA | $EC_{50}$ | 1.5e-8 (3.2e-9 to 6.4e-8) | M |
| | | | | | Top | 0.046 (0.037 to 0.056) | −Δ Net BRET |
| | | | | $AC2^{WT}$ | $EC_{50}$ | 9.8e-10 (5.9e-10 to 1.6e-9) | M |
| | | | | | Top | 0.12 (0.11 to 0.13) | −Δ Net BRET |
| | | | | $AC2^{E922K}$ | $EC_{50}$ | 1.9e-8 (6.0e-9 to 5.8e-8) | M |
| | | | | | Top | 0.054 (0.045 to 0.064) | −Δ Net BRET |
| | | | | $AC2^{N906K}$ | $EC_{50}$ | 7.4e-9 (2.3e-9 to 2.2e-8) | M |
| | | | | | Top | 0.056 (0.047 to 0.065) | −Δ Net BRET |
| | | | | $AC2^{F992R}$ | $EC_{50}$ | 1.1e-8 (3.4e-9 to 3.9e-8) | M |
| | | | | | Top | 0.056 (0.048 to 0.066) | −Δ Net BRET |
| | | | | Model comparison (top) by extra sum-of-squares F test (5, 270)=49; ***P<0.0001. | | | |
| **4** | **N** | AC2 binding-site sequence similarity | NA | | | | |

### Supplementary Table 5. Curve parameters and statistical comparisons presented in Figure 5.

| Fig | Panel | Description | N | Condition | Parameter | Mean (95% CI) | Units |
|---|---|---|---|---|---|---|---|
| **5** | **A** | Candidate receptor selection | NA | Categorical coupling summary. | | | |
| **5** | **B** | Candidate receptor landscape | NA | Receptor classification diagram. | | | |
| **5** | **C** | NTSR1; Receptor-dependent cAMP | 3–4 | + NTSR1 | $EC_{50}$ | 3.6e-8 (2.3e-8 to 5.7e-8) | M |
| | | | | | Top | 0.067 (0.062 to 0.072) | −Δ Net BRET |
| | | | | − NTSR1 | $EC_{50}$ | NA (linear fit) | M |
| | | | | | Top | NA (linear fit) | −Δ Net BRET |
| | | | | | Slope | 8.4e-4 (2.2e-4 to 1.5e-3) | −Δ Net BRET / log10(M) |
| | | NK1; Receptor-dependent cAMP | 3–4 | + NK1 | $EC_{50}$ | 1.1e-8 (6.9e-9 to 1.7e-8) | M |
| | | | | | Top | 0.070 (0.065 to 0.075) | −Δ Net BRET |
| | | | | − NK1 | $EC_{50}$ | NA (linear fit) | M |
| | | | | | Top | NA (linear fit) | −Δ Net BRET |
| | | | | | Slope | 5.5e-4 (-2.2e-4 to 1.3e-3) | −Δ Net BRET / log10(M) |
| | | BK2; Receptor-dependent cAMP | 3–4 | + BK2 | $EC_{50}$ | 4.3e-9 (9.4e-10 to 1.9e-8) | M |
| | | | | | Top | 0.019 (0.017 to 0.021) | −Δ Net BRET |
| | | | | − BK2 | $EC_{50}$ | NA (linear fit) | M |
| | | | | | Top | NA (linear fit) | −Δ Net BRET |
| | | | | | Slope | 1.3e-4 (-4.8e-4 to 7.3e-4) | −Δ Net BRET / log10(M) |
| | | CCK2; Receptor-dependent cAMP | 3–4 | − CCK | $EC_{50}$ | NA (linear fit) | M |
| | | | | | Top | NA (linear fit) | −Δ Net BRET |
| | | | | | Slope | 7.6e-4 (1.1e-4 to 1.4e-3) | −Δ Net BRET / log10(M) |
| | | | | + CCK | $EC_{50}$ | 7.7e-8 (5.4e-8 to 1.1e-7) | M |
| | | | | | Top | 0.13 (0.12 to 0.13) | −Δ Net BRET |
| | | H1R; Receptor-dependent cAMP | 3–4 | − H1R | $EC_{50}$ | NA (linear fit) | M |
| | | | | | Top | NA (linear fit) | −Δ Net BRET |
| | | | | | Slope | 1.4e-3 (9.3e-4 to 1.8e-3) | −Δ Net BRET / log10(M) |
| | | | | + H1R | $EC_{50}$ | 3.0e-7 (2.1e-7 to 4.5e-7) | M |
| | | | | | Top | 0.087 (0.081 to 0.094) | −Δ Net BRET |
| | | β2AR; Receptor-dependent cAMP | 3–4 | Endogenous β2AR | $EC_{50}$ | 7.3e-9 (5.2e-9 to 1.0e-8) | M |
| | | | | | Top | 0.082 (0.079 to 0.085) | −Δ Net BRET |
| | | 5-HT2A; Receptor-dependent cAMP | 3–4 | − 5-HT2A | $EC_{50}$ | NA (linear fit) | M |
| | | | | | Top | NA (linear fit) | −Δ Net BRET |
| | | | | | Slope | 6.5e-4 (1.9e-4 to 1.1e-3) | −Δ Net BRET / log10(M) |
| | | | | + 5-HT2A | $EC_{50}$ | NA (linear fit) | M |
| | | | | | Top | NA (linear fit) | −Δ Net BRET |
| | | | | | Slope | 1.8e-3 (1.1e-3 to 2.4e-3) | −Δ Net BRET / log10(M) |
| | | NTSR1; Knockout vs parental | 4 | Parental | $EC_{50}$ | 3.1e-8 (1.8e-8 to 5.1e-8) | M |
| | | | | | Top | 0.12 (0.11 to 0.13) | −Δ Net BRET |
| | | | | ΔGq/11/s/olf/12/13 | $EC_{50}$ | NA (linear fit) | M |
| | | | | | Top | NA (linear fit) | −Δ Net BRET |
| | | | | | Slope | 4.3e-4 (-1.3e-3 to 2.2e-3) | −Δ Net BRET / log10(M) |
| | | NK1; Knockout vs parental | 6 | Parental | $EC_{50}$ | 3.6e-8 (2.4e-8 to 5.4e-8) | M |
| | | | | | Top | 0.054 (0.050 to 0.058) | −Δ Net BRET |
| | | | | ΔGq/11/s/olf/12/13 | $EC_{50}$ | NA (linear fit) | M |

| Fig | Panel | Description | N | Condition | Parameter | Mean (95% CI) | Units |
|---|---|---|---|---|---|---|---|
| | | | | | Top | NA (linear fit) | −Δ Net BRET |
| | | | | | Slope | -29.19 (-795.9 to 737.5) | |
| | | BK2; Knockout vs parental | 4 | Parental | $EC_{50}$ | 1.3e-8 (5.7e-9 to 3.1e-8) | M |
| | | | | | Top | 0.023 (0.020 to 0.026) | −Δ Net BRET |
| | | | | ΔGq/11/s/olf/12/13 | $EC_{50}$ | NA (linear fit) | M |
| | | | | | Top | NA (linear fit) | −Δ Net BRET |
| | | | | | Slope | -2.562e-005 (-0.0006784 to 0.0006271) | |
| | | CCK2; Knockout vs parental | 3 | Parental | $EC_{50}$ | 6.1e-8 (4.6e-8 to 8.0e-8) | M |
| | | | | | Top | 0.17 (0.16 to 0.17) | −Δ Net BRET |
| | | | | ΔGs/olf | $EC_{50}$ | NA (linear fit) | M |
| | | | | | Top | NA (linear fit) | −Δ Net BRET |
| | | | | | Slope | 1.1e-3 (8.0e-4 to 1.4e-3) | −Δ Net BRET / log10(M) |
| | | H1R; Knockout vs parental | 4 | Parental | $EC_{50}$ | 1.0e-6 (2.0e-7 to 3.7e-6) | M |
| | | | | | Top | 0.033 (0.026 to 0.041) | −Δ Net BRET |
| | | | | ΔGq/11/s/olf/12/13 | $EC_{50}$ | NA (linear fit) | M |
| | | | | | Top | NA (linear fit) | −Δ Net BRET |
| | | | | | Slope | -6.0e-4 (-2.5e-3 to 1.3e-3) | −Δ Net BRET / log10(M) |
| | | β2AR; Knockout vs parental | 4 | Parental WT | $EC_{50}$ | 5.6e-9 (4.4e-9 to 7.0e-9) | M |
| | | | | | Top | 0.12 (0.11 to 0.12) | −Δ Net BRET |
| | | | | ΔGs/olf | $EC_{50}$ | NA (linear fit) | M |
| | | | | | Top | NA (linear fit) | −Δ Net BRET |
| | | | | | Slope | 1.6e-3 (9.6e-7 to 3.2e-3) | −Δ Net BRET / log10(M) |
| | | 5-HT2A; Knockout vs parental | 3 | Parental | $EC_{50}$ | NA (linear fit) | M |
| | | | | | Top | NA (linear fit) | −Δ Net BRET |
| | | | | | Slope | 9.3e-4 (3.9e-4 to 1.5e-3) | −Δ Net BRET / log10(M) |
| | | | | ΔGs/olf | $EC_{50}$ | NA (linear fit) | M |
| | | | | | Top | NA (linear fit) | −Δ Net BRET |
| | | | | | Slope | 5.6e-4 (-1.4e-3 to 2.5e-3) | −Δ Net BRET / log10(M) |
| | | NTSR1; GsL rescue | 4 | pcDNA | $EC_{50}$ | NA (linear fit) | M |
| | | | | | Top | NA (linear fit) | −Δ Net BRET |
| | | | | | Slope | 4.3e-4 (-1.3e-3 to 2.2e-3) | −Δ Net BRET / log10(M) |
| | | | | GsL | $EC_{50}$ | 1.0e-8 (5.5e-9 to 2.0e-8) | M |
| | | | | | Top | 0.069 (0.063 to 0.075) | −Δ Net BRET |
| | | NK1; GsL rescue | 6 | pcDNA | $EC_{50}$ | NA (linear fit) | M |
| | | | | | Top | NA (linear fit) | −Δ Net BRET |
| | | | | | Slope | -29.19 (-795.9 to 737.5) | |
| | | | | GsL | $EC_{50}$ | 2.5e-8 (8.2e-9 to 8.4e-8) | M |
| | | | | | Top | 0.032 (0.027 to 0.038) | −Δ Net BRET |
| | | BK2; GsL rescue | 4 | pcDNA | $EC_{50}$ | NA (linear fit) | M |
| | | | | | Top | NA (linear fit) | −Δ Net BRET |
| | | | | | Slope | -2.562e-005 (-0.0006784 to 0.0006271) | |
| | | | | GsL | $EC_{50}$ | 4.7e-9 (4.8e-10 to 5.7e-8) | M |
| | | | | | Top | 0.015 (0.011 to 0.020) | −Δ Net BRET |
| | | CCK2; GsL rescue | 3 | pcDNA | $EC_{50}$ | NA (linear fit) | M |
| | | | | | Top | NA (linear fit) | −Δ Net BRET |
| | | | | | Slope | 1.1e-3 (8.0e-4 to 1.4e-3) | −Δ Net BRET / log10(M) |
| | | | | GsL | $EC_{50}$ | 1.0e-8 (5.8e-9 to 1.7e-8) | M |
| | | | | | Top | 0.099 (0.092 to 0.11) | −Δ Net BRET |

| Fig | Panel | Description | N | Condition | Parameter | Mean (95% CI) | Units |
|---|---|---|---|---|---|---|---|
| | | H1R; GsL rescue | 4 | pcDNA | $EC_{50}$ | NA (linear fit) | M |
| | | | | | Top | NA (linear fit) | −Δ Net BRET |
| | | | | | Slope | -6.0e-4 (-2.5e-3 to 1.3e-3) | −Δ Net BRET / log10(M) |
| | | | | GsL | $EC_{50}$ | 9.2e-8 (2.7e-8 to 3.3e-7) | M |
| | | | | | Top | 0.057 (0.048 to 0.066) | −Δ Net BRET |
| | | β2AR; GsL rescue | 4 | pcDNA | $EC_{50}$ | NA (linear fit) | M |
| | | | | | Top | NA (linear fit) | −Δ Net BRET |
| | | | | | Slope | 1.6e-3 (9.6e-7 to 3.2e-3) | −Δ Net BRET / log10(M) |
| | | | | GsL | $EC_{50}$ | 2.5e-9 (1.8e-9 to 3.7e-9) | M |
| | | | | | Top | 0.12 (0.12 to 0.13) | −Δ Net BRET |
| | | 5-HT2A; GsL rescue | 3 | pcDNA | $EC_{50}$ | NA (linear fit) | M |
| | | | | | Top | NA (linear fit) | −Δ Net BRET |
| | | | | | Slope | 5.6e-4 (-1.4e-3 to 2.5e-3) | −Δ Net BRET / log10(M) |
| | | | | GsL | $EC_{50}$ | NA (linear fit) | M |
| | | | | | Top | NA (linear fit) | −Δ Net BRET |
| | | | | | Slope | 2.3e-3 (1.1e-3 to 3.5e-3) | −Δ Net BRET / log10(M) |
| | | NTSR1; AC2 potentiation | 6 | pcDNA | $EC_{50}$ | 2.7e-8 (1.2e-8 to 6.1e-8) | M |
| | | | | | Top | 0.057 (0.051 to 0.064) | −Δ Net BRET |
| | | | | AC2 | $EC_{50}$ | 2.4e-9 (1.3e-9 to 4.5e-9) | M |
| | | | | | Top | 0.17 (0.15 to 0.18) | −Δ Net BRET |
| | | NK1; AC2 potentiation | 4 | pcDNA | $EC_{50}$ | 3.9e-8 (9.1e-9 to 1.5e-7) | M |
| | | | | | Top | 0.025 (0.021 to 0.030) | −Δ Net BRET |
| | | | | AC2 | $EC_{50}$ | 1.2e-8 (6.3e-9 to 2.1e-8) | M |
| | | | | | Top | 0.12 (0.11 to 0.13) | −Δ Net BRET |
| | | BK2; AC2 potentiation | 4 | pcDNA | $EC_{50}$ | 8.4e-9 (5.0e-10 to 3.8e-7) | M |
| | | | | | Top | 0.026 (0.021 to 0.035) | −Δ Net BRET |
| | | | | AC2 | $EC_{50}$ | 1.9e-9 (9.2e-10 to 4.1e-9) | M |
| | | | | | Top | 0.15 (0.14 to 0.16) | −Δ Net BRET |
| | | CCK2; AC2 potentiation | 3 | pcDNA | $EC_{50}$ | 7.7e-8 (5.4e-8 to 1.1e-7) | M |
| | | | | | Top | 0.13 (0.12 to 0.13) | −Δ Net BRET |
| | | | | AC2 | $EC_{50}$ | 3.0e-9 (2.5e-9 to 3.6e-9) | M |
| | | | | | Top | 0.18 (0.17 to 0.18) | −Δ Net BRET |
| | | H1R; AC2 potentiation | 3 | pcDNA | $EC_{50}$ | 2.6e-7 (2.4e-7 to 2.7e-7) | M |
| | | | | | Top | 0.083 (0.082 to 0.084) | −Δ Net BRET |
| | | | | AC2 | $EC_{50}$ | 3.2e-8 (3.0e-8 to 3.4e-8) | M |
| | | | | | Top | 0.085 (0.084 to 0.086) | −Δ Net BRET |
| | | β2AR; AC2 potentiation | 3 | pcDNA | $EC_{50}$ | 4.8e-9 (3.1e-9 to 7.5e-9) | M |
| | | | | | Top | 0.071 (0.067 to 0.076) | −Δ Net BRET |
| | | | | AC2 | $EC_{50}$ | NA (linear fit) | M |
| | | | | | Top | NA (linear fit) | −Δ Net BRET |
| | | | | | Slope | 4.1e-3 (2.3e-3 to 5.9e-3) | −Δ Net BRET / log10(M) |
| | | 5-HT2A; AC2 potentiation | 3 | pcDNA | $EC_{50}$ | 1.2e-7 (1.9e-9 to 1.9e-6) | M |
| | | | | | Top | 0.012 (8.1e-3 to 0.018) | −Δ Net BRET |
| | | | | AC2 | $EC_{50}$ | 1.7e-7 (5.6e-8 to 6.1e-7) | M |
| | | | | | Top | 0.036 (0.029 to 0.044) | −Δ Net BRET |
| | | NTSR1; GsL–β1 tether potentiation | 3 | pcDNA | $EC_{50}$ | 1.5e-8 (1.2e-8 to 1.9e-8) | M |
| | | | | | Top | 0.052 (0.050 to 0.053) | −Δ Net BRET |
| | | | | GsL-β1 | $EC_{50}$ | 9.0e-9 (7.3e-9 to 1.1e-8) | M |

| Fig | Panel | Description | N | Condition | Parameter | Mean (95% CI) | Units |
|---|---|---|---|---|---|---|---|
| | | | | | Top | 0.14 (0.13 to 0.14) | −Δ Net BRET |
| | | NK1; GsL–β1 tether potentiation | 3 | pcDNA | $EC_{50}$ | 5.6e-9 (3.2e-9 to 9.8e-9) | M |
| | | | | | Top | 0.083 (0.076 to 0.089) | −Δ Net BRET |
| | | | | GsL-β1 | $EC_{50}$ | 5.3e-9 (4.0e-9 to 7.1e-9) | M |
| | | | | | Top | 0.15 (0.14 to 0.15) | −Δ Net BRET |
| | | BK2; GsL–β1 tether potentiation | 3 | pcDNA | $EC_{50}$ | 1.0e-10 (2.3e-11 to 5.4e-10) | M |
| | | | | | Top | 0.017 (0.015 to 0.019) | −Δ Net BRET |
| | | | | GsL-β1 | $EC_{50}$ | 1.1e-9 (7.1e-10 to 1.6e-9) | M |
| | | | | | Top | 0.053 (0.051 to 0.056) | −Δ Net BRET |
| | | CCK2; GsL–β1 tether potentiation | 3 | pcDNA | $EC_{50}$ | 7.7e-8 (5.4e-8 to 1.1e-7) | M |
| | | | | | Top | 0.13 (0.12 to 0.13) | −Δ Net BRET |
| | | | | GsL-β1 | $EC_{50}$ | 2.0e-8 (1.5e-8 to 2.6e-8) | M |
| | | | | | Top | 0.17 (0.16 to 0.17) | −Δ Net BRET |
| | | H1R; GsL–β1 tether potentiation | 3 | pcDNA | $EC_{50}$ | 3.0e-7 (2.1e-7 to 4.5e-7) | M |
| | | | | | Top | 0.087 (0.081 to 0.094) | −Δ Net BRET |
| | | | | GsL-β1 | $EC_{50}$ | 1.0e-7 (8.0e-8 to 1.3e-7) | M |
| | | | | | Top | 0.13 (0.12 to 0.14) | −Δ Net BRET |
| | | β2AR; GsL–β1 tether potentiation | 3 | pcDNA | $EC_{50}$ | 5.0e-9 (2.2e-9 to 1.1e-8) | M |
| | | | | | Top | 0.060 (0.054 to 0.066) | −Δ Net BRET |
| | | | | GsL-β1 | $EC_{50}$ | 5.9e-9 (2.9e-9 to 1.2e-8) | M |
| | | | | | Top | 0.056 (0.051 to 0.061) | −Δ Net BRET |
| | | 5-HT2A; GsL–β1 tether potentiation | 3 | pcDNA | $EC_{50}$ | 1.2e-7 (1.9e-9 to 1.9e-6) | M |
| | | | | | Top | 0.012 (8.1e-3 to 0.018) | −Δ Net BRET |
| | | | | GsL-β1 | $EC_{50}$ | 2.0e-7 (9.1e-9 to 2.8e-6) | M |
| | | | | | Top | 0.015 (0.010 to 0.022) | −Δ Net BRET |

### Supplementary Table 6. Curve parameters and statistical comparisons presented in Figure 6.

| Fig | Panel | Description | N | Condition | Parameter | Mean (95% CI) | Units |
|---|---|---|---|---|---|---|---|
| **6** | **A** | NTSR1; C-terminal chimeric G proteins | 6 | $Gq^{Gs\ C-term}$ | $EC_{50}$ | 3.2e-8 (1.6e-8 to 6.2e-8) | M |
| | | | | | Top | 0.090 (0.079 to 0.10) | −Δ Net BRET |
| | | | | Gs | $EC_{50}$ | NA (linear fit) | M |
| | | | | | Top | NA (linear fit) | −Δ Net BRET |
| | | | | | Slope | -3.6e-3 (-6.5e-3 to -6.6e-4) | −Δ Net BRET / log10(M) |
| | | NK1; C-terminal chimeric G proteins | 8 | Gs | $EC_{50}$ | NA (linear fit) | M |
| | | | | | Top | NA (linear fit) | −Δ Net BRET |
| | | | | | Slope | 6.2e-4 (-6.1e-3 to 7.3e-3) | −Δ Net BRET / log10(M) |
| | | | | $Gq^{Gs\ C-term}$ | $EC_{50}$ | 2.5e-8 (3.3e-9 to 1.7e-7) | M |
| | | | | | Top | 0.074 (0.058 to 0.093) | −Δ Net BRET |
| **6** | **B** | NTSR1; C-terminal chimeric G proteins | 6 | Gq | $EC_{50}$ | 9.3e-9 (5.5e-9 to 1.6e-8) | M |
| | | | | | Top | 0.16 (0.14 to 0.17) | −Δ Net BRET |
| | | | | $Gs^{Gq\ C-term}$ | $EC_{50}$ | NA (linear fit) | M |
| | | | | | Top | NA (linear fit) | −Δ Net BRET |
| | | | | | Slope | -6.7e-4 (-4.4e-3 to 3.1e-3) | −Δ Net BRET / log10(M) |
| | | NK1; C-terminal chimeric G proteins | 8 | Gq | $EC_{50}$ | 1.1e-8 (3.9e-9 to 3.0e-8) | M |
| | | | | | Top | 0.11 (0.094 to 0.12) | −Δ Net BRET |
| | | | | $Gs^{Gq\ C-term}$ | $EC_{50}$ | NA (linear fit) | M |
| | | | | | Top | NA (linear fit) | −Δ Net BRET |
| | | | | | Slope | -4.7e-3 (-0.013 to 3.2e-3) | −Δ Net BRET / log10(M) |
| **6** | **C** | β2AR accommodates Gs | NA | Structural illustration. | | | |
| **6** | **D** | Gs steric clash in NK1 pocket | NA | Structural illustration. | | | |
| **6** | **E** | Gs reorientation in NK1 | NA | Structural illustration. | | | |
| **6** | **F** | NK1-bound Gs / Gq geometry | NA | Structural illustration. | | | |
| **6** | **G** | TM6 radial distance | 11 structures | Diss. | Mean | 24 (23 to 26) | Å |
| | | | 9 structures | Non. Diss. | Mean | 18 (16 to 20) | Å |
| | | | 9 / 11 structures | Welch-corrected t(16.8)=6.4,***p<0.001 | | | |
| | | TM5 cytosolic extension | 11 structures | Diss. | Mean | 14 (11 to 18) | Residues |
| | | | 9 structures | Non Diss. | Mean | 8.3 (6.2 to 11) | Residues |
| | | | 9 / 11 structures | Welch-corrected t(16.5)=3.5,**p<0.01. | | | |
| | | Gs α5 azimuth | 9 / 11 structures | Welch-corrected t(9.7)=7.2,***p<0.001. | | | |
| | | Gs αN direction | 11 structures | Diss. | Mean | -1.2e2 (-1.3e2 to -1.2e2) | Degrees |
| | | | 9 structures | Non Diss. | Mean | -1.4e2 (-1.5e2 to -1.4e2) | Degrees |
| | | | 9 / 11 structures | Welch-corrected t(15.7)=6.7,***p<0.001. | | | |
| **6** | **H** | Receptor-balanced Gα α5 azimuth | 32 receptors | Gs | Mean | 1.2e2 (1.1e2 to 1.3e2) | Degrees |
| | | | 35 receptors | Gq | Mean | 1.0e2 (98 to 1.1e2) | Degrees |

| Fig | Panel | Description | N | Condition | Parameter | Mean (95% CI) | Units |
|---|---|---|---|---|---|---|---|
| | | | 62 receptors | Gi | Mean | 94 (90 to 97) | Degrees |
| | | | 16 receptors | Go | Mean | 1.0e2 (90 to 1.1e2) | Degrees |
| | | | 4 receptors | G13 | Mean | 93 (77 to 1.1e2) | Degrees |
| | | | | One-way ANOVA $F(5, 1225) = 149.1$,***$p<0.001$, followed by Tukey’s multiple comparisons. ***Gs vs each other G protein. | | | |
| **6** | **I** | Observed Gα αN–βγ interaction energies | Structures | One-way ANOVAF $(4, 470) = 165.6$, ***$p<0.001$, followed by Tukey’s multiple comparisons. ***Gs vs Gq, Gi, Go. *Gs vs G13. | | | |
| **6** | **J** | Common-backbone Gα αN–βγ interaction energies | 10 preparations | One-way ANOVA $F (11, 108) = 57.4$,***$p<0.001$, followed by Tukey’s multiple comparisons. ***Gs vs each other G protein. | | | |
| **6** | **K** | Gα αN–β interface residues | NA | Structural illustration. | | | |

### Supplementary Table 7. Curve parameters and statistical comparisons presented in Figure 7.

| Fig | Panel | Description | N | Condition | Parameter | Mean (95% CI) | Units |
|---|---|---|---|---|---|---|---|
| **7** | **A** | Mouse NTSR1; cAMP generation | 3 | NT | $EC_{50}$ | 2.0e-8 (1.2e-8 to 3.4e-8) | M |
| | | | | | Top | 0.085 (0.079 to 0.092) | −Δ Net BRET |
| | | | | PD149163 | $EC_{50}$ | 4.6e-6 (2.4e-6 to 9.1e-6) | M |
| | | | | | Top | 0.063 (0.055 to 0.072) | −Δ Net BRET |
| **7** | **B** | NTSR1 species; NT potency | | Mouse | $LogEC_{50}$ | -7.7 (-7.9 to -7.5) | log10(M) |
| | | | | Human | $LogEC_{50}$ | -7.8 (-8.1 to -7.6) | log10(M) |
| **7** | **C** | Mouse NTSR1-positive cortical RNA | 3 donors | Descriptive expression panel; legend A. 230 cells from 3 donors. | | | |
| **7** | **D** | Cortical RNA microscopy | | Representative microscopy. | | | |
| **7** | **E** | Cortical Neuron Microscopy | NA | Representative microscopy | | | |
| **7** | **F** | Cortical neuron assay workflow | NA | Experimental schematic; no curve parameters. | | | |
| **7** | **G** | Cortical neurons; NT time course | 3 | Time-course panel. | | | |
| | | Cortical neurons; NT AUC | 3 | 10 µM NT | AUC | 5.3e4 (4.9e4 to 5.6e4) | RLU·min |
| | | | | 1 µM NT | AUC | 3.1e4 (2.1e4 to 4.0e4) | RLU·min |
| | | | | 100 nM NT | AUC | 2.0e4 (1.4e4 to 2.6e4) | RLU·min |
| | | | | 10 nM NT | AUC | 4.9e3 (3.9e2 to 9.4e3) | RLU·min |
| | | | | 1 nM NT | AUC | 3.1e3 (0.0 to 7.8e3) | RLU·min |
| | | | | Vehicle | AUC | 0.0 (0.0 to 0.0) | RLU·min |
| | | | | One-way ANOVA $F(4, 10) = 0.7927$, *$p<0.05$, followed by Dunnet’s multiple comparisons. *Dose vs Vehicle | | | |
| **7** | **H** | Cortical neurons; PD149163 time course | 3 | Time-course panel. | | | |
| | | Cortical neurons; PD149163 AUC | 3 | 100 | AUC | 1.4e4 (1.1e4 to 1.8e4) | RLU·min |
| | | | | 30 | AUC | 1.4e4 (1.1e4 to 1.6e4) | RLU·min |
| | | | | 10 | AUC | 1.0e4 (8.6e3 to 1.2e4) | RLU·min |
| | | | | 3 | AUC | 5.9e3 (4.2e3 to 7.6e3) | RLU·min |
| | | | | 1 | AUC | 7.3e3 (5.0e3 to 9.5e3) | RLU·min |
| | | | | 0 | AUC | 0.0 (0.0 to 0.0) | RLU·min |
| | | | | One-way ANOVA $F(5, 24) = 2.341$, *$p<0.05$, followed by Dunnet’s multiple comparisons. *Dose vs Vehicle | | | |
| **7** | **I** | NTSR1-knockout cortical neurons; NT | 3 | Time-course panel. | | | |
| | | NTSR1-knockout | 3 | Time-course panel. | | | |

| | | | | | | |
|---|---|---|---|---|---|---|
| | | cortical neurons; PD149163 | | | | |
| | | NTSR1-knockout cortical neurons; Isoproterenol | 3 | Time-course panel. | | |
| **7** | **J** | GNAS knockout cortical neurons; NT | 3 | Time-course panel. | AUC 8367 | RLU-min |
| **7** | **K** | Human NTSR1-positive cortical RNA | 5 donors | Descriptive expression panel; 14,420 nuclei from 5 donors. | | |

### Supplementary Table S8. Receptors and structures used for G-protein α5 and αN position analyses.

**α5: 709 structures from 119 receptors (Figure 6H). αN: 700 structures from 118 receptors (Supplemental Figure 8C).**

One row per receptor/G-protein group; n is the structure count, not biological replication. The α5 PDB list also defines the αN inventory after removing the indicated exclusions (—, none). Gs denotes primary-Gs receptors; other groups lack documented Gs coupling in the source annotations, not experimentally proven absence of Gs dissociation. Receptor labels follow the supplied inventory; receptors shared across groups are counted once in the overall total.

| G protein | Receptor | n α5 | n αN | PDB IDs (α5 inventory) | PDBs excluded from αN |
| --- | --- | --- | --- | --- | --- |
| Gs | HTR4 | 2 | 2 | 7XT8, 7XT9 | — |
| Gs | HTR6 | 3 | 3 | 7XTB, 7YS6, 8JLZ | — |
| Gs | HTR7 | 1 | 1 | 7XTC | — |
| Gs | ADORA2A | 5 | 5 | 6GDG, 9EE8, 9EE9, 9EEA, 9W41 | — |
| Gs | MC2R | 2 | 2 | 8GY7, 9K3L | — |
| Gs | ADRB1 | 2 | 2 | 8S2T, 9L84 | — |
| Gs | ADRB2 | 29 | 29 | 3SN6, 6NI3, 7BZ2, 7DHI, 7DHR, 8GDZ, 8GE1, 8GE2, 8GE3, 8GE4, 8GE5, 8GE6, 8GE7, 8GE8, 8GE9, 8GEA, 8GEB, 8GEC, 8GED, 8GEE, 8GEF, 8GEG, 8GEH, 8GEI, 8GEJ, 9L8L, 9LW5, 9U9V, 9ZJK | — |
| Gs | ADRB3 | 2 | 2 | 9IJD, 9IJE | — |
| Gs | DRD1 | 28 | 28 | 7CKW, 7CKX, 7CKY, 7CKZ, 7CRH, 7F0T, 7JOZ, 7JV5, 7JVP, 7JVQ, 7LJC, 7LJD, 7X2C, 7X2D, 7X2F, 8IRR, 9I52, 9I54, 9LLE, 9LLF, 9LLH, 9LLJ, 9LWC, 9U5E, 9URL, 9WEU, 9WG0, 9WG6 | — |
| Gs | DRD5 | 1 | 1 | 8IRV | — |
| Gs | FSHR | 1 | 1 | 8I2G | — |
| Gs | GPR101 | 2 | 2 | 8W8Q, 8W8R | — |
| Gs | GPR119 | 10 | 10 | 7WCM, 7WCN, 7XZ5, 7XZ6, 8VHF, 8ZR5, 8ZRK, 9L79, 9L80, 9XJW | — |
| Gs | GPR174 | 4 | 4 | 7XV3, 8IZB, 8KH5, 9XXT | — |
| Gs | GPBAR1 | 5 | 5 | 7BW0, 7CFM, 7CFN, 7XTQ, 9GYO | — |
| Gs | GPR12 | 1 | 1 | 7Y3G | — |
| Gs | GPR21 | 3 | 3 | 8HIX, 8HJ1, 8HMV | — |
| Gs | GPR3 | 6 | 6 | 8U8F, 8WW2, 8X2K, 9LYB, 9LYC, 9M8V | — |
| Gs | GPR4 | 12 | 12 | 8Z3Q, 8Z3Y, 8Z65, 8Z9O, 8ZCE, 8ZCF, 9BIP, 9IV6, 9JCO, 9JCQ, 9JFW, 9LGM | — |
| Gs | GPR52 | 2 | 2 | 6LI3, 8HMP | — |
| Gs | GPR6 | 1 | 1 | 8TYW | — |
| Gs | HRH2 | 4 | 4 | 8POK, 8YN3, 8YUT, 9IXJ | — |
| Gs | LHCGR | 3 | 3 | 7FIG, 7FIH, 7FII | — |
| Gs | MC4R | 11 | 11 | 40BF, 40BG, 7AUE, 7F53, 7F54, 7F55, 7F58, 7PIU, 7PIV, 8QJ2, 9K3K | — |
| Gs | MC1R | 5 | 5 | 7F4D, 7F4F, 7F4H, 7F4I, 9K3P | — |
| Gs | PTGDR | 4 | 4 | 8ZVZ, 8ZW0, 9AU0, 9E9S | — |
| Gs | PTGER2 | 3 | 3 | 7CX2, 7CX3, 7CX4 | — |
| Gs | PTGER4 | 4 | 4 | 7D7M, 8GD9, 8GDA, 8GDB | — |
| Gs | RXFP1 | 1 | 0 | 7TMW | 7TMW |
| Gs | TAAR1 | 19 | 19 | 8JLN, 8JLO, 8JLP, 8JLQ, 8JLR, 8JSO, 8UHB, 8W87, 8W88, 8W89, 8W8A, 8WC8, 8WCA, 8ZSJ, 8ZSP, 8ZSS, 9JKQ, 9VZ2, 9VZ3 | — |
| Gs | TSHR | 5 | 5 | 7T9I, 7T9N, 7UTZ, 7XW5, 7XW6 | — |
| Gs | AVPR2 | 4 | 4 | 7BB6, 7BB7, 7DW9, 7KH0 | — |
| Gq | HTR2A | 21 | 21 | 22TA, 6WHA, 7RAN, 8UWL, 8V6U, 9ARY, 9AS0, 9AS2, 9AS4, 9AS6, 9AS8, 9ASA, 9J87, 9LL9, 9LLA, 9LLB, 9WND, 9WNF, 9WPQ, 9WPX, 9WQ5 | — |
| Gq | HTR2B | 1 | 1 | 7SRR | — |
| Gq | HTR2C | 4 | 4 | 8DPF, 8DPG, 8DPH, 8DPI | — |
| Gq | CHRM5 | 2 | 2 | 9EJZ, 9EK0 | — |
| Gq | AGTR1 | 1 | 1 | 7F6G | — |
| Gq | BDKRB1 | 1 | 1 | 7EIB | — |
| Gq | BDKRB2 | 3 | 3 | 7F2O, 7F6H, 7F6I | — |
| Gq | BRS3 | 6 | 6 | 8Y51, 8Y52, 8Y53, 9K07, 9LWP, 9M0J | — |
| Gq | CYSLTR2 | 5 | 5 | 9IXX, 9JH5, 9JH6, 9UAM, 9UAN | — |
| Gq | EDNRB | 3 | 3 | 8HCX, 8XVE, 8XVH | — |
| Gq | FFAR2 | 3 | 3 | 8T3S, 9CLW, 9CM3 | — |
| Gq | GALR2 | 4 | 4 | 7WQ4, 7XBD, 7XJK, 7XJL | — |
| Gq | CCKBR | 3 | 3 | 7F8W, 7XOW, 8IA7 | — |
| Gq | GHSR | 5 | 5 | 7F9Y, 7F9Z, 8JSR, 9UY3, 9V2N | — |
| Gq | GPR139 | 2 | 2 | 7VUH, 9M42 | — |
| Gq | GPR75 | 1 | 1 | 9XQC | — |
| Gq | GRPR | 3 | 3 | 7W3Z, 7W40, 8H0Q | — |
| Gq | KISS1R | 4 | 4 | 8XGO, 8XGS, 8ZJD, 8ZJE | — |
| Gq | LPAR1 | 1 | 1 | 9IZG | — |
| Gq | MRGPRD | 2 | 2 | 9DQH, 9DQJ | — |
| Gq | TACR2 | 6 | 6 | 7XWO, 9W1J, 9W2G, 9W2H, 9W2I, 9W2J | — |
| Gq | TACR3 | 3 | 3 | 8JBF, 8JBG, 8JBH | — |
| Gq | NTSR1 | 4 | 4 | 9P86, 9P87, 9P88, 9VAW | — |

| G protein | Receptor | n α5 | n αN | PDB IDs (α5 inventory) | PDBs excluded from αN |
|---|---|---|---|---|---|
| Gq | HCRTR2 | 3 | 3 | 7L1U, 7L1V, 7SR8 | — |
| Gq | OXGR1 | 13 | 13 | 26XH, 8YYW, 8YYX, 9M1R, 9M1S, 9M1U, 9UK2, 9VMN, 9VMO, 9VMP, 9VO2, 9VUS, 9VV6 | — |
| Gq | OXTR | 2 | 2 | 7QVM, 7RYC | — |
| Gq | P2RY2 | 2 | 2 | 9K0X, 9K25 | — |
| Gq | F2R | 2 | 2 | 8XOR, 9D4Z | — |
| Gq | F2RL1 | 3 | 3 | 8ZMD, 9D0A, 9E7R | — |
| Gq | PTGER1 | 1 | 1 | 9M1H | — |
| Gq | PTGFR | 8 | 8 | 8IQ4, 8IQ6, 8IUK, 8IUL, 8IUM, 8XJK, 8XJL, 8XJM | — |
| Gq | SSTR2 | 2 | 2 | 7Y26, 7Y27 | — |
| Gq | SUCNR1 | 1 | 1 | 8JPP | — |
| Gq | TBXA2R | 4 | 4 | 8XJN, 8XJO, 9GG5, 9GGG | — |
| Gq | AVPR1A | 2 | 2 | 9U40, 9U43 | — |
| Gi | HTR1D | 1 | 1 | 7E32 | — |
| Gi | HTR1E | 3 | 3 | 7E33, 8UGY, 8UH3 | — |
| Gi | HTR1F | 1 | 1 | 7EXD | — |
| Gi | HTR2A | 2 | 2 | 9LL7, 9LL8 | — |
| Gi | HTR5A | 2 | 2 | 7X5H, 9W6W | — |
| Gi | ADORA1 | 3 | 3 | 6D9H, 7LD3, 7LD4 | — |
| Gi | ADORA3 | 4 | 4 | 8X16, 8X17, 9EBH, 9EBI | — |
| Gi | ADRA2B | 1 | 1 | 6K42 | — |
| Gi | APLNR | 19 | 19 | 7W0L, 7W0M, 7W0N, 7W0O, 7W0P, 8XQE, 8XQF, 8XZF, 8XZG, 8XZH, 8XZI, 8XZJ, 8Z7J, 9JH3, 9LR1, 9LR2, 9LR3, 9VPM, 9VPN | — |
| Gi | C5AR1 | 5 | 5 | 7Y64, 7Y65, 7Y66, 7Y67, 8HK5 | — |
| Gi | CCR5 | 4 | 4 | 7F1Q, 7F1R, 7F1S, 7O7F | — |
| Gi | CNR2 | 10 | 10 | 12IZ, 12JA, 6KPF, 6PT0, 8GUQ, 8GUR, 8GUS, 8GUT, 8X3L, 9U7L | — |
| Gi | CXCR2 | 2 | 2 | 6LFM, 6LFO | — |
| Gi | CXCR4 | 7 | 7 | 8K3Z, 8U4N, 8U4O, 8U4P, 8U4Q, 9UPU, 9UPV | — |
| Gi | DRD3 | 4 | 4 | 7CMU, 7CMV, 8IRT, 9R42 | — |
| Gi | DRD4 | 1 | 1 | 8IRU | — |
| Gi | EDNRB | 5 | 5 | 8HBD, 8IY5, 8XGR, 8XWP, 8XWQ | — |
| Gi | FFAR2 | 7 | 7 | 8J22, 8J23, 8J24, 8Y6W, 9CM7, 9K1D, 9NS9 | — |
| Gi | FFAR3 | 2 | 2 | 8J20, 8J21 | — |
| Gi | FPR1 | 5 | 5 | 7EUO, 7T6T, 7VFX, 7WVU, 9KFT | — |
| Gi | FPR2 | 12 | 12 | 6OMM, 7T6S, 7T6U, 7T6V, 7WVV, 7WVW, 7WVX, 7WVY, 8Y62, 8Y63, 8ZBW, 9JHJ | — |
| Gi | GALR1 | 1 | 1 | 7WQ3 | — |
| Gi | CCKBR | 1 | 1 | 7F8V | — |
| Gi | GHSR | 2 | 2 | 7NA7, 7NA8 | — |
| Gi | GPR132 | 4 | 4 | 8HQE, 8HQM, 8HQN, 8HVI | — |
| Gi | GPR139 | 1 | 1 | 7VUG | — |
| Gi | GPR183 | 1 | 1 | 7TUZ | — |
| Gi | GPR20 | 2 | 2 | 8HS3, 8HSC | — |
| Gi | GPR34 | 6 | 6 | 8IZ4, 8K4N, 8SAI, 8WRB, 8XBE, 8XBH | — |
| Gi | GPR84 | 9 | 9 | 10JA, 10JB, 8G05, 8J18, 8J19, 8J1A, 9PT4, 9UPY, 9WIK | — |
| Gi | GPR88 | 2 | 2 | 7EJX, 7WZ4 | — |
| Gi | HCAR1 | 6 | 6 | 8Z87, 8Z8A, 8Z8B, 9IZD, 9J8Z, 9KT9 | — |
| Gi | HCAR2 | 29 | 29 | 7XK2, 8H2G, 8I7V, 8I7W, 8IHB, 8IHF, 8IHH, 8IHI, 8IJ3, 8IJA, 8IJB, 8IJD, 8J6I, 8J6J, 8J6L, 8J6P, 8J6Q, 8J6R, 8JHY, 8JII, 8JIL, 8JIM, 8JZ7, 8UTD, 9IZA, 9IZC, 9JKY, 9KT7, 9KT8 | — |
| Gi | HCAR3 | 10 | 10 | 8IHJ, 8JEF, 8JEI, 9JIC, 9JID, 9JKS, 9JKT, 9JKV, 9JKX, 9KT6 | — |
| Gi | HRH3 | 5 | 5 | 8YN5, 8YN6, 8YUU, 8YUV, 9JEQ | — |
| Gi | KISS1R | 1 | 1 | 8XGU | — |
| Gi | LPAR1 | 10 | 10 | 7TD0, 7TD1, 7TD2, 7YU3, 7YU5, 7YU6, 7YU7, 7YU8, 9IZF, 9J5V | — |
| Gi | LTB4R | 1 | 1 | 7VKT | — |
| Gi | MRGPRD | 2 | 2 | 7Y12, 7Y15 | — |
| Gi | MTNR1A | 3 | 3 | 7DB6, 7VGY, 7VGZ | — |
| Gi | MTNR1B | 1 | 1 | 7VH0 | — |
| Gi | NPFFR1 | 4 | 4 | 9M0R, 9M2F, 9VI9, 9VIF | — |
| Gi | NPFFR2 | 4 | 4 | 9JFY, 9M1O, 9M54, 9V1H | — |
| Gi | NPY1R | 4 | 4 | 7VGX, 7X9A, 8K6M, 8K6O | — |
| Gi | NPY2R | 4 | 4 | 7X9B, 7YON, 7YOO, 8K6N | — |
| Gi | NPY4R | 1 | 1 | 7X9C | — |
| Gi | NTSR1 | 13 | 13 | 20ZC, 20ZD, 6OS9, 6OSA, 9P7Z, 9P80, 9VAX, 9VAY, 9VAZ, 9VB0, 9VB1, 9YCX, 9YCY | — |
| Gi | OPRD1 | 15 | 14 | 8F7S, 8Y45, 8Y71, 9CGJ, 9CGK, 9PPW, 9PPX, 9PPY, 9PPZ, 9PQ0, 9XDQ, 9XF4, 9YDP, 9YDQ, 9YDR | 8F7S |
| Gi | OPRK1 | 21 | 21 | 22EM, 22ES, 7Y1F, 8DZP, 8DZR, 8F7W, 8FEG, 8VVE, 8VVF, 8VVG, 9D61, 9L60, 9PA1, 9PA4, 9PA6, 9UWV, 9UXU, 9UXX, 9V6O, 9W49, 9XDR | — |

| G protein | Receptor | n α5 | n αN | PDB IDs (α5 inventory) | PDBs excluded from αN |
|---|---|---|---|---|---|
| Gi | OPRM1 | 24 | 17 | 23SO, 8EF5, 8EF6, 8EFB, 8EFL, 8EFO, 8EFQ, 8F7Q, 8F7R, 8K9K, 8K9L, 8Y72, 8Y73, 9PA2, 9PA3, 9PA5, 9PU5, 9PUD, 9PXV, 9VJT, 9XC6, 9YH3, 9YH4, 9YH5 | 23SO, 8EF5, 8EF6, 8EFL, 8EFO, 8F7Q, 8F7R |
| Gi | OPRL1 | 2 | 2 | 23OI, 8F7X | — |
| Gi | HCRTR2 | 1 | 1 | 7SQO | — |
| Gi | F2R | 1 | 1 | 8XOS | — |
| Gi | PTGDR2 | 3 | 3 | 8XXU, 8XXV, 9IYB | — |
| Gi | PTGER3 | 2 | 2 | 7WU9, 8GDC | — |
| Gi | S1PR1 | 19 | 19 | 7EO2, 7EO4, 7EVY, 7EVZ, 7EW0, 7EW7, 7TD3, 7TD4, 7VIE, 7VIF, 7VIG, 7VIH, 7WF7, 8G94, 8YIC, 9VNY, 9VNZ, 9VO0, 9VO1 | — |
| Gi | SSTR1 | 4 | 4 | 8XIO, 8XIP, 9IK8, 9IK9 | — |
| Gi | SSTR2 | 11 | 11 | 7T10, 7T11, 7WIC, 7WIG, 7WJ5, 7XAT, 7XAU, 7XAV, 7XMR, 7YAC, 7YAE | — |
| Gi | SSTR3 | 3 | 3 | 8XIQ, 8XIR, 8ZBI | — |
| Gi | SSTR4 | 2 | 2 | 7XMS, 7XMT | — |
| Gi | SSTR5 | 5 | 5 | 8X8L, 8X8N, 8ZBE, 8ZBJ, 8ZCJ | — |
| Gi | SUCNR1 | 6 | 6 | 8JPN, 8WOG, 8WP1, 8YKV, 8YKW, 8YKX | — |
| Go | HTR1B | 1 | 1 | 6G79 | — |
| Go | HTR1F | 1 | 1 | 21AG | — |
| Go | HTR5A | 3 | 3 | 7UM5, 7UM6, 7UM7 | — |
| Go | ADRA2B | 1 | 1 | 6K41 | — |
| Go | C5AR1 | 6 | 6 | 8IA2, 8JZP, 8JZZ, 9KUG, 9UMR, 9UMX | — |
| Go | CCR6 | 1 | 1 | 6WWZ | — |
| Go | CXCR2 | 7 | 7 | 8XWV, 8XX3, 8XX6, 8XX7, 8XXH, 8XXR, 8XXX | — |
| Go | DRD3 | 8 | 8 | 31BG, 32FD, 9F33, 9F34, 9T7P, 9T7Q, 9T88, 9T8C | — |
| Go | GALR1 | 1 | 1 | 7XJJ | — |
| Go | GHSR | 1 | 1 | 7W2Z | — |
| Go | HCAR2 | 5 | 5 | 8IY9, 8IYH, 8IYW, 8JER, 8JHN | — |
| Go | HRH3 | 2 | 2 | 8YN7, 8YN8 | — |
| Go | NTSR1 | 3 | 3 | 9VAT, 9VAU, 9VAV | — |
| Go | OPRK1 | 1 | 1 | 8DZQ | — |
| Go | P2RY2 | 1 | 1 | 9K20 | — |
| Go | SSTR2 | 1 | 1 | 7Y24 | — |
| G13 | GPR35 | 1 | 1 | 8H8J | — |
| G13 | LPAR1 | 1 | 1 | 9IZH | — |
| G13 | P2RY10 | 1 | 1 | 8KGG | — |
| G13 | F2RL1 | 1 | 1 | 8ZME | — |

### Supplementary Table S9. Receptors and structures used for Gα αN-region–Gβγ interaction-energy analysis.

**475 structures from 91 receptors; restrained-coordinate analysis at solute dielectric ε = 2 (Figure 6I).**

Each PDB is listed once, grouped by receptor; n is the structure count. Membership follows the final QC-passed cohort, with exact Gq/G11 sequence matches required across the scored 31-residue window (Gs residues 16–46). Non-Gs groups exclude sequences uniquely nearest to Gs across this window. Group labels describe source receptor-coupling classes, not native whole-construct identities. Gq denotes the retained Gq/11 subset; receptor counts overlap across groups.

| G protein | Receptor | n | Included PDB IDs |
| --- | --- | --- | --- |
| Gs | HTR4 | 2 | 7XT8, 7XT9 |
| Gs | HTR6 | 3 | 7XTB, 7YS6, 8JLZ |
| Gs | HTR7 | 1 | 7XTC |
| Gs | ADORA2A | 5 | 6GDG, 9EE8, 9EE9, 9EEA, 9W41 |
| Gs | MC2R | 2 | 8GY7, 9K3L |
| Gs | ADRB1 | 2 | 8S2T, 9L84 |
| Gs | ADRB2 | 10 | 3SN6, 6NI3, 7DHI, 8GE1, 8GE2, 8GED, 8GEG, 9L8L, 9LW5, 9U9V |
| Gs | ADRB3 | 2 | 9IJD, 9IJE |
| Gs | DRD1 | 26 | 7CKW, 7CKX, 7CKY, 7CKZ, 7CRH, 7F0T, 7JOZ, 7JV5, 7JVP, 7JVQ, 7LJC, 7LJD, 7X2C, 7X2D, 8IRR, 9I52, 9I54, 9LLE, 9LLF, 9LLH, 9LLJ, 9U5E, 9URL, 9WEU, 9WG0, 9WG6 |
| Gs | DRD5 | 1 | 8IRV |
| Gs | FSHR | 1 | 8I2G |
| Gs | GPR101 | 2 | 8W8Q, 8W8R |
| Gs | GPR119 | 9 | 7WCM, 7WCN, 7XZ5, 7XZ6, 8VHF, 8ZR5, 8ZRK, 9L80, 9XJW |
| Gs | GPR174 | 4 | 7XV3, 8IZB, 8KH5, 9XXT |
| Gs | GPBAR1 | 5 | 7BW0, 7CFM, 7CFN, 7XTQ, 9GYO |
| Gs | GPR12 | 1 | 7Y3G |
| Gs | GPR21 | 3 | 8HIX, 8HJ1, 8HMV |
| Gs | GPR3 | 6 | 8U8F, 8WW2, 8X2K, 9LYB, 9LYC, 9M8V |
| Gs | GPR4 | 12 | 8Z3Q, 8Z3Y, 8Z65, 8Z9O, 8ZCE, 8ZCF, 9BIP, 9IV6, 9JCO, 9JCQ, 9JFW, 9LGM |
| Gs | GPR52 | 2 | 6LI3, 8HMP |
| Gs | GPR6 | 1 | 8TYW |
| Gs | HRH2 | 4 | 8POK, 8YN3, 8YUT, 9IXJ |
| Gs | LHCGR | 2 | 7FIG, 7FIH |
| Gs | MC4R | 10 | 40BF, 40BG, 7AUE, 7F53, 7F54, 7F55, 7F58, 7PIU, 7PIV, 9K3K |
| Gs | MC1R | 4 | 7F4D, 7F4F, 7F4H, 7F4I |
| Gs | PTGDR | 4 | 8ZVZ, 8ZW0, 9AU0, 9E9S |
| Gs | PTGER2 | 3 | 7CX2, 7CX3, 7CX4 |
| Gs | PTGER4 | 4 | 7D7M, 8GD9, 8GDA, 8GDB |
| Gs | TAAR1 | 9 | 8JLN, 8JLO, 8JLP, 8JLQ, 8JLR, 8JSO, 8UHB, 8W88, 9JKQ |
| Gs | TSHR | 5 | 7T9I, 7T9N, 7UTZ, 7XW5, 7XW6 |
| Gs | AVPR2 | 2 | 7DW9, 7KH0 |
| Gq | AGTR1 | 1 | 7F6G |
| Gq | BDKRB2 | 2 | 7F6H, 7F6I |
| Gq | NTSR1 | 2 | 9P87, 9P88 |
| Gi | HTR1D | 1 | 7E32 |
| Gi | HTR1E | 3 | 7E33, 8UGY, 8UH3 |
| Gi | HTR1F | 1 | 7EXD |
| Gi | HTR2A | 2 | 9LL7, 9LL8 |
| Gi | HTR5A | 2 | 7X5H, 9W6W |
| Gi | ADORA3 | 4 | 8X16, 8X17, 9EBH, 9EBI |
| Gi | ADRA2B | 1 | 6K42 |
| Gi | APLNR | 14 | 7W0L, 7W0M, 7W0N, 7W0O, 7W0P, 8XQE, 8XQF, 8XZF, 8XZH, 8XZJ, 8Z7J, 9JH3, 9LR1, 9LR2 |
| Gi | C5AR1 | 4 | 7Y64, 7Y66, 7Y67, 8HK5 |
| Gi | CCR5 | 3 | 7F1Q, 7F1S, 7O7F |
| Gi | CNR2 | 10 | 12IZ, 12JA, 6KPF, 6PT0, 8GUQ, 8GUR, 8GUS, 8GUT, 8X3L, 9U7L |
| Gi | CXCR2 | 2 | 6LFM, 6LFO |
| Gi | CXCR4 | 6 | 8U4N, 8U4O, 8U4P, 8U4Q, 9UPU, 9UPV |
| Gi | DRD3 | 2 | 7CMU, 8IRT |
| Gi | EDNRB | 4 | 8HBD, 8IY5, 8XWP, 8XWQ |
| Gi | FFAR2 | 6 | 8J22, 8J23, 8J24, 9CM7, 9K1D, 9NS9 |
| Gi | FFAR3 | 2 | 8J20, 8J21 |
| Gi | FPR1 | 5 | 7EUO, 7T6T, 7VFX, 7WVU, 9KFT |
| Gi | FPR2 | 10 | 6OMM, 7T6S, 7T6U, 7T6V, 7WVV, 7WVW, 7WVX, 7WVY, 8Y62, 8ZBW |
| Gi | GALR1 | 1 | 7WQ3 |
| Gi | GHSR | 2 | 7NA7, 7NA8 |
| Gi | GPR132 | 4 | 8HQE, 8HQM, 8HQN, 8HVI |
| Gi | GPR139 | 1 | 7VUG |
| Gi | GPR183 | 1 | 7TUZ |
| Gi | GPR20 | 1 | 8HSC |

| G protein | Receptor | n | Included PDB IDs |
|---|---|---|---|
| Gi | GPR34 | 6 | 8IZ4, 8K4N, 8SAI, 8WRB, 8XBE, 8XBH |
| Gi | GPR84 | 9 | 10JA, 10JB, 8G05, 8J18, 8J19, 8J1A, 9PT4, 9UPY, 9WIK |
| Gi | HCAR1 | 6 | 8Z87, 8Z8A, 8Z8B, 9IZD, 9J8Z, 9KT9 |
| Gi | HCAR2 | 27 | 7XK2, 8H2G, 8I7V, 8I7W, 8IHB, 8IHF, 8IHH, 8IHI, 8IJ3, 8IJB, 8IJD, 8J6I, 8J6J, 8J6L, 8J6P, 8J6Q, 8J6R, 8JHY, 8JII, 8JIL, 8JIM, 8JZ7, 8UTD, 9IZC, 9JKY, 9KT7, 9KT8 |
| Gi | HCAR3 | 3 | 8IHJ, 9JKS, 9KT6 |
| Gi | HRH3 | 5 | 8YN5, 8YN6, 8YUU, 8YUV, 9JEQ |
| Gi | LPAR1 | 10 | 7TD0, 7TD1, 7TD2, 7YU3, 7YU5, 7YU6, 7YU7, 7YU8, 9IZF, 9J5V |
| Gi | LTB4R | 1 | 7VKT |
| Gi | MRGPRD | 1 | 7Y15 |
| Gi | MTNR1A | 3 | 7DB6, 7VGY, 7VGZ |
| Gi | NPFFR1 | 4 | 9M0R, 9M2F, 9VI9, 9VIF |
| Gi | NPFFR2 | 3 | 9JFY, 9M1O, 9M54 |
| Gi | NPY1R | 4 | 7VGX, 7X9A, 8K6M, 8K6O |
| Gi | NPY2R | 4 | 7X9B, 7YON, 7YOO, 8K6N |
| Gi | NPY4R | 1 | 7X9C |
| Gi | NTSR1 | 12 | 20ZC, 20ZD, 6OS9, 6OSA, 9P7Z, 9VAX, 9VAY, 9VAZ, 9VB0, 9VB1, 9YCX, 9YCY |
| Gi | OPRD1 | 8 | 8Y71, 9CGJ, 9CGK, 9XDQ, 9XF4, 9YDP, 9YDQ, 9YDR |
| Gi | OPRK1 | 20 | 22EM, 22ES, 7Y1F, 8DZP, 8DZR, 8F7W, 8FEG, 8VVE, 8VVF, 8VVG, 9D61, 9PA1, 9PA4, 9PA6, 9UWV, 9UXU, 9UXX, 9V6O, 9W49, 9XDR |
| Gi | OPRM1 | 14 | 8EFQ, 8K9K, 8K9L, 8Y73, 9PA2, 9PA3, 9PA5, 9PU5, 9PUD, 9VJT, 9XC6, 9YH3, 9YH4, 9YH5 |
| Gi | HCRTR2 | 1 | 7SQO |
| Gi | F2R | 1 | 8XOS |
| Gi | PTGDR2 | 3 | 8XXU, 8XXV, 9IYB |
| Gi | PTGER3 | 2 | 7WU9, 8GDC |
| Gi | S1PR1 | 19 | 7EO2, 7EO4, 7EVY, 7EVZ, 7EW0, 7EW7, 7TD3, 7TD4, 7VIE, 7VIF, 7VIG, 7VIH, 7WF7, 8G94, 8YIC, 9VNY, 9VNZ, 9VO0, 9VO1 |
| Gi | SSTR1 | 2 | 9IK8, 9IK9 |
| Gi | SSTR2 | 11 | 7T10, 7T11, 7WIC, 7WIG, 7WJ5, 7XAT, 7XAU, 7XAV, 7XMR, 7YAC, 7YAE |
| Gi | SSTR4 | 2 | 7XMS, 7XMT |
| Gi | SSTR5 | 3 | 8ZBE, 8ZBJ, 8ZCJ |
| Gi | SUCNR1 | 3 | 8JPN, 8YKV, 8YKX |
| Go | HTR1F | 1 | 21AG |
| Go | HTR5A | 3 | 7UM5, 7UM6, 7UM7 |
| Go | ADRA2B | 1 | 6K41 |
| Go | C5AR1 | 6 | 8IA2, 8JZP, 8JZZ, 9KUG, 9UMR, 9UMX |
| Go | CCR6 | 1 | 6WWZ |
| Go | CXCR2 | 7 | 8XWV, 8XX3, 8XX6, 8XX7, 8XXH, 8XXR, 8XXX |
| Go | DRD3 | 8 | 31BG, 32FD, 9F33, 9F34, 9T7P, 9T7Q, 9T88, 9T8C |
| Go | GALR1 | 1 | 7XJJ |
| Go | GHSR | 1 | 7W2Z |
| Go | HCAR2 | 5 | 8IY9, 8IYH, 8IYW, 8JER, 8JHN |
| Go | HRH3 | 2 | 8YN7, 8YN8 |
| Go | NTSR1 | 3 | 9VAT, 9VAU, 9VAV |
| Go | SSTR2 | 1 | 7Y24 |
| G13 | GPR35 | 1 | 8H8J |
| G13 | P2RY10 | 1 | 8KGG |
| G13 | F2RL1 | 1 | 8ZME |
